# A bacterial membrane-remodeling protein drives ferrosome organelle biogenesis

**DOI:** 10.64898/2026.12.02.770829

**Authors:** Kristina M. Ferrara, Yixuan Liu, Dongmei Wu, Yuanyuan Ji, Wangbiao Guo, Jack M. Botting, Jun Liu, Hualiang Pi

## Abstract

**Highlights:**

- A membrane protein lacking canonical membrane-bending domains drives bacterial organelle formation.
- Membrane vesicle formation and iron loading are mechanistically distinct.
- Distinct FezA regions govern ferrosome architecture and organization.
- Ferrosomes function as an intracellular iron reserve that supports growth under iron limitation.

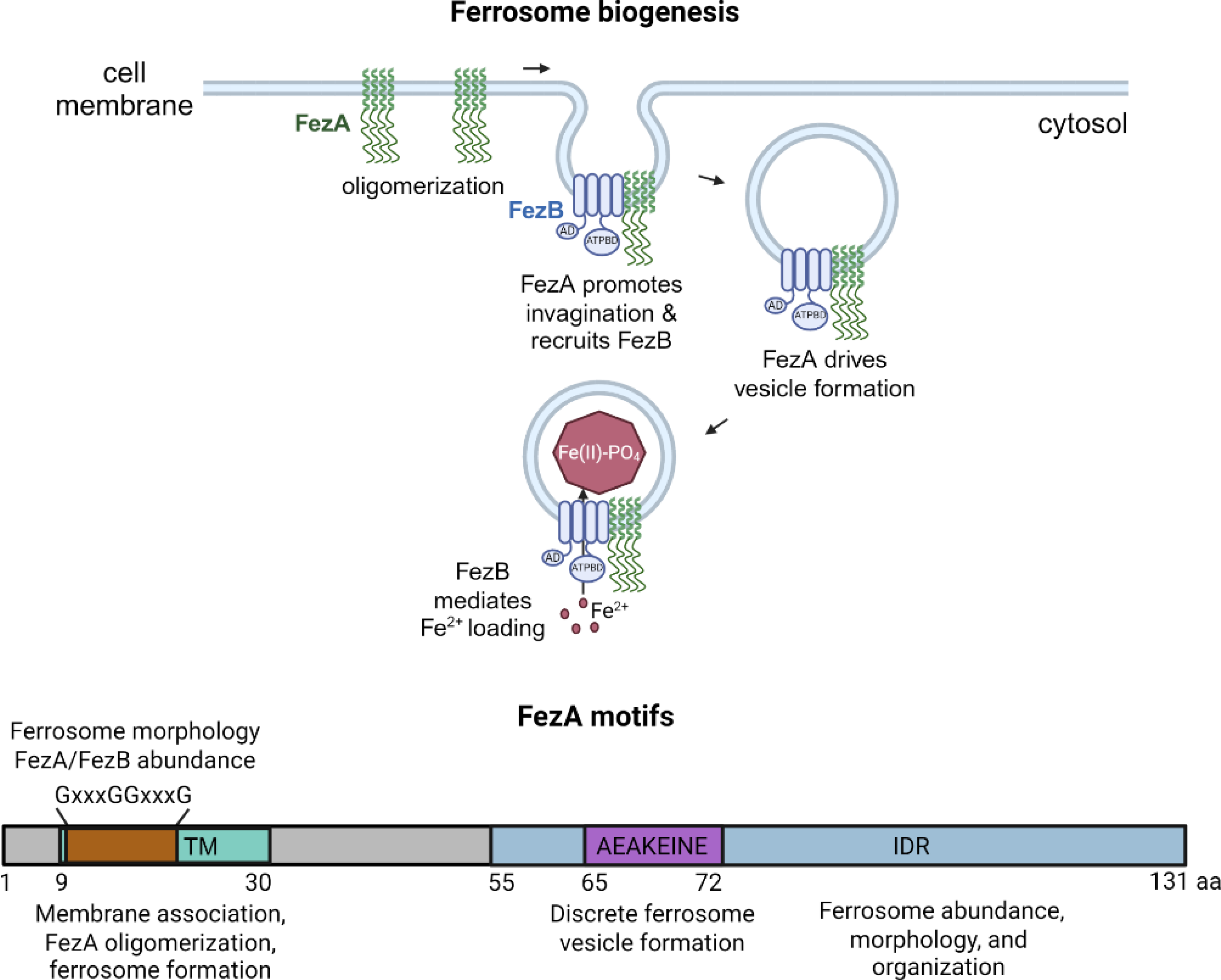

Ferrosomes are 25–45 nm membrane-bound organelles that biomineralize and store redox-active ferrous iron phosphate in diverse bacteria. How bacteria build nanoscale organelles without canonical membrane-remodeling machinery remains poorly understood. Here, we identify FezA as a modular membrane-organizing protein driving ferrosome biogenesis in *Clostridioides difficile*. FezA forms higher-order assemblies, maintains FezB abundance, and promotes vesicle formation independently of FezB, separating compartment formation from iron loading. Structure–function analyses uncover distinct contributions of the FezA TM, tandem GxxxG motifs, Glu/Ala-rich region, and IDR to membrane organization and ferrosome architecture. Topology analysis establishes FezAB orientation in cytoplasmic and ferrosome membranes. Cryo-ET reveals aberrant membrane structures in selected mutants, while domain-swap experiments identify the FezA TM as a determinant of functional compatibility with the ferrosome system. Furthermore, ferrosomes function as an intracellular iron reserve supporting growth under iron limitation. Together, these findings reveal how modular membrane organization drives nanoscale organelle assembly and coordinates it with biomineralization.

## Introduction

Although bacterial organelles have historically received less attention than their eukaryotic counterparts, bacteria possess diverse membrane-bound intracellular compartments that support critical physiological processes, including photosynthesis, anaerobic metabolism, and biomineralization^1–3^. Magnetosomes are among the best-characterized bacterial organelles, with biogenesis involving membrane invagination, iron transport, and controlled mineral formation, orchestrated by more than 30 proteins encoded within 80–100 kb magnetosome islands^4–6^. Building membrane-bound compartments requires membrane remodeling, which can be mediated by diverse protein features. In eukaryotes, BAR-domain proteins and intrinsically disordered regions (IDRs) of endocytic adaptors contribute to membrane remodeling^7,8^, while specific transmembrane motifs can promote membrane bending, as demonstrated by the GxxxG motif (x represents any amino acid) in the mitochondrial protein Mic10, which facilitates oligomerization and membrane bending^9,10^. Bacterial proteins can also remodel membranes. The magnetosome-associated protein MamY exhibits membrane-tubulating activity^11^, while the BAR-domain-like protein BdpA contributes to the organization and morphology of outer membrane vesicles and extensions^12^. Despite these advances, how bacterial proteins organize membranes to build intracellular compartments remains poorly understood.

Iron is an essential nutrient for almost all bacterial species, and bacteria have evolved diverse mechanisms for its storage. Ferritins, bacterioferritins, and Dps proteins are widely utilized protein-based iron storage systems across bacterial species^13–16^. More recently, some bacteria were found to store iron through intracellular biomineralization within membrane-bound organelles called ferrosomes. Initially characterized in several Gram-negative environmental anaerobes, ferrosomes were subsequently identified in the Gram-positive pathogen *Clostridioides difficile*^17–19^. These organelles are typically 25–45 nm in diameter and contain non-crystalline iron phosphate biominerals enclosed by a lipid membrane^18^. The small size of ferrosomes poses challenges for membrane organization during biogenesis. In contrast to magnetosomes, whose biogenesis requires extensive protein machinery^4,5^, ferrosome formation relies on a relatively simple core system. In *C. difficile*, an important enteric pathogen, ferrosome formation requires three genes encoded within the *fezXAB* operon: *fezX*, a regulatory RNA element; *fezA*, encoding a small membrane-associated protein; and *fezB*, encoding a P_1B6_-type ATPase. Ferrosomes contribute to iron homeostasis and enable *C. difficile* to overcome host-mediated iron sequestration during infection^18^. Recent X-ray absorption spectroscopy and physiological analyses further demonstrated that ferrosomes store redox-active ferrous phosphate minerals, whose compartmentalization limits their participation in cytosolic oxidative reactions^20^. However, how a small set of proteins organizes membranes to build nanoscale compartments and coordinate their formation with biomineralization remains largely unknown.

FezB is implicated in iron transport across the ferrosome membrane^3,18^, whereas the molecular function of FezA is unexplored. FezA is a small membrane protein (131 aa) that lacks canonical membrane-remodeling domains. It belongs to the DUF6110 family of membrane proteins, which has been proposed to share a distant evolutionary relationship with the DUF1490 family of PacL proteins^21^. Both families comprise small membrane proteins with a single-pass transmembrane segment and a cytoplasmic C-terminal region. In *Mycobacterium tuberculosis*, PacL1 associates with its cognate P-type ATPase CtpC to form higher-molecular-weight membrane-associated complexes. In a reconstituted *M. smegmatis* system, the cytoplasmic Glu/Ala-rich region of PacL1 was shown to be necessary for maintaining CtpC abundance in the membrane^21^. These findings raise the possibility that FezA similarly influences FezB organization and/or abundance. FezA contains several distinct structural features, including two consecutive GxxxG motifs (GxxxGGxxxG) within its transmembrane (TM) helix, a Glu/Ala-rich region, and an extended C-terminal intrinsically disordered region (IDR). How these regions contribute to FezA-FezB interaction, membrane organization, and ferrosome biogenesis is unclear.

Here, we investigated how FezA contributes to ferrosome biogenesis and the organization of intracellular membrane compartments in *C. difficile*. We examined the relationship between FezA and FezB and determined whether FezA can promote membrane vesicle formation independently of FezB. We also characterized the membrane topology of FezA and FezB to define their orientation in the cytoplasmic and ferrosome membranes. Through structure–function analyses, we uncovered how distinct FezA regions contribute to protein abundance, membrane organization, and ferrosome formation. We further assessed the functional compatibility of divergent FezA homologs and their domain-swapped variants with the *C. difficile* ferrosome system. Finally, we examined the contribution of ferrosomes to bacterial growth under iron-limiting conditions. Together, our findings reveal how a small membrane protein lacking canonical membrane-bending domains can organize membranes into nanoscale compartments, uncovering an unconventional mechanism of bacterial organelle biogenesis that may be conserved among ferrosome-producing bacteria.

## Results

### FezA is required for ferrosome formation and FezB abundance

To define the role of FezA in ferrosome biogenesis, we generated a Δ*fezA* mutant and examined ferrosome formation under ferrosome-promoting conditions using scanning transmission electron microscopy (STEM). While wild-type *C. difficile* cells contained abundant electron-dense ferrosome granules, no detectable ferrosomes were observed in the Δ*fezA* mutant (Fig. 1A, B, F). We attempted to restore ferrosome formation by expressing *fezA* in trans in the Δ*fezA* background. However, complementation with *fezA* alone resulted in low FezA expression and only partially restored ferrosome formation (Fig. 1C, F, G). To improve complementation efficiency and establish a system for further investigating FezA function, we generated a mutant lacking the entire *fezXAB* operon (Δ*fez*) and complemented it in trans with the complete operon (p*fez*). In contrast to complementation with *fezA* alone, expression of p*fez* resulted in increased ferrosome formation compared to the WT strain (Fig. 1D–F). Consistent with these phenotypes, western blot analysis showed substantially higher FezA and FezB abundance in the operon-complemented strain than in WT or the *fezA*-only complementation strain (Figs. 1G and S1A–C). The full operon complementation strain (Δ*fez* p*fez*) was therefore selected as the genetic construct for subsequent structure–function analyses of FezA.

**Fig. 1.**
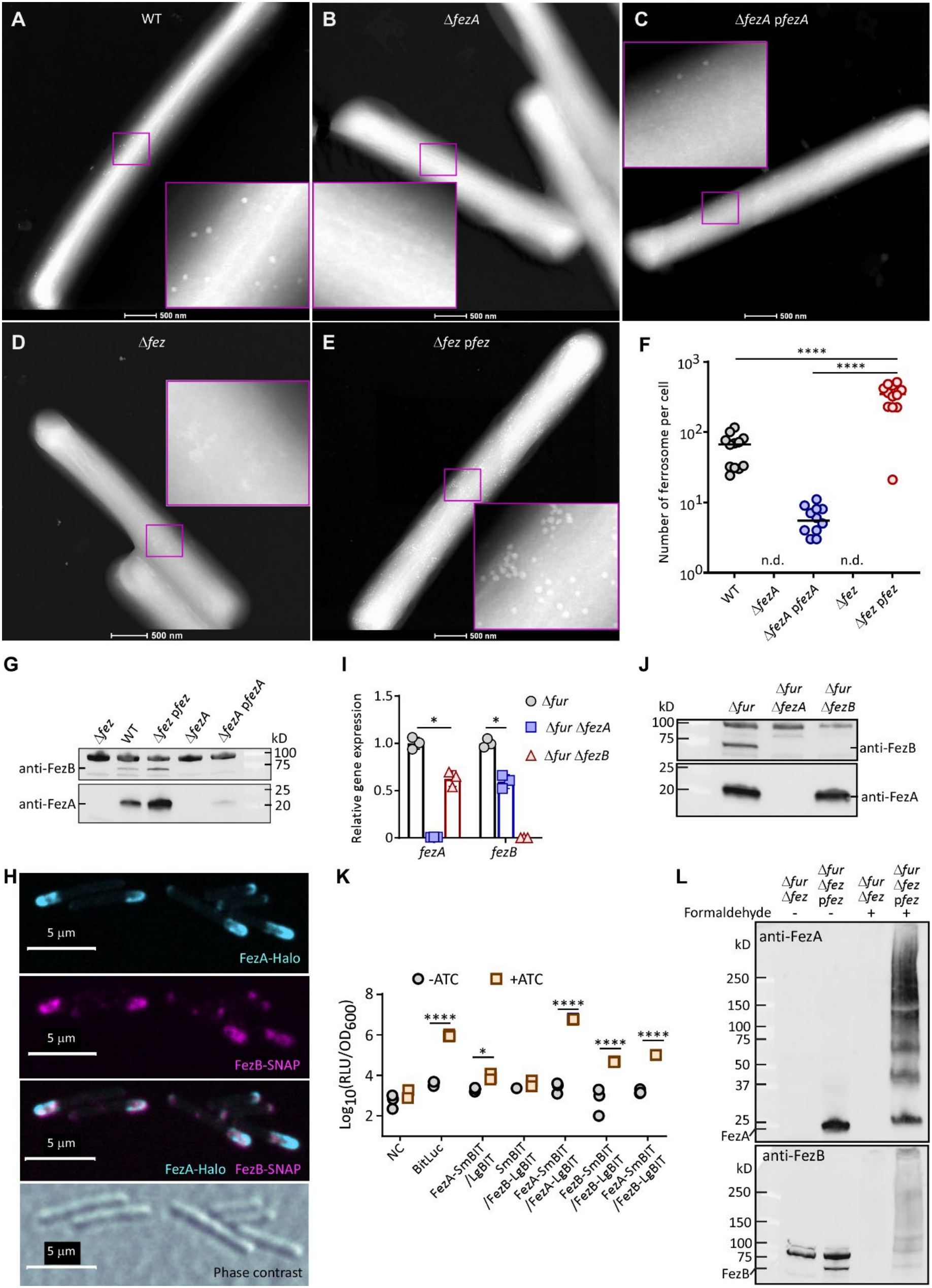
FezA is required for ferrosome formation and FezB abundance. (**A**-**E**) Representative scanning transmission electron microscopy (STEM) images of *C. difficile* WT (**A**), Δ*fezA* (**B**), Δ*fezA* p*fezA* (**C**), Δ*fez* (*fezXAB* operon deletion mutant) (**D**), and the operon-complemented strain Δ*fez* p*fez* (**E**). Magenta boxes indicate the regions shown at higher magnification in the insets. Scale bars, 500 nm. (**F**) Quantification of ferrosome numbers per cell in the indicated strains. Ferrosomes were not detected (n.d.) in Δ*fezA* and Δ*fez* cells. Each point represents an individual cell. Statistical significance was determined using a one-way ANOVA followed by a Tukey’s multiple comparison test: ****P < 0.0001. (**G**) Western blot analysis of FezB (top) and FezA (bottom) abundance in the membrane fractions of the indicated strains. The bands corresponding to FezB are indicated with the line labeled anti-FezB. Neither protein was detectable in the corresponding cytosolic fractions. (**H**) Representative confocal microscopy images showing localization of FezA-Halo (cyan) and FezB-SNAP (magenta) in *C. difficile* Δ*fur* Δ*fez* cells expressing the dual-tagged construct p*fezX*-*fezA*-Halo-*fezB*-SNAP. Scale bars, 5 μm. (**I**) Relative transcript levels of *fezA* and *fezB* in Δ*fur*, Δ*fur* Δ*fezA*, and Δ*fur* Δ*fezB* strains, as determined by qPCR. Statistical significance was determined using a one-way ANOVA followed by a Tukey’s multiple comparison test: *P < 0.05. (**J**) Western blot analysis of FezB (top) and FezA (bottom) abundance in the membrane fractions of the indicated strains. Neither protein was detectable in the corresponding cytosolic fractions. (**K**) Split-luciferase assay assessing the interaction between FezA and FezB. Luminescence was measured in the absence (−ATc) or presence (+ATc) of anhydrotetracycline (ATc) induction and normalized to cell density (OD_600_). NC, negative control. Data are presented as Log_10_(RLU/ OD_600_). Statistical significance was determined using a two-way ANOVA followed by Sidak’s multiple comparison test: *P < 0.05; ****P < 0.0001. (**L**) Formaldehyde crosslinking analysis of FezA (top) and FezB (bottom) in the membrane fraction of the indicated strains. Samples were analyzed by western blotting using anti-FezA and anti-FezB antibodies, respectively.

Western blot analysis of the Δ*fezA* strain revealed that, in addition to the loss of FezA, FezB was also undetectable (Fig. 1G). To further examine the relationship between FezA and FezB expression, we quantified their transcript and protein levels in the Δ*fur* background, in which Fur-mediated repression of the *fez* operon is relieved and *fezA* and *fezB* are constitutively expressed^18^. qPCR analysis revealed that deletion of *fezA* reduced *fezB* transcript levels by approximately twofold, while deletion of *fezB* similarly reduced *fezA* transcript levels (Fig. 1I). However, western blot analysis revealed an asymmetric effect at the protein level: FezB was undetectable in the Δ*fur* Δ*fezA* mutant, whereas FezA abundance remained largely unchanged in the Δ*fur* Δ*fezB* mutant (Figs. 1J and S1D). Thus, although FezA and FezB modestly influence each other’s transcript levels, FezA is particularly important for maintaining FezB protein abundance, whereas FezA abundance is largely independent of FezB (Figs. 1I–J and S1D). The pronounced reduction in FezB protein abundance suggests that the effect of FezA extends beyond its influence on *fezB* transcript levels.

Given the dependence of FezB abundance on FezA, we next tested whether the two proteins occupy the same intracellular compartments and physically interact. We generated a dual-tagged *fezXAB* operon construct in which FezA and FezB were fused to Halo and SNAP tags, respectively (p*fezX*-*fezA*-Halo-*fezB*-SNAP). This construct was introduced into the Δ*fur* Δ*fez* mutant, which lacks the chromosomal *fezXAB* operon. The Δ*fur* background was used to relieve Fur-mediated repression and ensure abundant expression of the tagged proteins. STEM analysis confirmed that the complemented strain retained the ability to produce individual ferrosomes, although some ferrosomes occurred in abnormal chains (Fig. S2A–B), indicating that the tagged proteins remained functional. Confocal microscopy showed that FezA-Halo and FezB-SNAP had similar intracellular localization, with overlapping fluorescence intensity peaks in selected regions of individual cells (Figs. 1H and S2C–E). Both fluorescence signals were concentrated primarily at the cell poles, consistent with STEM imaging showing large ferrosome clusters at the cell poles in this strain (Fig. S2A–B). These observations are consistent with FezA and FezB associating with the same intracellular ferrosome compartments. To further assess their interactions, we performed split-luciferase assays in the Δ*fur* Δ*fez* background^22^. The complementary small and large luciferase subunits were fused to the indicated FezA or FezB proteins and expressed under the inducible P*_tet_* promoter. FezA–FezA interaction generated the strongest luminescence signal, exceeding that of the positive control (BitLuc) in which the small and large luciferase subunits were directly fused. Strong signals were also detected for FezA–FezB and FezB–FezB interactions (Fig. 1K), supporting both homotypic and heterotypic associations between the two proteins.

Because both proteins showed homotypic and heterotypic interactions, we next tested whether they form higher-order assemblies in cells. Formaldehyde crosslinking in the Δ*fur* background revealed multiple higher-molecular-weight FezA-containing species, with apparent molecular masses consistent with dimers, trimers, tetramers, and higher-order oligomers (Figs. 1L and S1E). Higher-molecular-weight FezB-containing species were also detected following crosslinking, although these were less pronounced than those observed for FezA (Figs. 1L and S1E). Together, these data support FezA self-association into higher-order assemblies, consistent with its proposed role as an organizing component of the FezAB membrane-associated complex during ferrosome biogenesis.

### FezA and FezB expose cytoplasmic-facing domains on the ferrosome surface

To determine the membrane topology of FezA and FezB, we performed proteinase K protection assays using *C. difficile* protoplasts expressing both FezA-HA and FezB-HA from a complemented *fezXAB* operon construct (Δ*fur* Δ*fez* p*fezX*-*fezA*-HA-*fezB*-HA). STEM imaging confirmed that the dual-tagged construct supported robust ferrosome formation (Fig. S3A), indicating that the tagged proteins retained their functionality. Following proteinase K treatment in the presence or absence of Triton X-100, samples were analyzed by western blotting using anti-FezA, anti-FezB, and anti-HA antibodies (Figs. 2A-B and S3B). The anti-FezA and anti-FezB antibodies detected the respective proteins, while the anti-HA antibody independently detected both tagged proteins. A FLAG-tagged lipoprotein, CD196_0822, containing a predicted lipobox^23^, was included as a positive control for proteinase K accessibility at the cell surface. As expected, CD196_0822 is completely digested by proteinase K regardless of the presence or absence of Triton X-100 (Figs. 2C and S3C). In contrast, both FezA and FezB were protected from proteinase K digestion in intact protoplasts, whereas Triton X-100 treatment decreased this protection (Fig. 2A-B), indicating that their detected domains face the cytoplasm in the cytoplasmic membrane.

**Fig. 2.**
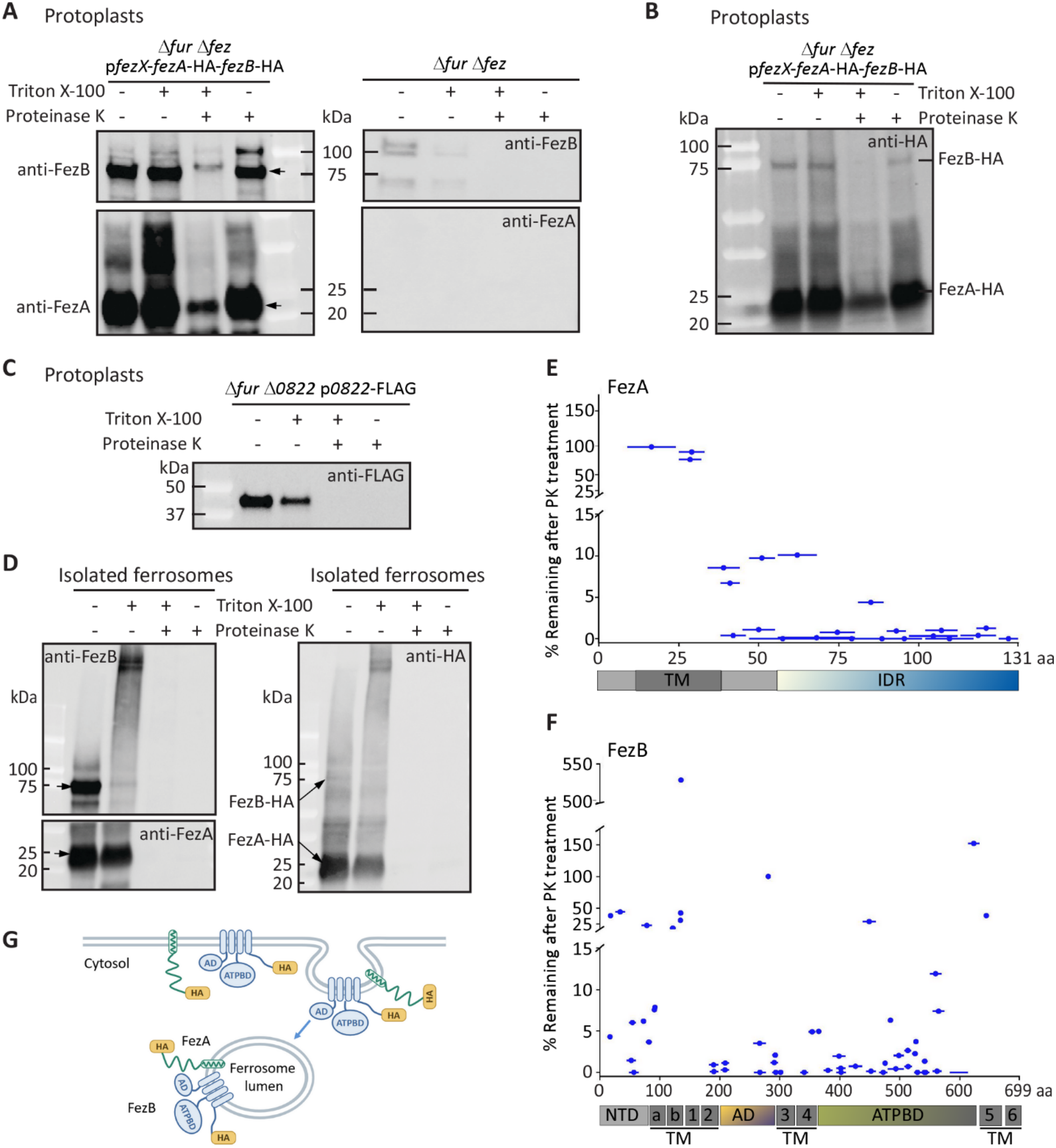
Protease protection defines the topology of FezA and FezB in ferrosomes. (**A**) Proteinase K (PK) protection assay using *C. difficile* protoplasts expressing FezA-HA and FezB-HA in the same *fez* operon complementation strain (Δ*fur* Δ*fez* p*fezX*-*fezA*-HA-*fezB*-HA). Protoplasts were treated with proteinase K in the presence or absence of Triton X-100, followed by western blot analysis using anti-FezA and anti-FezB antibodies. FezA and FezB bands are indicated with an arrow. Untagged Δ*fur* Δ*fez* protoplasts were included as antibody specificity controls. (**B**) PK protection assay using the same protoplasts as in (A), followed by western blot analysis with an anti-HA antibody to examine the accessibility of FezA-HA and FezB-HA. FezB-HA and FezA-HA bands are labelled. (**C**) PK protection assay using protoplasts expressing FLAG-tagged CD196_0822 as a surface-exposed protein control. (**D**) PK protection assay using isolated ferrosomes. Isolated ferrosomes were treated with proteinase K in the presence or absence of Triton X-100 and analyzed by western blotting using anti-FezA, anti-FezB, and anti-HA antibodies. FezA and FezB bands are indicated with an arrow. (**E**, **F**) Peptide-level proteomic analysis of PK-treated FezA (**E**) and FezB (**F**) in isolated ferrosomes. The percentage of each protein-derived peptide remaining after PK treatment was calculated relative to the untreated control and plotted according to its position in the primary sequence. Domain architectures are indicated below each plot, including the transmembrane (TM) regions and intrinsically disordered region (IDR) of FezA, and the TM regions, actuator domain (AD), and ATP-binding domain (ATPBD) of FezB. (**G**) Schematic model of FezA and FezB topology in the cytoplasmic membrane and ferrosome membrane. The C-terminal IDR of FezA and the AD and ATPBD of FezB face the cytoplasm in the cytoplasmic membrane and are exposed on the cytoplasmic-facing surface of the ferrosome membrane.

We next examined FezA and FezB topology in isolated ferrosomes purified from the same dual-tagged complementation strain. Proteinase K treatment of isolated ferrosomes resulted in digestion of both FezA and FezB in the absence of Triton X-100, indicating that accessible regions of both proteins are exposed on the outer surface of intact ferrosomes (Figs. 2D, S3D, and S3E). To map these regions at higher resolution, we performed comparative proteomic analysis of isolated ferrosomes before and after proteinase K treatment. For FezA, protection from proteolysis was largely confined to the transmembrane (TM) region, whereas the C-terminal IDR was highly susceptible to digestion (Figs. 2E, S3F-G and Tables S1-S3). For FezB, peptide-level analysis revealed heterogeneous protease accessibility, with both protected and susceptible peptides distributed across the N-terminal domain (NTD) and predicted transmembrane (TM) regions. In contrast, peptides corresponding to the actuator (AD) and ATP-binding (ATPBD) domains were predominantly susceptible to proteinase K digestion (Fig. 2F and Tables S2–3). Together, these results establish the topology of FezA and FezB in the cytoplasmic and ferrosome membranes. As illustrated in Fig. 2G, the C-terminal IDR of FezA and the AD and ATPBD domains of FezB face the cytoplasm in the cytoplasmic membrane. During ferrosome formation through membrane invagination, these regions remain exposed on the outer surface of the resulting ferrosomes, positioning FezA and FezB for interaction during ferrosome biogenesis.

### FezA drives ferrosome-like vesicle formation independently of FezB

Given that FezA abundance was not affected by deletion of *fezB* in the Δ*fur* background (Fig. 1J), in which Fur-mediated repression of the *fez* operon is relieved, we tested whether FezA retains its oligomerization and membrane localization in the absence of FezB. Formaldehyde crosslinking revealed similar patterns of high-molecular-weight FezA-containing species in the Δ*fur* and Δ*fur* Δ*fezB* backgrounds (Figs. 3A and S4A), indicating that detectable high-order FezA assemblies are maintained independently of FezB. Similarly, confocal microscopy of Δ*fur* Δ*fez* cells expressing FezA-Halo from either the dual-tagged operon construct (p*fezX*-*fezA*-Halo-*fezB*-SNAP) or the FezA-only construct (p*fezX*-*fezA*-Halo) showed comparable FezA localization (Fig. 3B), indicating that FezB is dispensable for FezA localization.

**Fig. 3.**
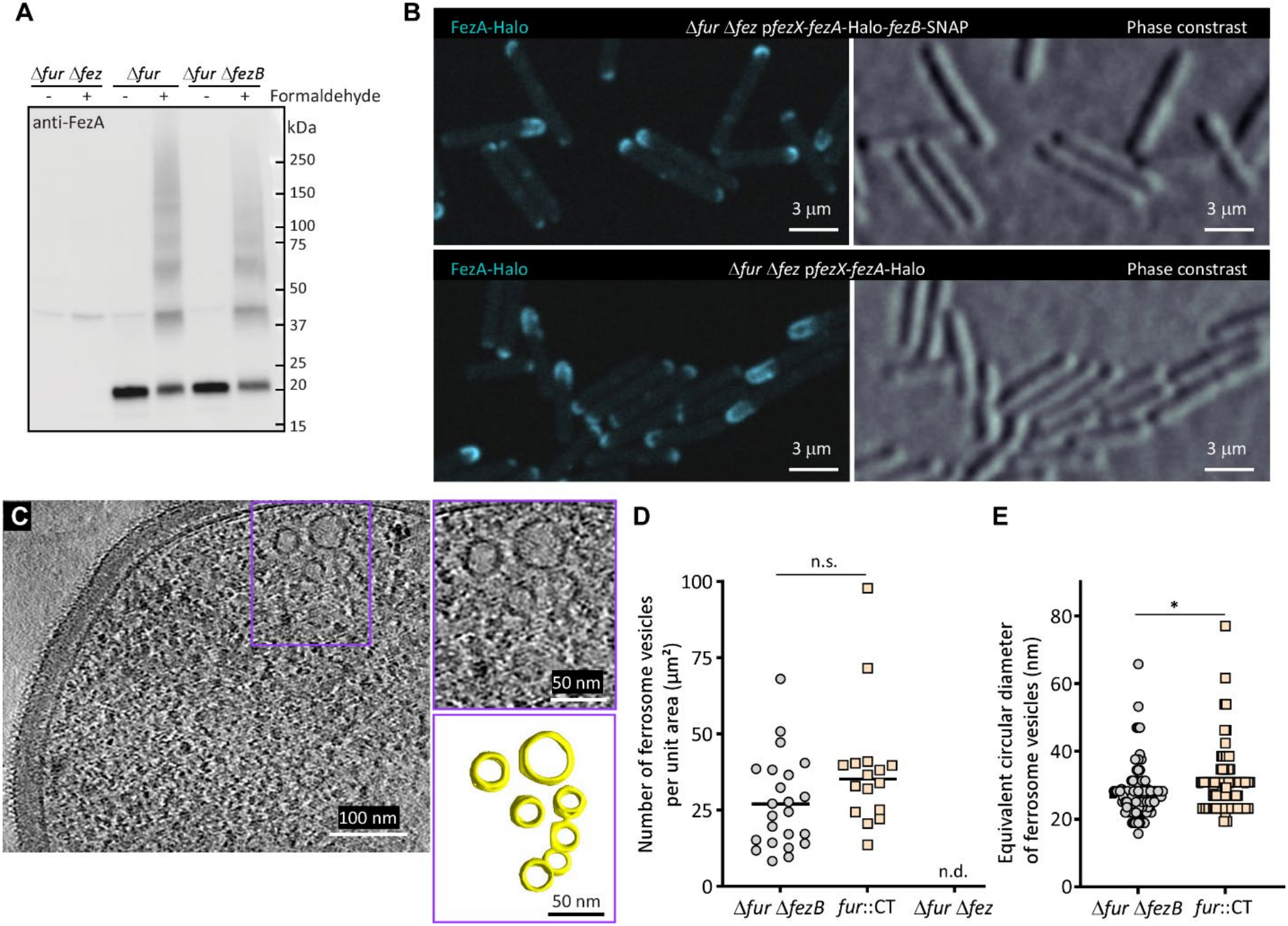
FezA oligomerization, localization, and membrane vesicle formation occur independent of FezB. **(A)** Formaldehyde crosslinking analysis of FezA in whole-cell lysates from the indicated *C. difficile* strains. Western blotting was performed using an anti-FezA antibody. High-molecular-weight FezA-containing species are detected following formaldehyde treatment in both the Δ*fur* and Δ*fur* Δ*fezB* backgrounds. The Δ*fur* Δ*fez* strain serves as a negative control. **(B)** Representative confocal microscopy images showing FezA localization in the indicated strains. FezA localization is maintained in the absence of FezB. **(C)** Representative cryo-ET slice of a Δ*fur* Δ*fezB* cell showing intracellular membrane vesicles. Enlarged views of the boxed region and corresponding segmented vesicles are shown on the right. Scale bars, 100 nm (left) and 50 nm (right). **(D)** Quantification of vesicle abundance per unit cellular area in Δ*fur* Δ*fezB*, *fur*::CT, and Δ*fur* Δ*fez* cells. Each point represents an independent measurement. n.d., not detectable. **(E)** Quantification of the equivalent circular diameter of intracellular membrane vesicles in the indicated strains. Each point represents an individual vesicle. Statistical significance was determined using a Welch’s *t*-test: n.s., not significant; *P < 0.05.

We next examined whether FezB is required for ferrosome membrane vesicle biogenesis. Vitrified Δ*fur* Δ*fezB* cells were subjected to cryo-focused-ion-beam (cryo-FIB) milling and cryo-ET imaging, revealing intracellular membrane-bound vesicles resembling ferrosome compartments, despite the absence of FezB (Figs. 3C, S4B, and Videos S1–S2). In contrast, no intracellular vesicles were observed in Δ*fur* Δ*fez* cells, which lacks the entire *fezXAB* operon (Figs. 3D, S4C–D, and Videos S3–S4). To quantitatively compare vesicle abundance and morphology, we used data from *fur*::CT cells analyzed in our previous study^18^. Vesicle abundance per unit cellular area cells was comparable between Δ*fur* Δ*fezB* and *fur*::CT cells (Fig. 3D). However, vesicles in Δ*fur* Δ*fezB* cells were modestly smaller in diameter than those in *fur*::CT cells (Fig. 3E). This difference may reflect the absence of iron mineral accumulation, as most ferrosomes in the previously analyzed *fur*::CT cells contained electron-dense iron granules^18^. Together, these results indicate that FezB is dispensable for membrane vesicle formation but is required for detectable iron mineral accumulation within ferrosome compartments. Combined with our FezA-specific genetic and imaging analyses (Fig. 1), these data support distinct roles for FezA and FezB in ferrosome biogenesis, with FezA promoting membrane vesicle formation and FezB mediating iron accumulation, consistent with the predicted role of FezB as an iron transporter.

### The FezA transmembrane helix governs membrane insertion and organization during ferrosome biogenesis

To investigate the role of the FezA transmembrane (TM) helix in ferrosome biogenesis, we generated a TM deletion variant by removing the N-terminal 26 amino acids of FezA from the operon complementation construct (p*fez*-ΔTM; Fig. 4A). This construct was introduced into the Δ*fez* background, and FezA membrane association was evaluated by subcellular fractionation. Compared with the Δ*fez* cells complemented with the *fezXAB* operon (p*fez*), deletion of the TM substantially reduced FezA abundance, with the remaining protein predominantly detected in the cytosolic fraction (Figs. 4A and S5A). FezB was also undetectable in this mutant, indicating FezA association to the membrane is required for FezB abundance. Consistent with these observations, STEM analysis showed that the TM deletion mutant failed to restore ferrosome formation in Δ*fez* cells (Fig. 4B).

**Fig. 4.**
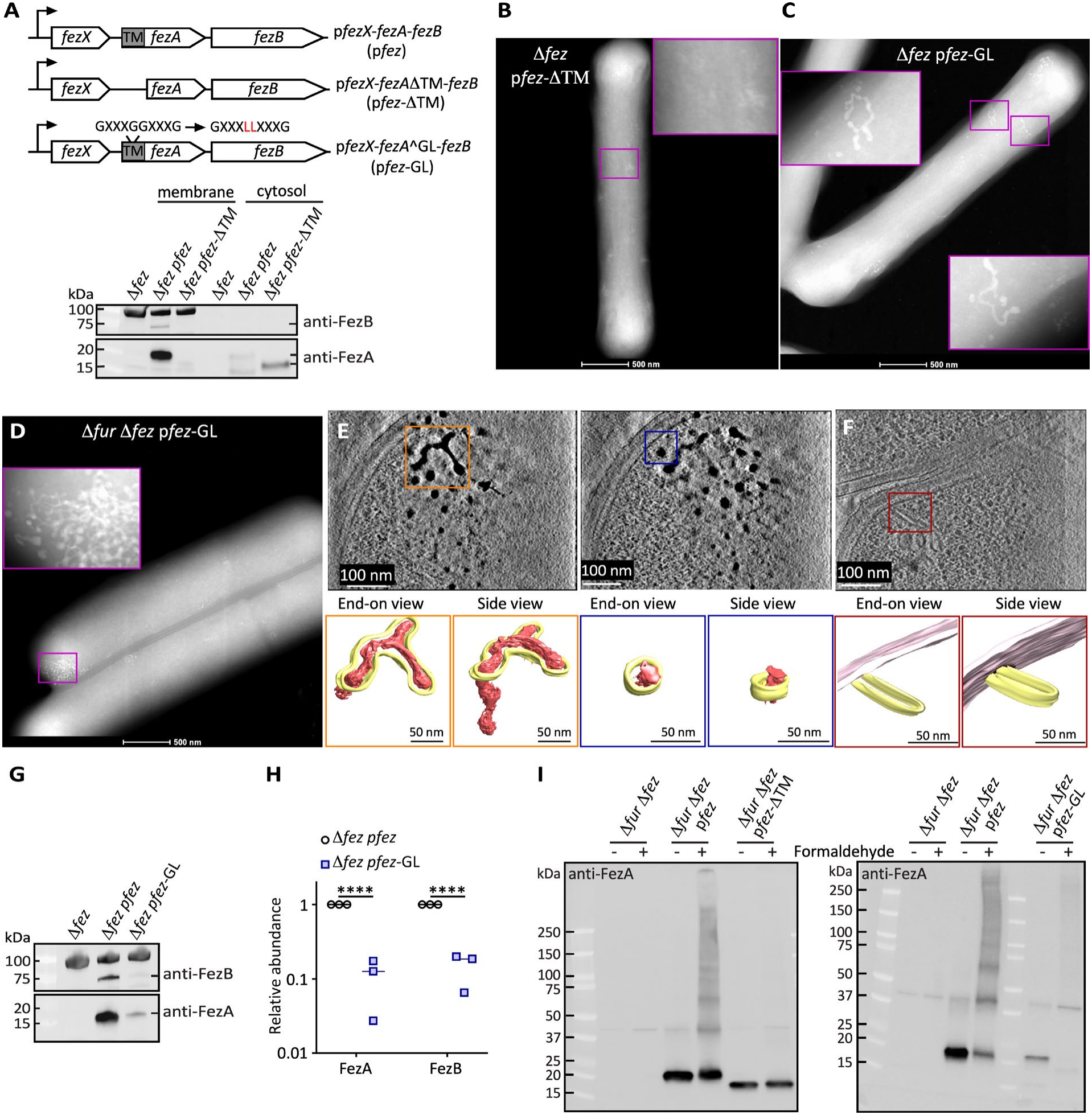
The FezA transmembrane helix and GXXXG motif are required for proper membrane remodeling and ferrosome formation. (**A**) Schematic diagrams of the plasmid-borne *fezXAB* operon constructs, including the WT *fezXAB* operon (p*fez*), the TM deletion construct (p*fez*-ΔTM), and the glycine-to-leucine substitution mutant (p*fez*-GL). Below, western blot analysis of FezA and FezB in membrane and cytosolic fractions from Δ*fez* strains complemented with the indicated constructs. FezA and FezB bands are indicated with lines labeled anti-FezA and anti-FezB respectively. (**B**–**D**) Representative STEM images of Δ*fez* cells complemented with p*fez*-ΔTM (**B**), and p*fez*-GL (**C**), as well as Δ*fur* Δ*fez* cells complemented with p*fez*-GL (**D**). Magenta boxes indicate the regions shown at higher magnification in the insets. Scale bars, 500 nm. (**E**–**F**) Representative cryo-ET slices (top) and corresponding 3D segmentations (bottom) of membrane structures in Δ*fur* Δ*fez* p*fez*-GL cells. The left segmentation shows an end-on view along the longitudinal axis of the structure (end-on view) while the right shows the same segmentation rotated 45° to provide a side view (side view). Scale bars, 100 nm (tomographic slices) and 50 nm (3D segmentations). **(G)** Western blot analysis of FezB (top) and FezA (bottom) abundance in the membrane fractions of Δ*fez* cells complemented with the indicated constructs. Neither protein was detectable in the corresponding cytosolic fractions. The band corresponding to FezB is labelled with a line labeled anti-FezB. **(H)** Densitometric quantification of FezA and FezB abundance in the membrane fractions of the indicated strains, relative to the WT *fezXAB* complementation strain (Δ*fez* pfez). Each point represents an independent biological replicate. Statistical significance was determined using a Welch’s *t*-test: ****P < 0.0001. **(I)** Formaldehyde crosslinking analysis of FezA in whole-cell lysates of the indicated Δ*fur* Δ*fez* complementation strains. Samples were treated with or without formaldehyde and analyzed by western blotting using an anti-FezA antibody. The strains expressed WT FezA, the TM deletion variant, or the GL variant.

GxxxG motifs within transmembrane helices can contribute to protein oligomerization and membrane remodeling, as exemplified by the mitochondrial inner membrane protein Mic10^9,10^. Given the presence of two consecutive GxxxG motifs (GxxxGGxxxG) within the FezA TM, we investigated their contribution to FezA function by replacing the two central glycine residues with leucines (GL mutant, p*fez*-GL, Fig. 4A). STEM analysis revealed pronounced abnormalities in ferrosome morphology, with electron-dense granules appearing in elongated chains rather than discrete individual structures (Fig. 4C). Similar defects were observed in the Δ*fur* Δ*fez* background, where the GL mutant produced extensively tangled electron-dense structures (Fig. 4D). To further characterize the membrane architecture underlying these abnormalities, we performed cryo-ET on vitrified Δ*fur* Δ*fez* cells expressing p*fez*-GL and observed extensive membrane remodeling, including highly convoluted membranes and elongated, curved membrane profiles. Three-dimensional segmentation uncovered diverse membrane architectures, including complex branched and tangled structures, as well as elongated tubules physically connected to the cytoplasmic membrane (Figs. 4E–F, S5E–F, and Videos S5–S6). Notably, the continuity of these tubules with the cytoplasmic membrane supports a model in which ferrosomes originate through membrane invagination. Individual ferrosomes with normal morphology were also observed (Figs. 4E, S5E, and Video S6). Together, these findings indicate that substitution of the two central glycine residues disrupts membrane organization, resulting in heterogeneous membrane structures and impaired formation of discrete ferrosome compartments.

Western blot analysis and densitometric quantification showed substantially reduced FezA and FezB abundance in the GL mutant compared with Δ*fez* cells complemented with the wild-type *fezXAB* operon (Figs. 4G-H and S5B). We then examined whether the FezA TM and GL mutation influence FezA oligomerization using formaldehyde crosslinking. Multiple higher-molecular-weight FezA-containing species were detected in the wild-type operon complementation strain, whereas no detectable higher-order species were observed in the ΔTM mutant (Figs. 4I and S5C). Although ΔTM FezA remained detectable in whole-cell lysates (Fig. 4I), it was predominantly localized to the cytosolic fraction (Fig. 4A bottom). In contrast, the GL mutant retained detectable higher-molecular-weight species despite significantly reduced FezA abundance (Figs. 4G-I and S5D), consistent with its preserved membrane association (Fig. 4G). This comparison suggests that membrane association contributes to the formation or maintenance of detectable higher-order FezA assemblies, rather than oligomerization being determined solely by total FezA abundance. However, a direct role of the TM helix to oligomer assembly cannot be excluded. The retention of higher-molecular-weight species in the GL mutant further suggests that the two central glycine residues are not essential for detectable FezA oligomerization. Together, these results highlight the importance of the FezA TM helix for membrane insertion and ferrosome biogenesis, while implicating the two central glycine residues in maintaining FezAB abundance and proper membrane organization.

### The FezA Glu/Ala-rich region is required for the formation of discrete ferrosome vesicles

Comparative analyses have identified an evolutionary relationship between DUF6110-containing FezA-family proteins and DUF1490-containing PacL proteins, which also exhibit similar predicted protein features^21^. Notably, in *Mycobacterium tuberculosis*, the Glu/Ala-rich region of PacL1 mediates its interaction with the cognate P-type ATPase CtpC and is required to maintain CtpC abundance at the membrane^21^. Given this evolutionary relationship and functional analogy, we tested whether the Glu/Ala-rich region of FezA (AEAKEINE; residues 65–72) contributes to its interaction with FezB. We generated a deletion mutant lacking this region in the operon complementation construct (p*fez*-Δ65–72) and introduced it into the Δ*fur* Δ*fez* background (Fig. 5A). STEM analysis revealed a pronounced defect in ferrosome formation in the Δ65–72 mutant: ∼87% of cells lacked detectable ferrosome granules, while 13% contained thin, strand-like electron-dense structures (Fig. 5A). We next examined whether deletion of this region affected FezAB abundance or FezA oligomerization. Western blot analysis of membrane fractions showed that FezA and FezB abundance remained comparable to that in Δ*fur* Δ*fez* cells complemented with the wild-type *fezXAB* operon (p*fez*) (Figs. 5B and S6A). Furthermore, formaldehyde crosslinking revealed similar patterns of higher-molecular-weight FezA-containing species in the Δ65–72 mutant and the wild-type complementation strain, consistent with preserved detectable FezA oligomerization (Figs. 5C and S6B).

**Fig. 5.**
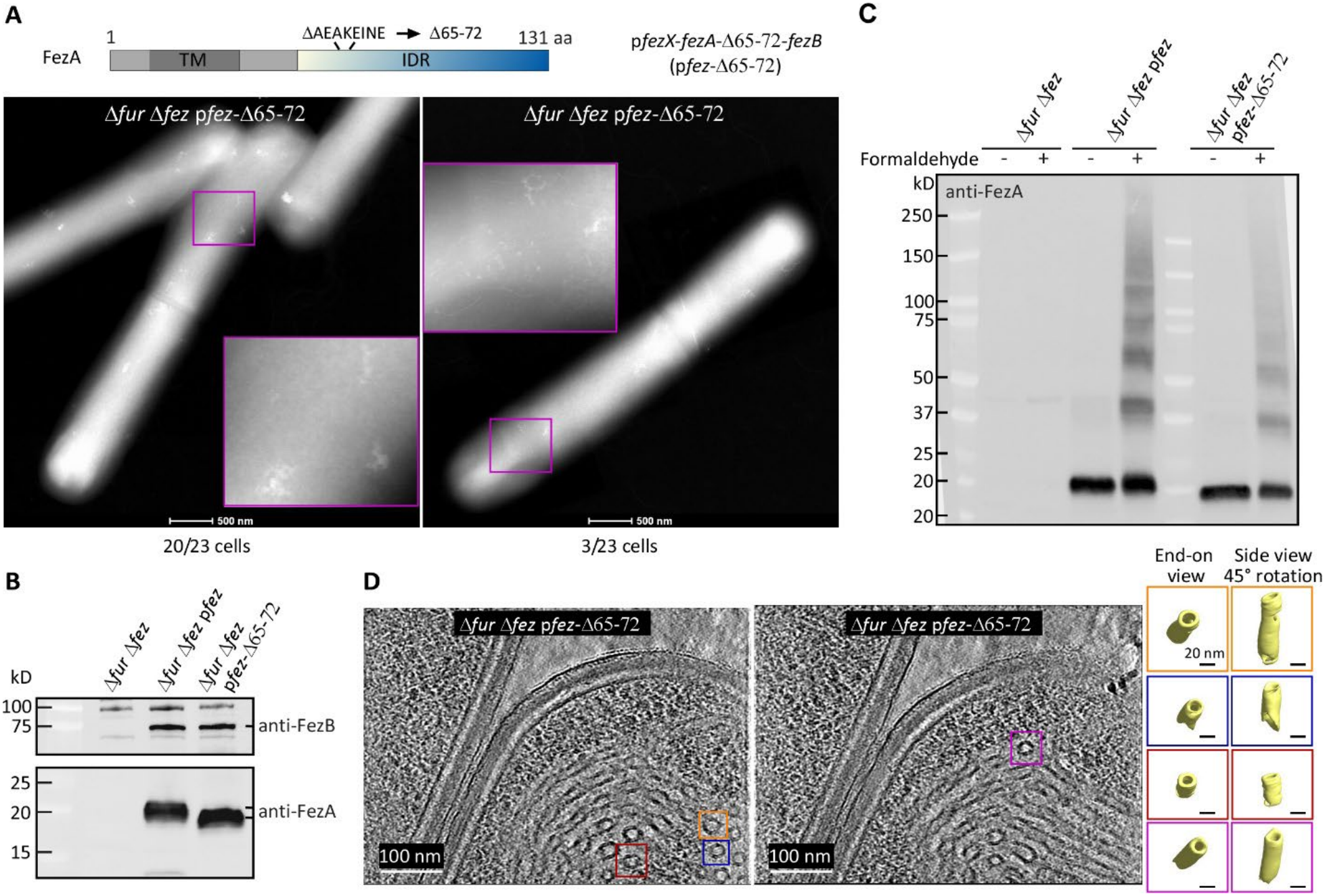
Deletion of the FezA 65–72 region results in aberrant membrane tubule formation. **(A)** Schematic diagram of FezA showing the deletion of the AEAKEINE motif (residues 65–72) to generate the Δ65–72 mutant. Representative STEM images of Δ*fur* Δ*fez* cells complemented with the Δ65–72 mutant (pfez-Δ65–72). Approximately 87% (20/23) of cells lack detectable ferrosome granules (Left), while 13% (3/23) exhibits thin, strand-like electron-dense structures (Right). Magenta boxes indicate the regions shown at higher magnification in the insets. Scale bars, 500 nm. **(B)** Western blot analysis of FezB (top) and FezA (bottom) abundance in the membrane fractions of Δ*fur* Δ*fez* cells carrying the native *fezXAB* operon (p*fez*) or the Δ65–72 mutant (p*fez*-Δ65–72). Neither protein was detectable in the corresponding cytosolic fractions. The bands corresponding to FezB are indicated with a line labeled anti-FezB. **(C)** Formaldehyde crosslinking analysis of FezA in the whole-cell lysates of indicated strains. Samples were analyzed by western blotting using an anti-FezA antibody. **(D)** Representative cryo-ET slices of Δ*fur* Δ*fez* p*fez*-Δ65–72 cells, showing elongated, open tubular membrane structures rather than discrete, closed ferrosome vesicles. Corresponding three-dimensional segmentations of the membrane structures are shown: Left, 3D segmentation viewed along the longitudinal axis of the tubular structure (end-on view); Right, the same segmentation rotated 45° to reveal the tubular structure from the side (side view). Scale bars, 100 nm (tomographic slices) and 20 nm (segmentations).

To further characterize the membrane architecture associated with the Δ65–72 mutant, we performed cryo-ET on vitrified Δ*fur* Δ*fez* cells complemented with p*fez*-Δ65–72 (Fig. S6C). Tomographic slices revealed numerous closely apposed, curved membranes forming extensive multilayered assemblies within the cells (Fig. 5D and Videos S7–S8). Three-dimensional segmentation of representative membrane structures revealed hollow tubes, with central openings apparent in end-on views and elongated profiles visible in side views following a 45° rotation. These open-ended structures were markedly distinct from the closed, spherical morphology of individual ferrosome vesicles. The aberrant membrane architectures observed by cryo-ET observations were consistent with the STEM phenotype, in which most cells lacked detectable electron-dense ferrosome granules, while a subset contained thin, strand-like electron-dense structures (Fig. 5A, D). These observations suggest that aberrant membrane organization compromises the formation of discrete, iron-mineral-containing compartments, although limited mineral accumulation can still occur in some cells. Together, these findings indicate that the FezA Glu/Ala-rich region is required for proper membrane organization and the formation of discrete ferrosome vesicles, despite preserving FezAB abundance and detectable FezA oligomerization.

### The FezA C-terminal IDR regulates ferrosome abundance, morphology, and clustering

Computational analysis of FezA predicted an intrinsically disordered region (IDR) beginning at residue 55 (Fig. S3F-G). Comparative analysis of FezA homologs revealed substantial variation in the length and sequence of their C-terminal IDRs. *C. difficile* FezA (FezA_Cd_) possesses the longest IDR among the homologs examined, whereas other FezA homologs contain IDRs of varying lengths (Fig. S7). This variation prompted us to investigate whether the FezA C-terminal IDR contributes to ferrosome biogenesis and organization, and whether different segments of the IDR have distinct functions. We generated a series of *fezXAB* operon complementation constructs encoding FezA variants with progressive C-terminal truncations: Δ106–131, Δ76–131, and Δ55–131. All constructs retained intact *fezX* and *fezB* (Fig. 6A). Western blot analysis of membrane fractions showed that FezB abundance in the Δ76–131 mutant was comparable to that in the wild-type operon complemented strain (Δ*fez* p*fez)*, whereas the Δ106–131 mutant exhibited reduced abundance of both FezA and FezB. FezB was undetectable in the Δ55–131 mutant (Figs. 6B and S8A-C). The anti-FezA antibody, which was generated against a peptide spanning residues 72–89, could not detect the Δ76–131 or Δ55–131 variants because the antibody-recognized region was partially or completely deleted, respectively. We therefore generated HA-tagged versions of these two variants to assess their abundance. HA immunoblotting confirmed the abundance of Δ76–131 FezA, whereas Δ55–131 FezA exhibited markedly reduced abundance, consistent with the lack of detectable FezB in cells expressing this variant (Figs. 6C and S8D).

**Fig. 6.**
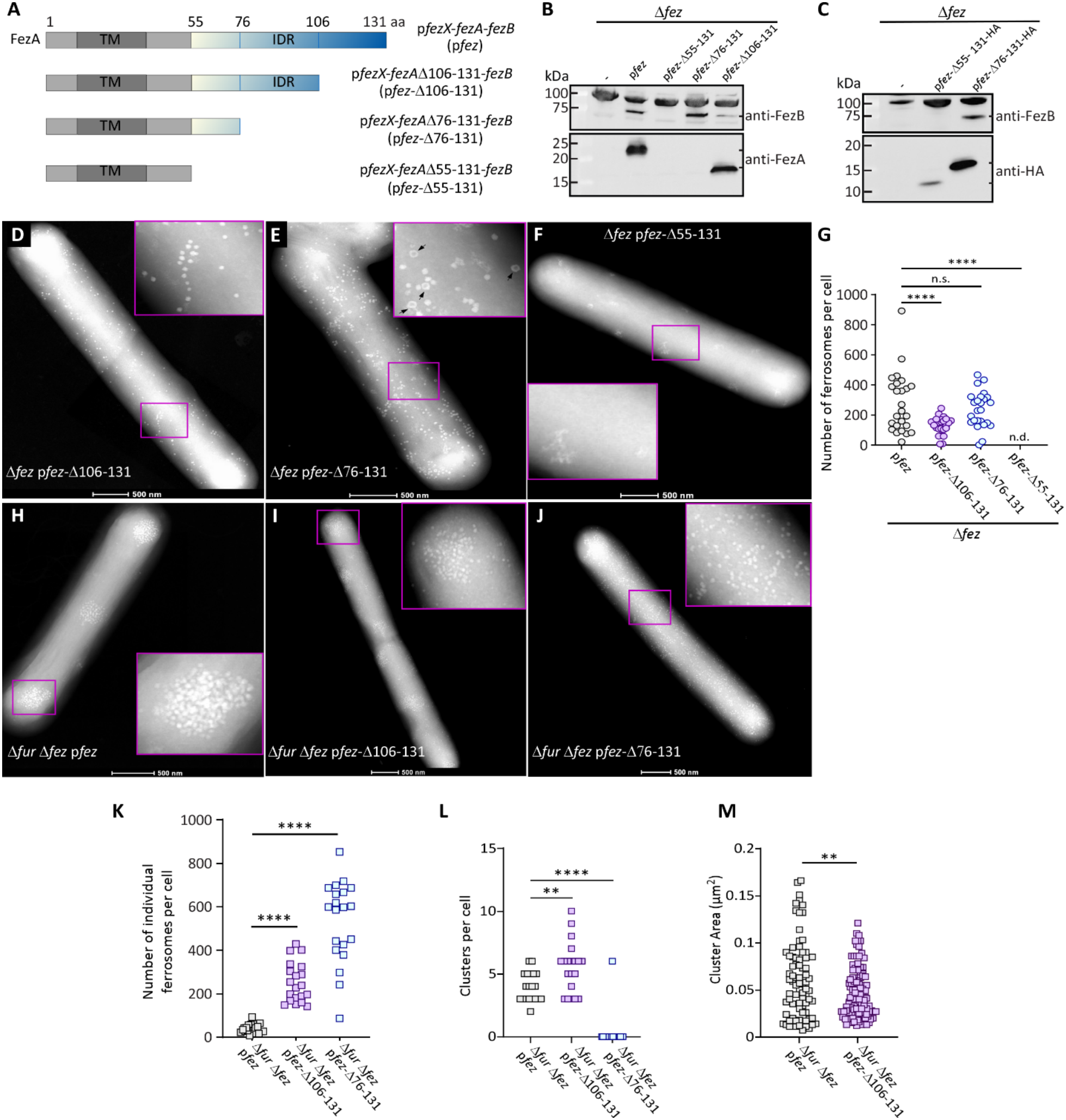
The FezA C-terminal intrinsically disordered region contributes to ferrosome formation and organization. **(A)** Schematic diagrams of the *fezXAB* operon complementation constructs encoding full-length FezA (p*fez*) or FezA variants with C-terminal truncations of the IDR: Δ106–131, Δ76–131, and Δ55–131. All constructs retain intact *fezX* and *fezB*. Numbers indicate amino acid positions in FezA. **(B)** Western blot analysis of FezB (top) and FezA (bottom) in membrane fractions of Δ*fez* cells complemented with the indicated constructs. The bands corresponding to FezB are indicated with a line labeled anti-FezB. **(C)** Western blot analysis of FezB (top) and HA-tagged FezA variants (bottom) in the membrane fractions of Δ*fez* cells expressing the indicated constructs (Δ55–131-HA and Δ76–131-HA). The bands corresponding to FezB are indicated with a line labeled anti-FezB. (**D**–**F**) Representative STEM images of Δ*fez* cells complemented with p*fez*-Δ106–131 (**D**), p*fez*-Δ76–131 (**E**), or p*fez*-Δ55–131 (**F**). Magenta boxes indicate regions shown at higher magnification in the insets. Arrowheads in the inset of (**E**) indicate ring-shaped electron-dense granules. Scale bars, 500 nm. (**G**) Quantification of the number of ferrosomes per cell in Δ*fez* cells complemented with the indicated constructs. n.d., not detected. Statistical significance was determined using a one-way ANOVA test followed by a Dunnet’s multiple comparison test: ****P < 0.0001, n.s., not significant. (**H**–**J**) Representative STEM images of Δ*fur* Δ*fez* cells complemented with p*fez* (**H**), p*fez*-Δ106–131 (**I**), or p*fez*-Δ76–131 (**J**). Magenta boxes indicate regions shown at higher magnification in the insets. Scale bars, 500 nm. (**K**) Quantification of the number of individual ferrosomes per cell in Δ*fur* Δ*fez* cells complemented with p*fez*, p*fez*-Δ106–131, and p*fez*-Δ76–131. Each point represents an individual cell. Statistical significance was determined using a one-way ANOVA test followed by a Tukey’s multiple comparison test: ****P < 0.0001. (**L**) Quantification of the number of ferrosome clusters per cell in Δ*fur* Δ*fez* cells complemented with p*fez*, p*fez*-Δ106–131, and p*fez*-Δ76–131. Each point represents an individual cell. Statistical significance was determined using a one-way ANOVA test followed by a Tukey’s multiple comparion test: **P < 0.01, ****P < 0.0001. (**M**) Quantification of ferrosome cluster area in Δ*fur* Δ*fez* cells complemented with p*fez* and p*fez*-Δ106–131. Each point represents a single cluster. Statistical significance was determined using a Welch’s *t*-test: **P < 0.01.

We next tested how these truncations affected ferrosome formation and morphology in the Δ*fez* background. STEM analysis showed that the Δ106–131 mutant retained the ability to form electron-dense ferrosomes, although their abundance was significantly reduced compared with Δ*fez* p*fez* (Fig. 6D, G). In contrast, the Δ76–131 mutant formed abundant electron-dense granules, ∼4% of which exhibited enlarged, ring-shaped morphologies, with electron-dense iron granules surrounding a less electron-dense central region (Figs. 6E and S8E-G). Despite these morphological alterations, the number of ferrosomes per cell was not significantly different from that in Δ*fez* p*fez* (Fig. 6G). The Δ55–131 mutant, which exhibited markedly reduced FezA and FezB abundance, failed to restore detectable ferrosome formation (Fig. 6F–G). Thus, truncation of the FezA IDR produced distinct effects on ferrosome abundance and morphology, ranging from reduced ferrosome formation to altered granule architecture without a significant change in ferrosome number.

Because ferrosomes form large clusters in the Δ*fur* strain, we next examined whether IDR truncation affected ferrosome organization under Fur-derepressed conditions using the Δ*fur* Δ*fez* background. STEM analysis revealed distinct changes in ferrosome distribution and clustering in the Δ106–131 and Δ76–131 mutants compared with the wild-type complementation control Δ*fur* Δ*fez* p*fez* (Fig. 6H–J). Both mutants contained significantly more individual ferrosomes per cell than the control strain (Fig. 6K), but differed in their clustering patterns. The Δ106–131 mutant displayed an increased number of ferrosome clusters per cell (Fig. 6L), although these clusters were significantly smaller than those in the control strain (Fig. 6M). In contrast, the Δ76–131 mutant showed a pronounced reduction in cluster formation, with nearly all cells lacking detectable ferrosome clusters (Fig. 6L). Notably, the ring-shaped ferrosomes observed in the Δ*fez* background were not detected in the Δ*fur* Δ*fez* cells (Fig. 6E, J), suggesting that their formation may depend on the cellular context. These data indicate that the FezA IDR contributes to ferrosome organization, with different truncations differentially affecting cluster number, cluster size, and the distribution of individual ferrosomes.

To further test whether the extended C-terminal IDR of *C. difficile* FezA contributes to ferrosome organization, we examined whether it could confer this function on a FezA homolog with a shorter IDR. We selected FezA from *Desulfovibrio magneticus* (FezA_Dm_), which contains a relatively short 42-aa IDR, and generated a chimeric construct by appending the extended C-terminal IDR of *C. difficile* FezA (residues 87– 131) (Fig. S9A). The chimeric construct was designed to retain the intact *C. difficile fezX* and *fezB* genes and was introduced into both the Δ*fez* and Δ*fur* Δ*fez* backgrounds. In the Δ*fez* background, addition of the extended IDR did not significantly affect ferrosome formation (Fig. S9B–D). In contrast, in the Δ*fur* Δ*fez* background, FezA_Dm_ supports abundant ferrosome formation, but most ferrosomes remained as individual structures rather than forming the large clusters observed with *C. difficile* FezA (Fig. 6H and S9E). Approximately 3% of the ferrosomes exhibited enlarged, ring-shaped morphologies resembling those observed with the *C. difficile* FezA Δ76–131 mutant (Figs. S9E,G,H and 6E). Appending the extended IDR eliminated these ring-shaped structures and significantly reduced the number of individual ferrosomes per cell, while increasing both the number and size of ferrosome clusters compared with FezA_Dm_ alone (Fig. S9E, F, I-K). Thus, the extended FezA IDR altered ferrosome organization in a heterologous protein background, shifting the distribution from individual ferrosomes toward larger clusters. Together, these data support a role for the FezA C-terminal IDR in ferrosome biogenesis and organization, with different regions contributing to ferrosome abundance, morphology, and clustering. The ability of the extended IDR to promote clustering when appended to a heterologous FezA homolog further supports a transferable role in ferrosome organization.

### Functional conservation of FezA-mediated ferrosome biogenesis and its role in bacterial growth under iron limitation

Given that FezA from the distantly related *D. magneticus* (FezA_Dm_) could support ferrosome formation in *C. difficil*e (Figs. 7B, and S9C, S9E), we asked whether FezA homologs from other species could also function in the *C. difficile* ferrosome system. FezA homologs exhibit relatively low overall sequence identity, with conservation concentrated primarily in the N-terminal region, particularly the transmembrane (TM) helix and tandem GxxxG motifs, whereas the middle and C-terminal regions are more divergent (Fig. S7, S10A, B). Surprisingly, codon-optimized FezA from the closely related *Clostridium scindens* (FezA_Cs_) failed to support detectable ferrosome formation in *C. difficile,* despite sharing substantially higher sequence identity with *C. difficile* FezA than FezA_Dm_ (Figs. 7A–B and S10A-B, E). To assess whether this phenotype was associated with protein abundance or subcellular localization, we generated HA-tagged FezA homologs and performed subcellular fractionation followed by western blot analysis. FezA_Cs_ was undetectable in either membrane or cytosolic fractions, whereas FezA_Dm_ was detectable in the membrane fractions and supported ferrosome formation, as shown above (Figs. 7B–C and S9). Wild-type *C. scindens* cells also produce ferrosomes, confirming that this species possesses a functional ferrosome system (Fig. S10C). These results suggest that sequence similarity alone does not necessarily predict the functional compatibility of heterologous FezA proteins with the *C. difficile* ferrosome system.

**Fig. 7.**
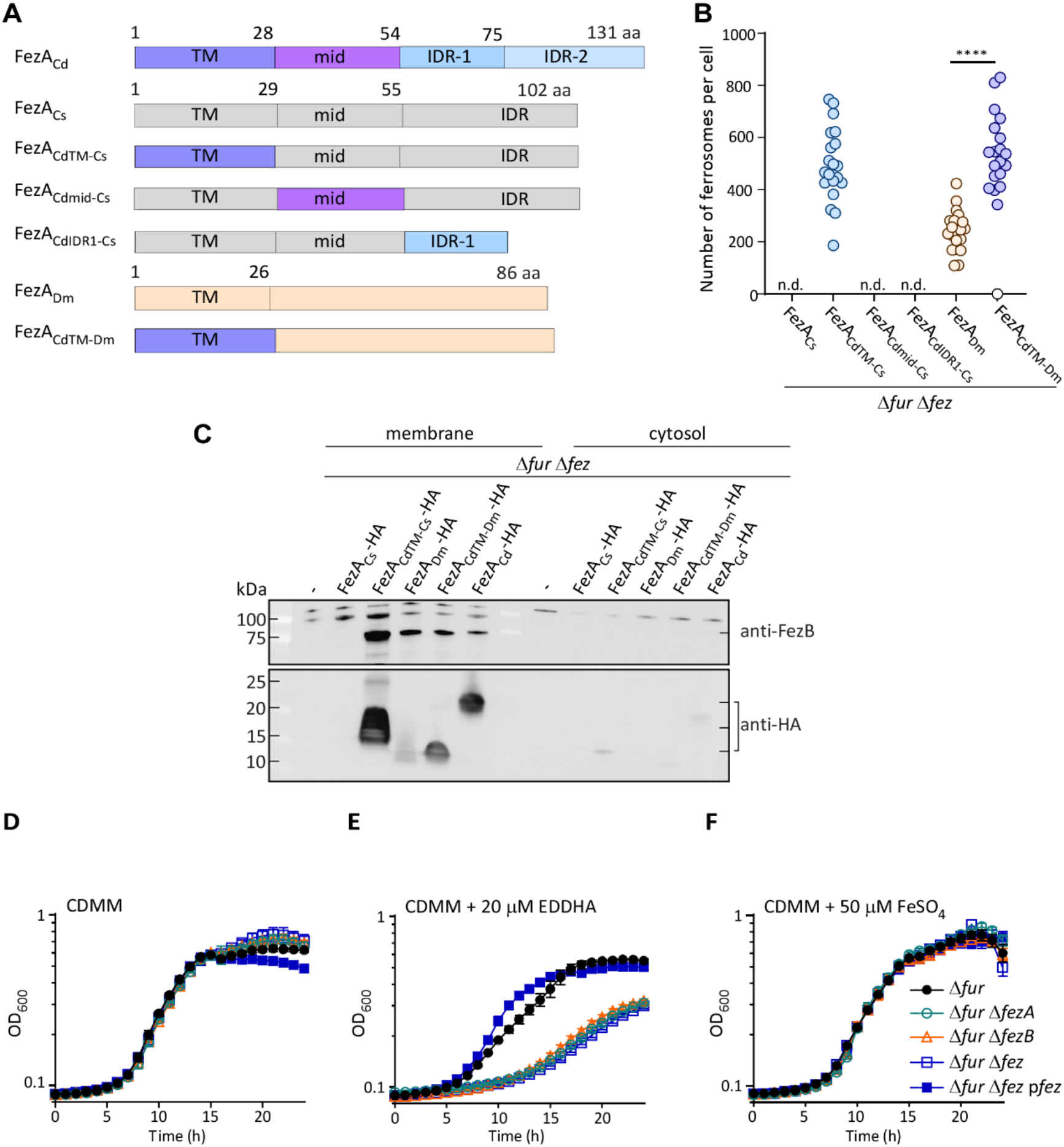
Functional conservation of FezA-mediated ferrosome biogenesis and its contribution to bacterial growth under iron limitation. (**A**) Schematic diagrams of FezA proteins from *C. difficile* (Cd), *Clostridium scindens* (Cs), and *Desulfovibrio magneticus* (Dm), and the corresponding domain-swap constructs. The transmembrane (TM), middle (mid), and intrinsically disordered (IDR) regions are indicated. IDR-1 and IDR-2 denote the two subregions of the *C. difficile* FezA IDR. The indicated FezA variants were expressed in the *C. difficile* Δ*fur* Δ*fez* background together with *C. difficile fezX* and *fezB* and assessed for ferrosome formation (**B**) and protein abundance (**C**). (**B**) Quantification of ferrosome numbers per cell in the indicated strains. Each circle represents an individual cell. n.d., not detected. Statistical significance was determined using one-way ANOVA followed by a Tukey’s multiple comparison test: ****P < 0.0001. (**C**) Western blot analysis of membrane and cytosolic fractions from strains expressing HA-tagged FezA proteins and domain-swap variants. FezA and FezB were detected using anti-HA and anti-FezB antibodies, respectively. The bands corresponding to FezB are indicated with a line labelled anti-FezB. The bands corresponding to HA-tagged FezA variants are labelled with lines labeled anti-HA. (**D-F**) Growth kinetics of Δ*fur*, Δ*fur* Δ*fezA*, Δ*fur* Δ*fezB*, Δ*fur* Δ*fez*, and Δ*fur* Δ*fez* p*fez* strains in iron-free CDMM **(D)**, iron-free CDMM amended with 20 µM EDDHA (**E**), or iron-free CDMM amended with 50 µM FeSO_4_ (**F**).

To identify the FezA regions underlying this functional variation, we generated domain-swap constructs in which individual regions of FezA_Cs_ were replaced with the corresponding regions from *C. difficile* FezA. These included the transmembrane (TM) domain, middle (mid) region, and first subregion of the intrinsically disordered region (IDR-1) (Fig. 7A). Remarkably, replacing the TM domain of FezA_Cs_ with that of FezA_Cd_ restored abundant ferrosome formation (FezA_CdTM-Cs_; Fig. 7B and S10D–E), whereas replacing the mid region or IDR-1 failed to restore detectable ferrosome formation (Fig. 7B and S10F–G). We next asked whether the *C. difficile* TM domain could also enhance the function of FezA_Dm_, which already supported ferrosome formation. Replacing its TM domain with that of FezA_Cd_ TM further increased ferrosome numbers per cell (FezA_CdTM-Dm_; Fig. 7B, and S10H–I). Thus, the *C. difficile* TM domain enhances the ferrosome-forming capacity of both heterologous FezA homologs.

To assess the abundance and subcellular distribution of the domain-swap variants, we generated HA-tagged constructs and performed subcellular fractionation followed by western blot analysis using anti-HA and anti-FezB antibodies (Fig. 7C). Replacing the TM domain of FezA_Cs_ with the *C. difficile* counterpart (FezA_CdTM-Cs_) restored FezA abundance to levels even higher than those of *C. difficile* FezA, with the protein predominantly recovered in the membrane fraction (Figs. 7C and S10K). FezB abundance was also highest in cells expressing FezA_CdTM-Cs_, consistent with the enhanced ferrosome formation observed in this strain. Similarly, FezA_CdTM-Dm_ abundance was higher than that of its parental FezA_Dm_, although FezB abundance remained comparable between the two strains (Fig. 7C). All detectable HA-tagged domain-swap variants were predominantly recovered in the membrane fractions, whereas FezB was detected exclusively in the membrane fractions, with no detectable signal in the corresponding cytosolic fractions (Fig. 7C). Together, these data identify the FezA TM domain as a key determinant of cross-species functional compatibility, potentially by promoting efficient membrane association and protein abundance of heterologous FezA proteins, thereby enhancing their capacity to support ferrosome formation in *C. difficile*.

To determine whether iron stored in ferrosomes can support growth during subsequent iron limitation, we monitored the growth of Δ*fur* strains lacking individual components of the ferrosome system or the entire ferrosome operon (Δ*fur* Δ*fezA*, Δ*fur* Δ*fezB*, or Δ*fur* Δ*fez*) under different iron conditions. Because Fur represses ferrosome production under iron-replete conditions, the Δ*fur* background constitutively produces ferrosomes, allowing cells to accumulate an iron reserve before exposure to iron limitation. Under iron-free CDMM conditions, the Δ*fur*, Δ*fur* Δ*fezA*, Δ*fur* Δ*fezB*, and Δ*fur* Δ*fez* strains exhibited comparable growth kinetics (Fig. 7D). In contrast, under more stringent iron-limiting conditions imposed by adding 20 µM of the membrane-impermeable iron chelator EDDHA to iron-free CDMM, deletion of *fezA*, *fezB*, or the entire *fez* operon substantially impaired growth compared with the Δ*fur* parental strain (Fig. 7E). This growth defect was rescued by complementation with the *fez* operon or by iron supplementation (Fig. 7E–F), indicating that impaired growth under stringent iron limitation was associated with disruption of the ferrosome system and iron availability. Together, these results support a model in which ferrosomes serve as an intracellular iron reserve that helps sustain growth when extracellular iron availability is restricted.

## Discussion

The formation of membrane-bound organelles requires more than the generation of a membrane compartment. It also involves the organization of membrane architecture, recruitment and assembly of specific protein components, and establishment of a specialized biochemical environment that supports organelle function^1,2^. Although these processes are well characterized in eukaryotic organelles, the molecular principles governing bacterial organelle biogenesis remain less understood. Our study identifies FezA as a membrane-organizing protein that promotes ferrosome biogenesis in *C. difficile*. FezA promotes intracellular membrane vesicle formation independently of FezB, which is required for detectable iron mineral accumulation (Figs. 1 and 3), thereby separating compartment formation from the loading of specialized organelle contents. We further found that FezA is required for the abundance of FezB. Deletion of *fezA*, removal of the FezA TM domain, and mutations that substantially reduce FezA abundance (FezA-GL and FezAΔ55-131) all decrease or eliminate FezB, indicating that FezB abundance depends on FezA. Importantly, although FezA forms oligomers in the cell membrane, oligomerization alone is insufficient for proper ferrosome formation. Disruption of the membrane-proximal Glu/Ala-rich region, for example, preserves detectable FezA oligomerization and FezAB abundance but results in aberrant tubular and multilayered membrane structures rather than well-defined, individual ferrosomes (Fig. 5). Thus, ferrosome biogenesis requires not only membrane association and protein assembly but also specific structural elements that coordinate membrane remodeling to generate properly organized compartments.

Membrane remodeling is mediated by proteins that deform or stabilize lipid bilayers through distinct mechanisms, including amphipathic helix insertion, scaffolding of intrinsically curved protein assemblies, and the assembly of higher-order protein structures on membranes^7,24,25^. In eukaryotic cells, BAR-domain proteins and reticulons promote or stabilize membrane curvature through membrane-associated scaffolds, whereas dynamin and ESCRT-III family proteins use higher-order assemblies to drive membrane deformation and remodeling^7,25–27^. Related principles are also found in bacteria, where proteins such as MamY, PspA, and Vipp1 contribute to membrane organization and remodeling through distinct mechanisms, including membrane tubulation, higher-order protein assembly, and membrane deformation^11,28,29^. FezA shares some functional features with these membrane-organizing proteins, particularly its ability to oligomerize and its dependence on multiple structural regions for proper vesicle formation. Topology analysis further showed that the FezA C-terminal region and the ATP-binding and actuator domains of FezB face the cytoplasm on both the cytoplasmic and ferrosome membranes in *C. difficile* (Figs. 2 and S3). This arrangement places the cytoplasmic regions of FezA and FezB on the same side of the ferrosome membrane, providing a topological basis for their interactions during ferrosome biogenesis. However, FezA lacks canonical membrane-remodeling domains and instead contains several distinct elements that contribute to ferrosome biogenesis. Its TM helix supports membrane association and protein abundance (Fig. 4), while the tandem GxxxG motifs, membrane-proximal Glu/Ala-rich region, and C-terminal IDR contribute to different aspects of membrane organization and ferrosome morphology (Figs. 4–6). Together, these findings suggest that FezA functions as a modular membrane-organizing protein, in which different structural regions make distinct contributions to membrane association, protein assembly, compartment formation, and organelle organization. Rather than relying on a single specialized membrane-remodeling domain, FezA appears to coordinate these processes through the combined contributions of its transmembrane and cytoplasmic regions.

The modular organization of FezA raises questions about how membrane-associated proteins function in different lipid environments. Homolog and domain-swap experiments revealed that functional compatibility with the *C. difficile* ferrosome system does not necessarily correlate with overall sequence similarity or phylogenetic relatedness (Figs 7 and S9-S10). Notably, despite its high sequence identity and close evolutionary relationship to *C. difficile* FezA, the *C. scindens* homolog failed to support ferrosome formation, while the more distantly related *D. magneticus* FezA retained this capacity. Replacing the TM region of *C. scindens* FezA with that of *C. difficile* restored its ability to support ferrosome formation, while the *C. difficile* TM region also enhanced the ferrosome-forming capacity of *D. magneticus* FezA (Figs 7 and S9-S10). These results identify the TM region as an important determinant of functional compatibility and suggest that it influences the efficiency of ferrosome biogenesis, at least in part through its effects on FezA abundance and membrane association (Fig. 4). The TM region may also be sensitive to features of the local lipid environment, such as membrane lipid composition, which could influence FezA insertion, assembly, stability, or activity. Small-residue motifs such as GxxxG can facilitate transmembrane helix–helix packing and membrane protein oligomerization, although their effects depend on the surrounding sequence and membrane environment^30,31^. Similarly, transmembrane segments of ER-shaping proteins, such as reticulons and REEPs, can influence protein oligomerization and membrane curvature, often in cooperation with amphipathic helices^26,32^. Although our experiments do not distinguish lipid-dependent effects from other contributions of the TM region, they suggest that transmembrane sequence and membrane context may together influence the functional specificity of bacterial membrane-organizing proteins.

The C-terminal IDR of FezA provides an additional layer of functional control over membrane organization and ferrosome architecture. In eukaryotic cells, IDRs in endocytic adaptor proteins can promote membrane curvature through protein crowding at the membrane surface, independently of structured membrane-remodeling domains^8^. Membrane-associated IDRs can also generate steric pressure and cooperate with membrane-shaping elements to enhance membrane remodeling^33,34^. Although the contributions of IDRs to bacterial membrane organization remain poorly understood, our data suggest that they can also influence the formation and spatial organization of bacterial intracellular compartments. Distinct portions of the FezA C-terminal IDR have distinct contributions to ferrosome biogenesis and organization. Truncation of the distal region (Δ106–131) preserved ferrosome formation but altered cluster organization, whereas deletion of a larger portion (Δ76–131) largely abolished clustering while retaining abundant individual ferrosomes. In contrast, deletion of the entire IDR (Δ55–131) eliminated detectable ferrosome formation (Figs. 6 and S8). These phenotypes suggest that the IDR contains multiple functional elements that contribute to different aspects of ferrosome organization. One possibility is that the flexible IDR promotes membrane remodeling through protein crowding or steric pressure while also facilitating the organization of membrane-associated assemblies. Although the precise mechanisms remain to be determined, these findings suggest that bacterial IDRs can contribute to intracellular vesicle formation and organization beyond their more commonly described roles in protein recruitment or stabilization.

Our physiological analyses connect ferrosome biogenesis to bacterial adaptation under iron limitation. Deletion of *fezA*, *fezB*, or the entire *fez* operon in the Δ*fur* background resulted in impaired growth under iron-limiting conditions. This phenotype was rescued by complementation or iron supplementation (Figs. 7D–F and S11), supporting a physiological role for the ferrosome system in sustaining bacterial growth when iron availability is restricted. These data are consistent with a model in which ferrosomes serve as intracellular iron reserves that support cellular iron requirements when environmental iron becomes limiting. This function is particularly relevant given the dual challenge iron presents to bacteria: it is essential for metabolism but can also promote damaging oxidative chemistry when present in excess^35–38^. Compartmentalizing iron within ferrosomes may allow *C. difficile* to maintain an intracellular iron reserve while limiting the exposure of redox-active iron to the cytosol^20^. In other bacteria, iron stored within bacterioferritin can be mobilized through interactions with bacterioferritin-associated ferredoxin, which facilitates electron transfer and reductive release of stored iron^39–41^. Whether ferrosomes use a similar reductive mechanism or employ distinct pathways for iron mobilization is unclear.

Collectively, this study identifies FezA as a modular membrane-organizing protein that coordinates membrane remodeling and compartment organization during bacterial ferrosome biogenesis. By defining the distinct contributions of its TM helix, membrane-proximal region, and C-terminal IDR, we provide insight into how a small membrane protein lacking canonical membrane-remodeling domains promotes the formation of bacterial organelles. Our findings further establish that membrane compartment formation can be mechanistically separated from the accumulation of specialized organelle contents and demonstrate the physiological importance of the ferrosome system under iron limitation. More broadly, this work advances our understanding of bacterial organelle biogenesis by revealing how modular protein architecture coordinates membrane organization with the formation of specialized biomineralizing compartments.

### Limitations of the study

Although our results demonstrate higher-order FezA assemblies and interactions between FezA and FezB, the stoichiometry and spatial organization of these complexes within the ferrosome membrane remain unresolved. We attempted to purify FezA under lipid-containing conditions intended to stabilize the protein but were unable to obtain purified protein suitable for further characterization. We also explored an in vitro expression approach coupled with liposome reconstitution but were unable to establish a functional reconstitution system. These technical limitations precluded direct examination of FezA-mediated membrane remodeling in a defined biochemical system and detailed structural characterization of FezA-associated assemblies. Thus, how the distinct FezA regions cooperate to organize membrane compartments and how FezA-associated assemblies contribute to this process remain important mechanistic questions. Additionally, although our physiological results support a role for ferrosomes as intracellular iron reserves, how stored iron is mobilized and made available for cellular metabolism remains to be determined.

## RESOURCE AVAILABILITY

### Lead contact

Requests for further information and resources should be directed to the lead contact, Hualiang Pi

### Materials availability

All unique and stable reagents and plasmids generated in this study are available from the lead contact with a materials transfer agreement.

### Data and code availability

All data supporting the findings of this study are available in the manuscript and its Supplemental Information. This study did not generate original code. Any additional information required to reanalyze the data reported in this paper is available from the lead contact upon request.

## Acknowledgments

We thank Dr. Andrew Goodman and members of the Pi Laboratory for critical review of the manuscript. We thank Dr. Dale Chaput of the University of South Florida Proteomics Core Facility for her support with the proteomic experiments. This work was supported by the National Institutes of Health grant DP2 AI184552 (H.P.) and the Searle Scholars Program through a Searle Scholar Award (SSP-2025-109) to H.P. The content of this publication is solely the responsibility of the authors and does not necessarily represent the official views of the funding agencies.

## Author contributions

K.M.F. and H.P. conceived and designed the experiments. Y.L. performed the proteinase K assays, FIB milling, and cryo-ET data collection and analysis, Y.L. and K.M.F. conducted STEM imaging, D.W. generated the FLAG-tagged CD196_0822 construct, Y.J. and K.M.F conducted the physiological experiments, G.W. and J.L. contributed to cryo-ET data analysis, J.M.B. provided technical training in FIB milling. K.M.F. performed all other experiments. K.M.F. and H.P. wrote the paper with input from all authors. All authors reviewed the paper.

## Methods

### Key resources table

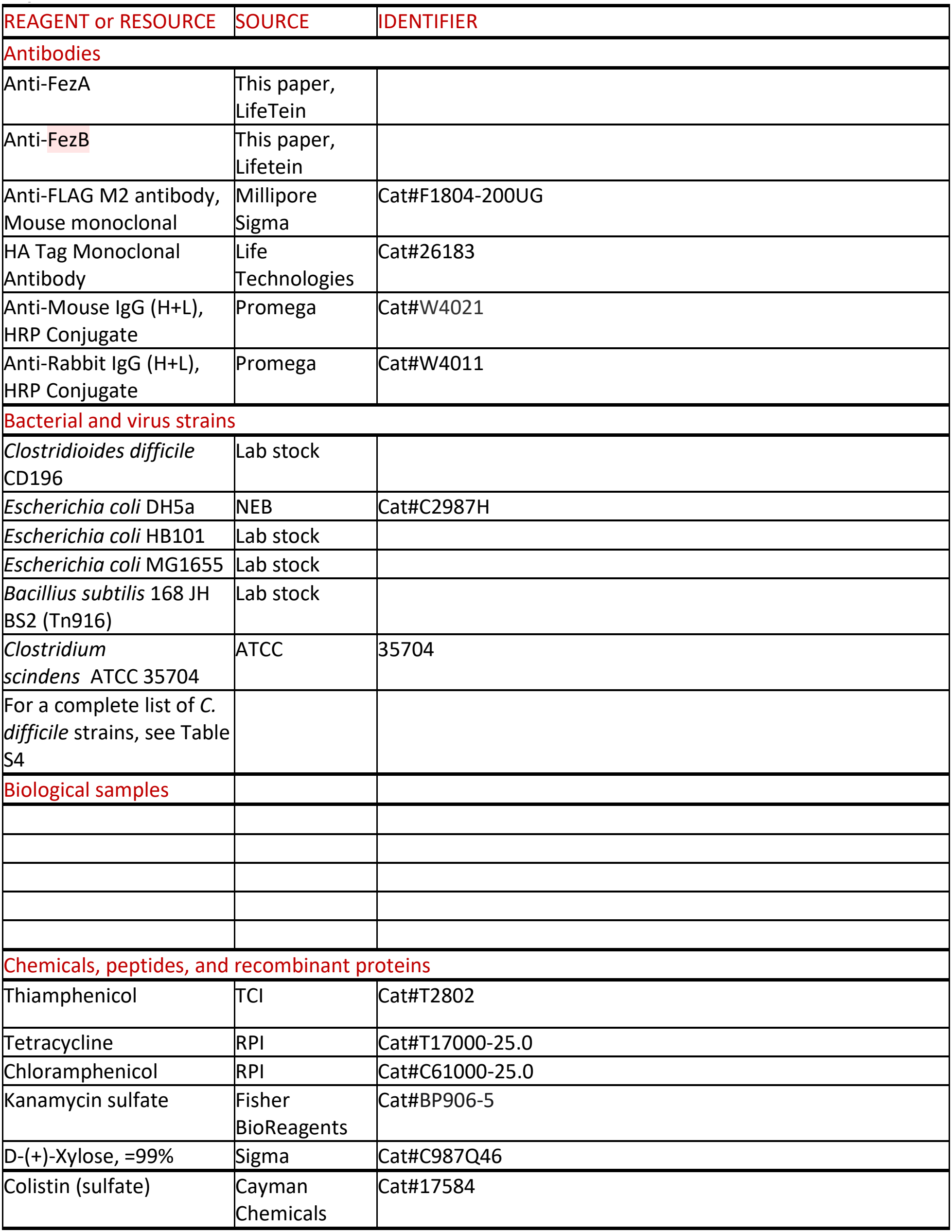
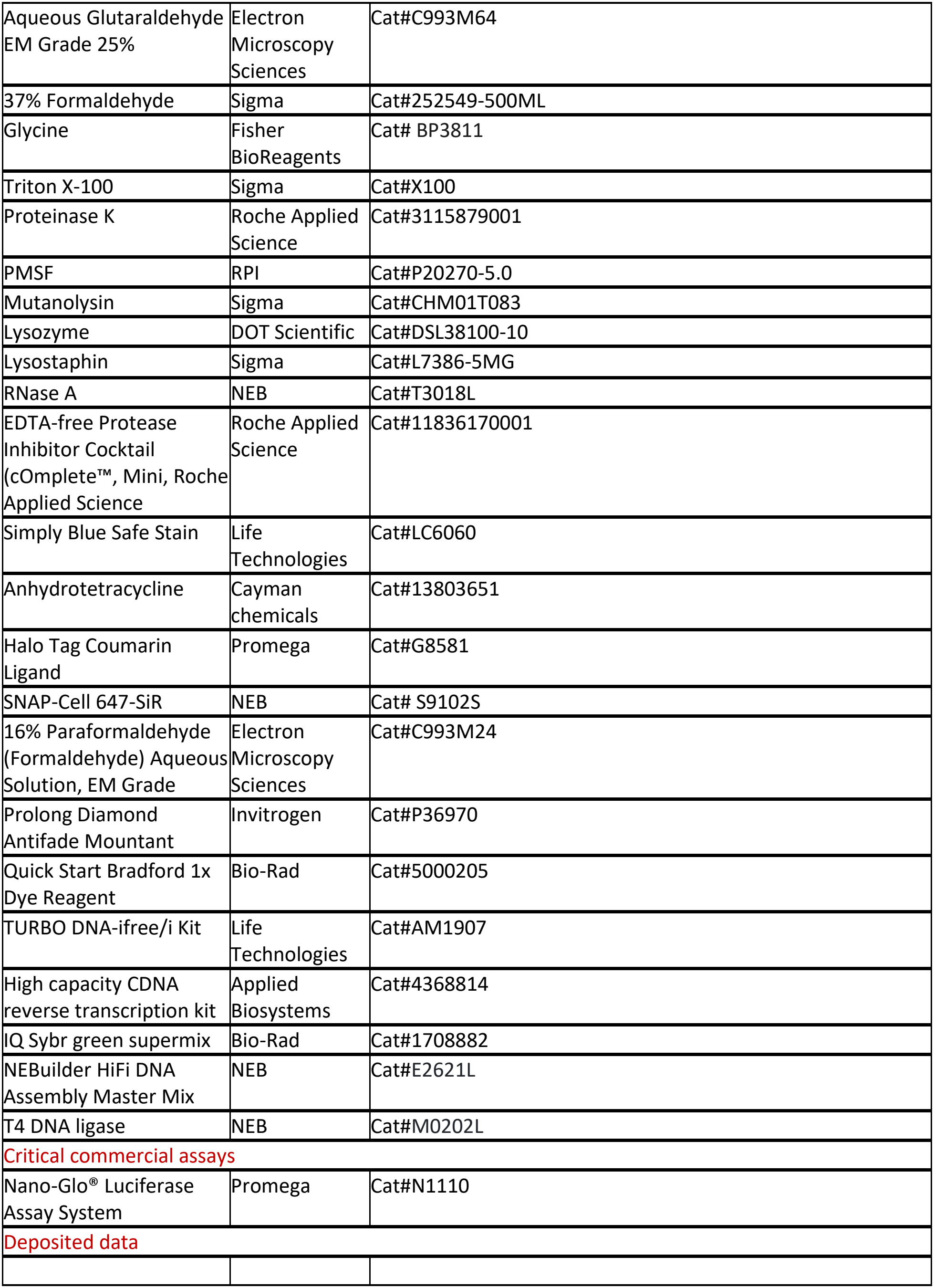
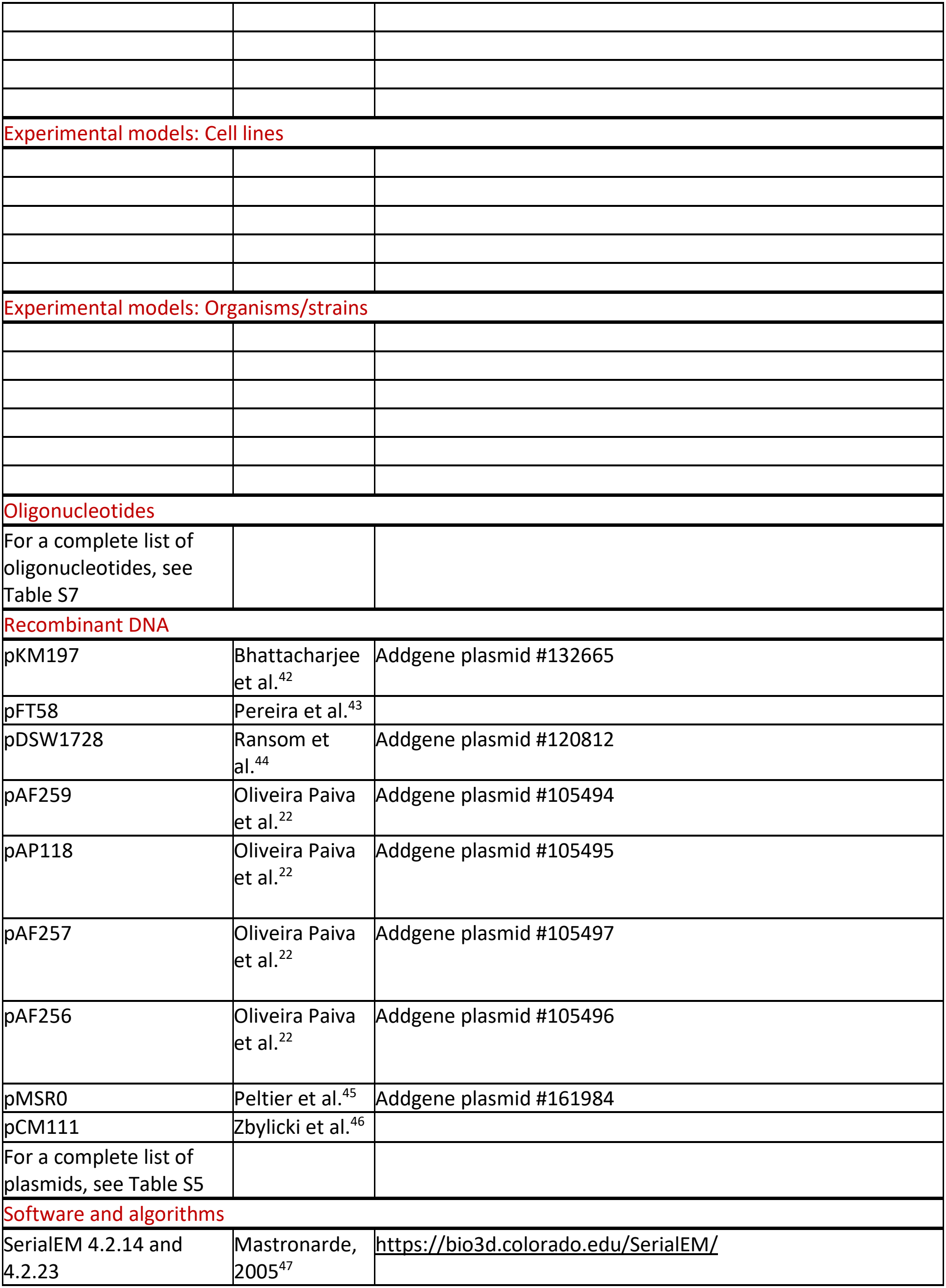
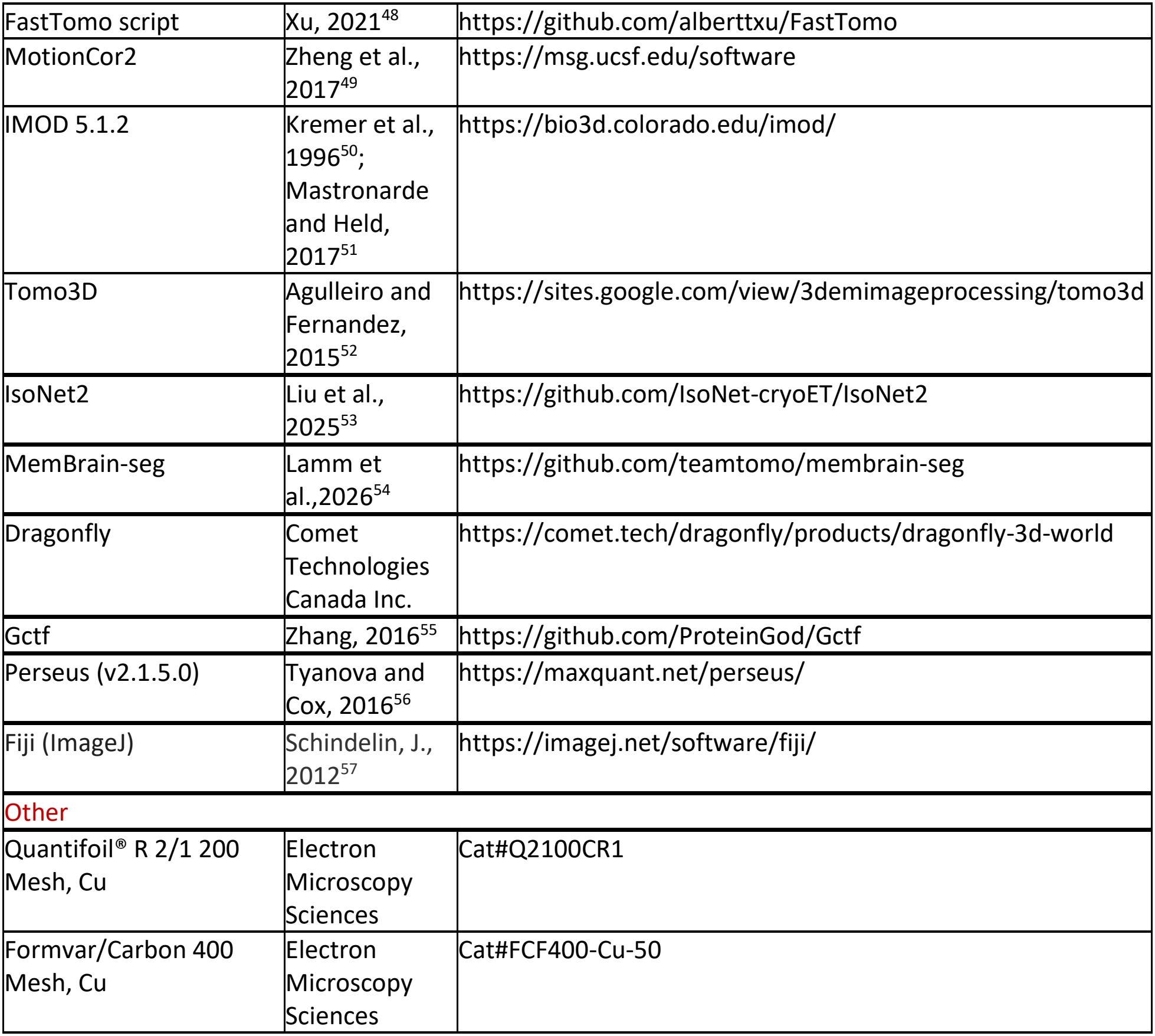

| REAGENT or RESOURCE | SOURCE | IDENTIFIER |
|---|---|---|
| Antibodies |  |  |
| Anti-FezA | This paper, LifeTein |  |
| Anti-FezB | This paper, Lifetein |  |
| Anti-FLAG M2 antibody, Mouse monoclonal | Millipore Sigma | Cat#F1804-200UG |
| HA Tag Monoclonal Antibody | Life Technologies | Cat#26183 |
| Anti-Mouse IgG (H+L), HRP Conjugate | Promega | Cat#W4021 |
| Anti-Rabbit IgG (H+L), HRP Conjugate | Promega | Cat#W4011 |
| Bacterial and virus strains |  |  |
| *Clostridioides difficile* CD196 | Lab stock |  |
| *Escherichia coli* DH5a | NEB | Cat#C2987H |
| *Escherichia coli* HB101 | Lab stock |  |
| *Escherichia coli* MG1655 | Lab stock |  |
| *Bacillius subtilis* 168 JH BS2 (Tn916) | Lab stock |  |
| *Clostridium scindens* ATCC 35704 | ATCC | 35704 |
| For a complete list of *C. difficile* strains, see Table S4 |  |  |
| Biological samples |  |  |
| Chemicals, peptides, and recombinant proteins |  |  |
| Thiamphenicol | TCI | Cat#T2802 |
| Tetracycline | RPI | Cat#T17000-25.0 |
| Chloramphenicol | RPI | Cat#C61000-25.0 |
| Kanamycin sulfate | Fisher BioReagents | Cat#BP906-5 |
| D-(+)-Xylose, =99% | Sigma | Cat#C987Q46 |
| Colistin (sulfate) | Cayman Chemicals | Cat#17584 |
| Aqueous Glutaraldehyde EM Grade 25% | Electron Microscopy Sciences | Cat#C993M64 |
| 37% Formaldehyde | Sigma | Cat#252549-500ML |
| Glycine | Fisher BioReagents | Cat# BP3811 |
| Triton X-100 | Sigma | Cat#X100 |
| Proteinase K | Roche Applied Science | Cat#3115879001 |
| PMSF | RPI | Cat#P20270-5.0 |
| Mutanolysin | Sigma | Cat#CHM01T083 |
| Lysozyme | DOT Scientific | Cat#DSL38100-10 |
| Lysostaphin | Sigma | Cat#L7386-5MG |
| RNase A | NEB | Cat#T3018L |
| EDTA-free Protease Inhibitor Cocktail (cOmplete™, Mini, Roche Applied Science | Roche Applied Science | Cat#11836170001 |
| Simply Blue Safe Stain | Life Technologies | Cat#LC6060 |
| Anhydrotetracycline | Cayman chemicals | Cat#13803651 |
| Halo Tag Coumarin Ligand | Promega | Cat#G8581 |
| SNAP-Cell 647-SiR | NEB | Cat# S9102S |
| 16% Paraformaldehyde (Formaldehyde) Aqueous Solution, EM Grade | Electron Microscopy Sciences | Cat#C993M24 |
| Prolong Diamond Antifade Mountant | Invitrogen | Cat#P36970 |
| Quick Start Bradford 1x Dye Reagent | Bio-Rad | Cat#5000205 |
| TURBO DNA-ifree/i Kit | Life Technologies | Cat#AM1907 |
| High capacity CDNA reverse transcription kit | Applied Biosystems | Cat#4368814 |
| IQ Sybr green supermix | Bio-Rad | Cat#1708882 |
| NEBuilder HiFi DNA Assembly Master Mix | NEB | Cat#E2621L |
| T4 DNA ligase | NEB | Cat#M0202L |
| Critical commercial assays |  |  |
| Nano-Glo® Luciferase Assay System | Promega | Cat#N1110 |
| Deposited data |  |  |
| Experimental models: Cell lines |  |  |
| Experimental models: Organisms/strains |  |  |
| Oligonucleotides |  |  |
| For a complete list of oligonucleotides, see Table S7 |  |  |
| Recombinant DNA |  |  |
| pKM197 | Bhattacharjee et al.<sup>42</sup> | Addgene plasmid #132665 |
| pFT58 | Pereira et al.<sup>43</sup> |  |
| pDSW1728 | Ransom et al.<sup>44</sup> | Addgene plasmid #120812 |
| pAF259 | Oliveira Paiva et al.<sup>22</sup> | Addgene plasmid #105494 |
| pAP118 | Oliveira Paiva et al.<sup>22</sup> | Addgene plasmid #105495 |
| pAF257 | Oliveira Paiva et al.<sup>22</sup> | Addgene plasmid #105497 |
| pAF256 | Oliveira Paiva et al.<sup>22</sup> | Addgene plasmid #105496 |
| pMSR0 | Peltier et al.<sup>45</sup> | Addgene plasmid #161984 |
| pCM111 | Zbylicki et al.<sup>46</sup> |  |
| For a complete list of plasmids, see Table S5 |  |  |
| Software and algorithms |  |  |
| SerialEM 4.2.14 and 4.2.23 | Mastronarde, 2005<sup>47</sup> | https://bio3d.colorado.edu/SerialEM/ |
| FastTomo script | Xu, 2021<sup>48</sup> | https://github.com/alberttxu/FastTomo |
| MotionCor2 | Zheng et al., 2017<sup>49</sup> | https://msg.ucsf.edu/software |
| IMOD 5.1.2 | Kremer et al., 1996<sup>50</sup>; Mastronarde and Held, 2017<sup>51</sup> | https://bio3d.colorado.edu/imod/ |
| Tomo3D | Agulleiro and Fernandez, 2015<sup>52</sup> | https://sites.google.com/view/3demimageprocessing/tomo3d |
| IsoNet2 | Liu et al., 2025<sup>53</sup> | https://github.com/IsoNet-cryoET/IsoNet2 |
| MemBrain-seg | Lamm et al.,2026<sup>54</sup> | https://github.com/teamtomo/membrain-seg |
| Dragonfly | Comet Technologies Canada Inc. | https://comet.tech/dragonfly/products/dragonfly-3d-world |
| Gctf | Zhang, 2016<sup>55</sup> | https://github.com/ProteinGod/Gctf |
| Perseus (v2.1.5.0) | Tyanova and Cox, 2016<sup>56</sup> | https://maxquant.net/perseus/ |
| Fiji (ImageJ) | Schindelin, J., 2012<sup>57</sup> | https://imagej.net/software/fiji/ |
| Other |  |  |
| Quantifoil® R 2/1 200 Mesh, Cu | Electron Microscopy Sciences | Cat#Q2100CR1 |
| Formvar/Carbon 400 Mesh, Cu | Electron Microscopy Sciences | Cat#FCF400-Cu-50 |

### Bacterial Strains and Growth Conditions

*E. coli* strains used for cloning were grown aerobically in LB media supplemented with 25 µg/ml chloramphenicol, 50 µg/ml carbenicillin, or 10 µg/ml tetracycline, as needed.

*C. difficile* strains were grown in an anaerobic chamber (Coy Laboratory Products) under an atmosphere composition of 90% nitrogen, 5% hydrogen, and 5% carbon dioxide. *C. difficile* was grown in brain-heart-infusion broth (RPI) supplemented with 0.5% yeast extract (RPI) (BHIS) or TY (3% tryptone, 2% yeast extract, 0.1% sodium thioglycolate) at 37°C. For growth in iron-limited conditions, *C. difficile* was grown in *C. difficile* minimal medium (CDMM), prepared as described previously^58^ without the addition of iron (10 mg/mL casamino acids, 0.5 mg/ml L-tryptophan, 0.5 mg/ml L-cysteine, 5 mg/ml Na_2_HPO_4_, 5 mg/ml NaHCO_3_, 0.9 mg/ml KH_2_PO_4_, 0.9 mg/ml NaCl, 10 mg/ml glucose, 0.04 mg/ml (NH_4_)_2_SO_4_, 0.0196 mg/ml CaCl_2_, 0.02 mg/ml MgCl_2_ · 6H_2_O, 0.01 mg/ml MnCl_2_ · 4H_2_O, 0.001 mg/ml CoCl_2_ · 6H_2_O, 0.001 mg/ml D-biotin, 0.001 mg/ml calcium-D-pantothenate, 0.001 mg/ml pyridoxine). Thiamphenicol (10 µg/ mL) was added as needed.

*C. scindens* was grown anaerobically in BHISS broth (37 g/L BHI, 5 g/L yeast extract, 0.008 g/L CaCl_2_, 0.008 g/L MgSO_4_, 0.04 g/L K_2_HPO_4_, 0.04 g/L KH_2_PO_4_, 0.4 g/L NaHCO_3_, 0.08 g/L NaCl, 1 g/L L-cysteine, 2 g/L fructose).

### Plasmid Construction

All oligonucleotides and synthesized gene fragments are listed in Table S7. Details for all plasmid assemblies are provided in Table S6 and a complete list of plasmids is in Table S5. All PCR reactions were performed with Phusion High-Fidelity PCR Master Mix with HF Buffer (NEB). Gibson assemblies were performed with NEBuilder HiFi DNA Assembly Master Mix (NEB) and ligations were performed with T4 DNA ligase (NEB). Plasmids were transformed into DH5a *E. coli* and confirmed with whole plasmid sequencing.

### *C. difficile* strain construction

To construct the Δ*fezA* and Δ*fezA* Δ*fezB* strains, pKM197-fezA-g2 and pKM197-fezAB-fezAg2 were transformed into *E. coli* MG1655 to generate multimers of the plasmids. Plasmid extracted from MG1655 was transformed into *B. subtilis* JH BS2 for conjugation into *C. difficile*. For conjugations of plasmids from *B. subtilis* into *C. difficile*, 100 µl of the donor *B. subtilis* grown in BHI broth (37 g/L BHI) supplemented with 2.5 µg/ml tetracycline and 2.5 µg/ml chloramphenicol was mixed with 100 µl of *C. difficile* CD196 grown in BHIS. The mixture was plated on one BHIS agar plate and incubated overnight at 37°C anaerobically. Growth from the mating plate was scraped, resuspended in BHIS, and plated onto BHIS agar plates supplemented with 50 µg/ml kanamycin and 10 µg/ml thiamphenicol. Transconjugant colonies were patched onto BHIS plates supplemented with 10 µg/ml tetracycline and BHIS plates supplemented with 10 µg/ml thiamphenicol. Transconjugants which were thiamphenicol-resistant and tetracycline-sensitive were plated on TY agar supplemented with 1% xylose and 10 µg/ml thiamphenicol for three passages. Individual colonies were screened for the *fezA* deletion with PCR with primers “Fez_SalI_fwd2” and “Fez_seq3_rv”. To screen for the deletion of both *fezA* and *fezB,* primers “fezX-merodiploid-conf-fwd” and “fezB-conf-rev-3” were used. The pKM197 plasmid was cured from the strains by passaging ten times in BHIS.

To construct the Δ*fezXAB* (Δ*fez*) strain, pKM197e-fezXAB-fezXg3 was transformed into *E. coli* HB101 and conjugated into Δ*fezA* Δ*fezB*. The *E. coli* HB101 donor strain was grown overnight on LB agar plates supplemented with 25 µg/mL chloramphenicol and 10 µg/mL tetracycline. Prior to mating, 400 µl of mid-log *C. difficile* culture was heat-shocked at 50°C for 10 minutes. The HB101 donor cells were then scraped from the LB agar plate and resuspended into the heat-shocked *C. difficile* culture. The mixture was spotted onto BHI agar plates and incubated at 37°C for 16 h. Growth from the BHI agar plate was harvested, resuspended in BHIS, and plated onto BHIS agar plates supplemented with 50 µg/ml colistin and 10 µg/ml thiamphenicol. Transconjugants were plated onto TY agar supplemented with 1% xylose and 10 µg/ml thiamphenicol for three passages. Mutants were confirmed by PCR with primers “fezX_ck2_fwd” and “fezB_ck2_rev”. The pKM197e plasmid was cured from the strain by passaging ten times in BHIS. To construct Δ*fur* strains, pKM197e-fur-furg2 was conjugated into CD196, Δ*fezA*, ΔfezB, and Δ*fezXAB* strains to generate Δ*fur*, Δ*fur* Δ*fezA*, Δ*fur* Δ*fezB*, and Δ*fur* Δ*fezXAB* using the same method. Deletion of *fur* was confirmed with PCR using “fur_fwd_KO_check” and “fur_rev_KO_check”. To construct Δ*fur* Δ*CD196_0822,* pKM197e-0822-0822g was conjugated into Δ*fur* using the same protocol and deletion of *CD196_0822* was confirmed with PCR using “CD196_0822_KO_check_F” and “CD196_0822_KO_check_R”. All gene deletions were confirmed with Sanger sequencing and whole genome sequencing.

For all *C. difficile* complementation strains, plasmids were introduced into *C. difficile* via conjugation through *E. coli* HB101. To construct the strains used in the split-luciferase assay, the HB101 donor strains were grown with 25 µg/ml chloramphenicol and 50 µg/ml carbenicillin prior to conjugation.

### STEM imaging

For STEM imaging of WT *C. difficile* and strains derived from the Δ*fez* strain, cells were inoculated into iron-free CDMM and grown overnight at 37°C. Overnight cultures were then diluted 1:50 into fresh iron-free CDMM and grown for 24 h at 37°C. FeSO_4_ was then added to a final concentration of 200 µM, and cells were incubated for three additional hours at 37°C before grid preparation. For strains constructed in the Δ*fur* strain background, overnight cultures were grown in BHIS, subcultured 1:50 into fresh BHIS, and grown for 6 h at 37°C before grid preparation. Following growth, 5 mL of culture was removed from the anaerobic chamber, pelleted for 7 minutes at 4000 rpm and washed three times with 0.1 M HEPES pH 7.0. Washed cells were incubated on formvar/carbon copper grids (EMS) for 25 min and then fixed with 2.5% glutaraldehyde in 0.1 M HEPES for 30 min. Grids were washed three times with water after fixation. STEM imaging was performed with a FEI Tecnai Osiris TEM operating at 200 kV in the high-angle annular dark-field scanning transmission electron microscopy (HAADF-STEM) mode at the Yale Institute of Nanoscience and Quantum Engineering. Ferrosome quantification was performed using Image J.

### Cell fractionation

To separate the membrane and cytosolic fraction of *C. difficile*, WT and strains derived from Δ*fez* were inoculated into iron-free CDMM and grown overnight. Overnight cultures were subcultured into 30 mL of fresh iron-free CDMM and grown for 24 h. For strains in the Δ*fur* background, cultures were grown overnight in BHIS, diluted 1:50 into 30 mL of fresh BHIS, and then grown for 6 h. Following growth, 30 mL of culture was pelleted at 4000 rpm for 20 minutes. Cell pellets were resuspended in 1 mL lysis Buffer (50 mM Tris-HCl pH 7.5, 150 mM NaCl, 5 mM EDTA, 1 mM PMSF) and lysed with five rounds of bead beating (FastPrep-24, MP Biomedicals) at 4.5 M/s for 45 seconds with lying Matrix B tubes (MP Biomedicals). Cell debris was removed by centrifuging at 10,000 x g for 20 min at 4°C. The resulting supernatant was then ultracentrifuged at 80,000 rpm (Beckman TLA-100.2 rotor) for 1 hour at 4°C. The supernatant was collected as the cytosolic fraction. The pellet was resuspended in lysis buffer as the membrane fraction. Protein concentration in both fractions was determined using the Bradford Assay (Bio-Rad), and protein concentrations were adjusted to 1 mg/ml and mixed with 6X SDS reducing buffer (Bioworld) for western blot analysis.

### Crosslinking Experiments

All strains were grown overnight in BHIS. Overnight cultures were subcultured into 60 mL of fresh BHIS and then grown for 6 h at 37°C. Cultures (60 mL) were pelleted at 4000 rpm for 20 minutes, washed with 0.5X PBS inside the anaerobic chamber, and then pelleted again at 4000 rpm for 20 minutes. Pellets were resuspended in 0.5X PBS + 1% formaldehyde to an OD_600_ of 5 and incubated at room temperature for 10 minutes inside the anaerobic chamber. Crosslinking was quenched by adding glycine to a final concentration of 0.1 M, followed by incubation at room temperature for 15 min. Samples were then pelleted at 4000 rpm for 10 min, washed one time in 0.5X PBS, and then pelleted again. Pellets were resuspended in 1 mL of lysis Buffer (50 mM Tris-HCl pH 7.5, 150 mM NaCl, 5mM EDTA, 1mM PMSF) and lysed by three rounds of bead beating with lysing matrix B beads at 4.5 M/s for 45 seconds. Cell debris was removed by centrifugation at 10,000 x g for 5 minutes. Protein concentration in the supernatant was determined using the Bradford assay, adjusted to 1 mg/ml and then mixed with 6X SDS buffer for western blotting.

### Ferrosome Isolation

*C. difficile* Δ*fur* Δ*fez* complemented with p*fezX-fezA-HA-fezB-HA* was grown overnight in BHIS supplemented with 10 µg/ml thiamphenicol. Overnight cultures were subcultured 1:50 into 1 L of fresh BHIS containing 10 µg/ml thiamphenicol and grown for 8 h. Cells were harvested and resuspended in lysis buffer (10 mM Tris-HCl, pH 8.0, 50 mM NaCl, 1 mM EDTA, and 250 mM sucrose) supplemented with EDTA-free cOmplete protease inhibitor cocktail (Roche). Cells were lysed by sonication, and cell debris was removed by centrifugation at 12,000 rpm for 30 min at 4°C. The clarified lysates were layered onto a 65% sucrose cushion and ultracentrifuged at 40,000 rpm (Beckman Type 70 Ti Fixed-Angel rotor) for 2 h at 4°C. The resulting pellet was washed with 50 mM Tris-HCl (pH 8.0) and resuspended in Tris-NaCl buffer (50 mM Tris-HCl, pH 7.5; 150 mM NaCl; 5 mM MgCl₂). Isolated ferrosomes were imaged with TEM.

### TEM imaging

Isolated ferrosomes were resuspended in 200 μL of Tris-NaCl buffer (50 mM Tris-HCl, pH 7.5; 150 mM NaCl; 5 mM MgCl₂). The suspension was diluted twofold and 8 μL of the diluted sample was applied to a glow-discharged (30 s) carbon-coated 200-mesh copper grid. After 1 min, excess liquid was removed by blotting with filter paper. Grids were then air-dried at room temperature for 10 min prior to imaging. Electron micrographs were acquired using a JEOL JEM-1400Plus transmission electron microscope operated at 80 kV.

### Proteinase K protection assay

The proteinase K protection assay was adapted from a previously described method^59^. Isolated ferrosomes were gently resuspended in 200 µL Tris-NaCl buffer and subjected to four treatment conditions: untreated control, Triton X-100 alone, Triton X-100 plus proteinase K, and proteinase K alone. For detergent treatment, Triton X-100 was added to a final concentration of 0.5%, and samples were incubated at room temperature for 20 min with shaking. Proteinase K was subsequently added to a final concentration of 20 µg/mL. Equal volumes of Tris-NaCl buffer were added to the untreated control samples to match the addition volume. All samples were incubated at 37°C for 30 min with shaking. To stop the proteinase K digestion, PMSF was added to a final concentration of 2.5 mM, followed by incubation at room temperature for 5 min.

Protoplasts for proteinase K protection assay were prepared using a previously described method for *C. difficile*^60^. Δ*fur* Δ*fez*, Δ*fur* Δ*fez* complemented with p*fezX-fezA-HA-fezB-HA*, and Δ*fur* Δ*CD196_0822* complemented with p*0822-FLAG* strains were grown overnight in BHIS, subcultured into 25 mL of fresh BHIS and then grown for 4 h. Cells were harvested and pellets were washed once with 1 mL of ice-cold Tris-sucrose (TS) buffer (10 mM Tris-HCl, pH 7.0, 10mM MgCl_2_, and 0.5 M sucrose) and recovered by centrifugation at 3000 x g for 15 min at 4°C. Washed pellets were gently resuspended in 1 mL TS buffer containing 60 μg/mL mutanolysin (Thomas), 1 mg/mL lysozyme (Thomas), 50 μg/mL lysostaphin (Thomas), 250 μg/mL RNase A (NEB), and 1:50 (v/v) EDTA-free Protease Inhibitor Cocktail (Roche) and followed by incubation at 37°C for 2 h with gentle rotation. Protoplasts were collected by centrifugation at 3000 x g for 20 min at 4℃, washed once with 1 mL of ice-cold TS buffer, and resuspended in 500 μL of TS buffer. Proteinase K treatment was performed as described above for isolated ferrosomes.

### Mass spectrometry

Protein samples were solubilized with 5% SDS in 50mM triethylammonium bicarbonate (TEAB) and processed using S-traps (Protifi). Briefly, proteins were reduced with dithiothreitol (DTT), alkylated with iodoacetamide (IAA), acidified with phosphoric acid, and combined with S-trap buffer (90% methanol, 100mM TEAB). The protein solutions were loaded onto the S-trap column and centrifuged at 4000 x g for 30 s. S-traps were washed three times with S-trap buffer, with centrifugation at 4000 x g for 30 s each wash. Trypsin/LysC (Promega) was added to the S-trap filter at 1:50 (w:w) and incubated overnight at 37°C. Peptide digests were sequentially eluted with 1) 50mM TEAB, 2) 0.1% formic acid in water, 3) 50% acetonitrile in water containing 0.1% formic acid, with centrifugation at 4,000 x g for 1 min for each elution. Peptides were completely dried in a SpeedVac concentrator and resuspended in 0.1% formic acid/water.

Peptide samples were separated on a 25 cm Aurora Ultimate Series 4 XT C18 column (Ion Opticks) over 60 minutes, using a Vanquish Neo UHPLC (Thermo), and analyzed using a hybrid quadrupole Orbitrap mass spectrometer (Excedion Pro, Thermo). Peptides were analyzed using data-independent acquisition (DIA), with a full MS scan resolution of 70,000, and DIA scan resolution of 22,500 with 10 Thompson isolation windows across a scan range of 145-1450 m/z.

Raw data files were analyzed using MaxQuant, against the Uniprot *C. difficile* CD196 sequence database. Variable modifications included methionine oxidation, and N-term acetylation, and the constant modification of cysteine by carbamidomethylation. The peptide and protein tolerances were both set to 1% FDR.

The resulting protein group file was further processed using Perseus (v2.1.5.0). LFQ Intensity values were log2-transformed, and filtering was performed to only include proteins that were identified with LFQ Intensity values in at least 2 out of 3 replicates in at least one experimental group. Missing LFQ intensity values in the filtered protein list were then imputed using the default settings. The resulting file was then exported to Excel, where coefficient of variation (CVs), ratios, and Welch’s t-test values were calculated.

### Western Blotting

Protein samples were separated on a 4-20% TGX gel (Bio-Rad) at 150 V. All samples were boiled at 95°C for 10 min before loading, except for samples from the formaldehyde crosslinking experiments, which were incubated at room temperature for 10 min before loading. Proteins were transferred onto nitrocellulose membranes using a Bio-Rad Trans-Blot Turbo with a 17-min transfer. Membranes were blocked with blocking buffer (Bio-Rad) for 30 min. Primary antibodies were incubated with the membrane overnight at 4°C. Polyclonal antibodies against FezA and FezB were generated in rabbits using the peptides “EQEDLSTSKVNVVQDTLK” and “NSKIENLVPEHTSREL”, respectively (LifeTein, LLC). Anti-FezA and anti-FezB antibodies were used at 1:5000 dilution, anti-HA antibody (Invitrogen) at a 1:10,000 dilution, and anti-FLAG antibody (Sigma) at a 1:5000 dilutions. Membranes were washed five times with TBST for 5 min each and then incubated with secondary antibodies for 1 h at room temperature. Anti-Mouse-HRP (Promega) and Anti-Rabbit-HRP (Promega) antibodies were used at 1:2500 dilutions. Membranes were washed five times in TBST for 5 minutes per wash, incubated with ECL Western Blotting Substrate (Promega) and then imaged with a Bio-Rad ChemiDoc imager. For total protein normalization, samples were run on a second gel and stained with SimplyBlue SafeStain (Thermo Fisher) or imaged with the Stain-Free setting on a Bio-rad Chemidoc imager. Western blots and gels were quantified using Image J.

### Split luciferase assay

The split luciferase assay was performed as described previously^22^. *C. difficile* strains were grown overnight in BHIS supplemented with 10 µg/ml thiamphenicol and then subcultured 1:50 into fresh BHIS with 10 µg/ml thiamphenicol. Cells were grown at 37°C until an OD600 of 0.3–0.4 was reached. A 1 mL aliquot was collected before induction to use as an uninduced control. Anhydrotetracycline (ATc) was then added to the remaining cultures at 200 ng/ml, and cultures were incubated for an additional 1 h. For luminescence measurements, 100 µl of cells was transferred to a white 96-well plate, followed by the addition of 20 µl of NanoGlow substrate (Promega). Luminescence was immediately measured for 0.1 s using a Biotek Synergy H1 plate reader (Agilent). In parallel, 200 µl of cells was also transferred to a clear 96-well plate for OD600 measurement. Luminescence was normalized to OD600 and reported as relative luminescence units (RLU) per OD₆₀₀.

### Confocal microscopy

*C. difficile* Δ*fur* Δ*fez* strains harboring p*fezX-fezA-Halo* or p*fezX-fezA-Halo-fezB-SNAP* were grown overnight in BHIS supplemented with 10 µg/ml thiamphenicol. Overnight cultures were then subcultured 1:50 into fresh BHIS with 10 µg/ml thiamphenicol and grown at 37°C for 6 h. For FezA-Halo labelling, 600 µl of cells were incubated with 10 µM Halo Tag Coumarin Ligand (Promega) at 37°C for 30 min. For FezB-SNAP labelling, 600 µl of cells were incubated with 500 nM SNAP-Cell 647-SiR (NEB) at 37°C for 30 min. After labelling, 500 µl of cells were transferred to a tube containing 100 µL of 16% paraformaldehyde (EMS) and 20 µL of 1 M KPO4 pH 7 buffer. Samples were removed from the anaerobic chamber and incubated in the dark at room temperature for 60 min. Cells were washed three times with PBS and then applied to coverslips. Coverslips were mounted onto slides using Prolong Diamond antifade mountant (Invitrogen). Confocal imaging was performed with a BC43 microscope (Andor, Yale West Campus Imaging Core) equipped with a 100x phase contrast objective and filters for blue (Ex. 405 nm; Em. 445 nm) and far-red (Ex. 638 nm; Em. 708 nm) imaging. Image analysis was performed using Image J.

### Growth Kinetics

For growth assays, *C. difficile* strains were grown overnight in BHIS at 37°C, then subcultured 1:50 into fresh BHIS and grown to mid-log phase at 37°C. Cultures were normalized to an OD600 of 0.1 in iron-free CDMM and diluted 1:100 into 200 µl of iron-free CDMM with or without EDDHA (Santa Cruz Biotechnology) or FeSO4 in 96-well plates. Plates were incubated anaerobically at 37°C in a Biotek plate reader (Agilent) with continuous shaking, and OD600 measurements were recorded every 15 min.

### qRT-PCR

*C. difficile* Δ*fur*, Δ*fur*Δ*fezB* and Δ*fur*Δ*fezA* strains were grown overnight anaerobically in BHIS medium at 37 °C, subcultured at a 1:50 ratio into fresh BHIS medium and grown to cell density (OD600) of 0.4–0.6. Aliquots of 2 ml of cell cultures were collected by centrifugation. Cells were lysed using lysing matrix B tubes and a FastPrep-24 bead beater. Total RNA was extracted using an RNeasy Mini Kit (Qiagen) following the manufacturer’s instructions. Each RNA sample was eluted with 60 μl of RNase-free water. All RNA samples were treated with Turbo-DNA free DNase (Ambion) and quantified using a NanoDrop spectrophotometer. For cDNA synthesis, 200 ng of total RNA from each sample was used using a high-capacity cDNA reverse transcription kit (Applied Biosystems). qPCR was then conducted using iQ SYBR green supermix (Bio-Rad) on a CFX96 qPCR cycler (Bio-Rad). The housekeeping gene *rpoB* was used as an internal control.

### Sample preparation for cryo-FIB and cryo-ET

*C. difficile* strains Δ*fur* Δ*fezB*, Δ*fur* Δ*fez,* Δ*fur* Δ*fez* complemented with p*fezX-fezAG14LG15L-fezB (Δfur Δfez pfez-GL)*, and Δ*fur* Δfez complemented with p*fezX-fezAΔ65-72-fezB* were grown overnight in BHIS, subcultured 1:50 into fresh BHIS, and then grown for 6 h. Cells were washed three times in 0.1 M HEPES pH 7.0 and resuspended in the same buffer to a final OD600 of 50. Aliquots of 5 μL were applied on freshly glow-discharged cryo-EM grids (Quantifoil), blotted with filter paper (Whatman) for 10 s, and plunged in a liquid ethane-propane mixture using a GP2 plunger (Leica). The GP2 environmental chamber was set to 25°C and 95% humidity.

### Lamella preparation by FIB milling

Vitreous lamellae (∼200 nm thick) were prepared from *C. difficile* cells using an Aquilos 2 cryo-FIB (Thermo Fisher Scientific) equipped with a rotatable cryo-stage maintained below −165 °C using liquid nitrogen. Vitrified samples were loaded onto a 35° pre-tilt TEM grid shuttle under liquid nitrogen and transferred under vacuum into a Quorum preparation chamber, which was maintained at −175 °C. Samples were then transferred into the cryo-FIB-SEM, sputter-coated with metallic platinum (30mA, 15 s), and then loaded into the FIB chamber via an airlock. Organometallic platinum was deposited using the gas injection system (GIS) for 15 s, followed by a 30 s low-magnification ion-beam exposure at 10 pA. Lamellae were then milled using consecutively lower ion beam currents (0.3 nA to 10 pA), with a starting stage tilt angle of 15° and a final polishing tilt angle of 12°. Expansion joints were milled in parallel with the initial rough milling step. The final polishing step was performed on all lamellae immediately before sample unloading. Additionally, the lamella width was reduced at each milling step to improve final lamella stability. Samples were then vacuum transferred into liquid nitrogen and stored under liquid nitrogen.

### Cryo-ET imaging

Vitreous lamellae were imaged at temperature below −180°C using a Glacios 200kV transmission electron microscope (Thermo Fisher Scientific, Yale CryoEM Resource) equipped with a field emission gun and K3 direct detection camera (Gatan). SerialEM software^47^ was used to acquire images at 36,000x magnification, corresponding to a physical pixel size of 1.1 Å. The defocus was set as 3 μm. Tilt series were acquired from −39° to +63° in increments of 3° using the dose-symmetric scheme implemented in the FastTomo script^48^. The total electron dose of approximately 84e^-^/Å^2^ was distributed across the tilt series. Images were acquired in dose-fraction mode using SerialEM.

### Cryo-ET data processing and reconstruction

MotionCor2^49^ was used to correct image drifting induced by the electron beam during image recording. IMOD software was used to create image stacks and then track with fiducial beads to align all images in each tilt series^50,51^. Gctf^55^ was used to estimate defocus for all aligned images, and contrast transfer function (CTF) was corrected using the ctfphaseflip function in IMOD^61^. To reconstruct 8x binned tomograms, 8x binning of images in the tilt series were created using the binvol function in IMOD. Tomo3D^52^ was then used to reconstruct tomograms. A total of 90 tomograms of Δ*fur* Δ*fezB* cells, 30 tomograms of Δ*fur* Δ*fez* p*fez-*Δ65-72 cells, 23 tomograms of Δ*fur* Δ*fez* cells, and 68 tomograms of Δ*fur* Δ*fez* p*fez*-GL cells were collected. Tomograms were denoised using a Noise2Noise workflow based on IsoNet2^53^, using paired reconstructions generated from even and odd movie frames. A separated model was trained for each tomogram using subvolumes sampled throughout the volume and applied to generate 8x-binned denoised tomograms. Initial membrane candidates were generated using MemBrain-seg^54^. These candidates were manually corrected and classified using Dragonfly (version 2025.1, Comet Technologies Canada Inc.) to produce separate segmentations of the S-layer, peptidoglycan, cell membrane, and ferrosome membranes. Iron granules were segmented separately using intensity-based candidate masks followed by manual refinement. Vesicle diameters of Δ*fur ΔfezB* and *fur::CT* cells were measured manually in IMOD (3dmod) as the maximum outer diameter of the largest cross-sectional profile observed across consecutive tomographic slices. Measurements were converted to nanometers using the voxel size of the corresponding tomograms. A total of 106 vesicles were measured for each strain.

## Supplementary Information

**Supplementary Video 1**. Reconstructed tomogram of a Δ*fur* Δ*fezB* cell showing intracellular membrane vesicles (Fig. 3C). Scale bar, 50 nm.

**Supplementary Video 2**. Additional reconstructed tomograms of Δ*fur* Δ*fezB* cells showing intracellular membrane vesicles (not included in the figure). Scale bar, 50 nm.

**Supplementary Video 3**. Reconstructed tomogram of a Δ *fur* Δ*fez* cell (Fig. S4C-D). Ferrosome vesicles were not detected. Scale bar, 50 nm.

**Supplementary Video 4.** Additional reconstructed tomograms of Δ*fur* Δ*fez* cells (not included in figure) Intracellular vesicles were not detected. Scale bar, 50 nm.

**Supplementary Video 5**. Reconstructed tomograms of membrane structures in Δ*fur* Δ*fez* p*fez*-GL cells (Fig. 4E-F). Scale bar, 50 nm.

**Supplementary Video 6**. Additional reconstructed tomograms of membrane structures in Δ*fur* Δ*fez* p*fez*-GL cells (not included in figure). Scale bar, 50 nm.

**Supplementary Video 7**. Reconstructed tomogram of a Δ*fur* Δ*fez* p*fez*-Δ65–72 cell (Fig. 5D), showing elongated, open tubular membrane structures rather than discrete, closed ferrosome vesicles. Scale bar, 50 nm.

**Supplementary Video 8.** Additional reconstructed tomograms of Δ*fur* Δ*fez* p*fez*-Δ65–72 cells (not included in figure), showing elongated, open tubular membrane structures rather than discrete, closed ferrosome vesicles. Scale bar, 50 nm.

**Table S1. Comparative proteomic analysis of isolated ferrosomes before and after protease K treatment.**

**Table S2. FezA peptides identified by proteomic analysis of isolated ferrosome samples before and after proteinase K treatment.**

**Table S3. FezB peptides identified by proteomic analysis of isolated ferrosome samples before and after proteinase K treatment.**

**Table S4.**
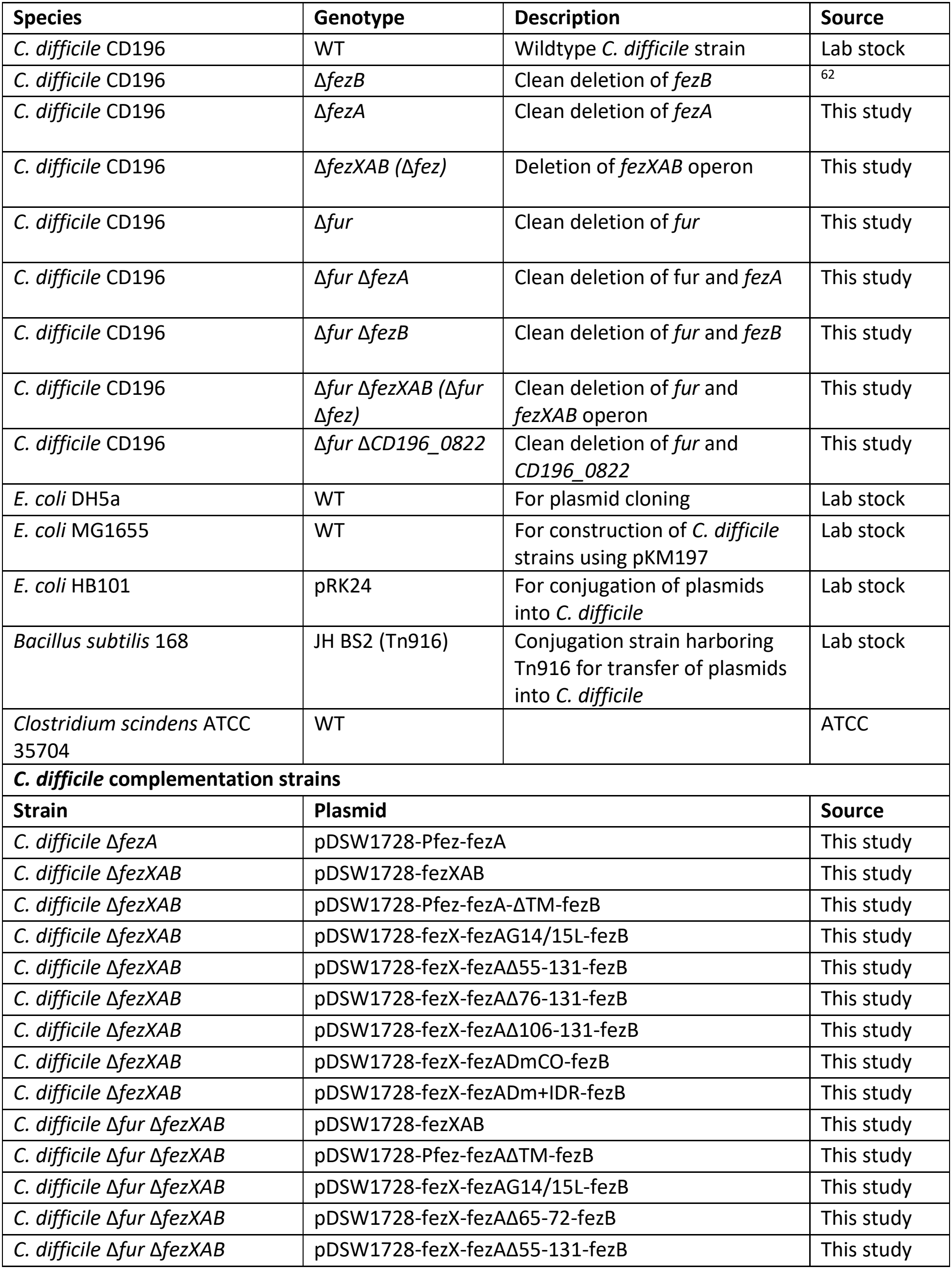
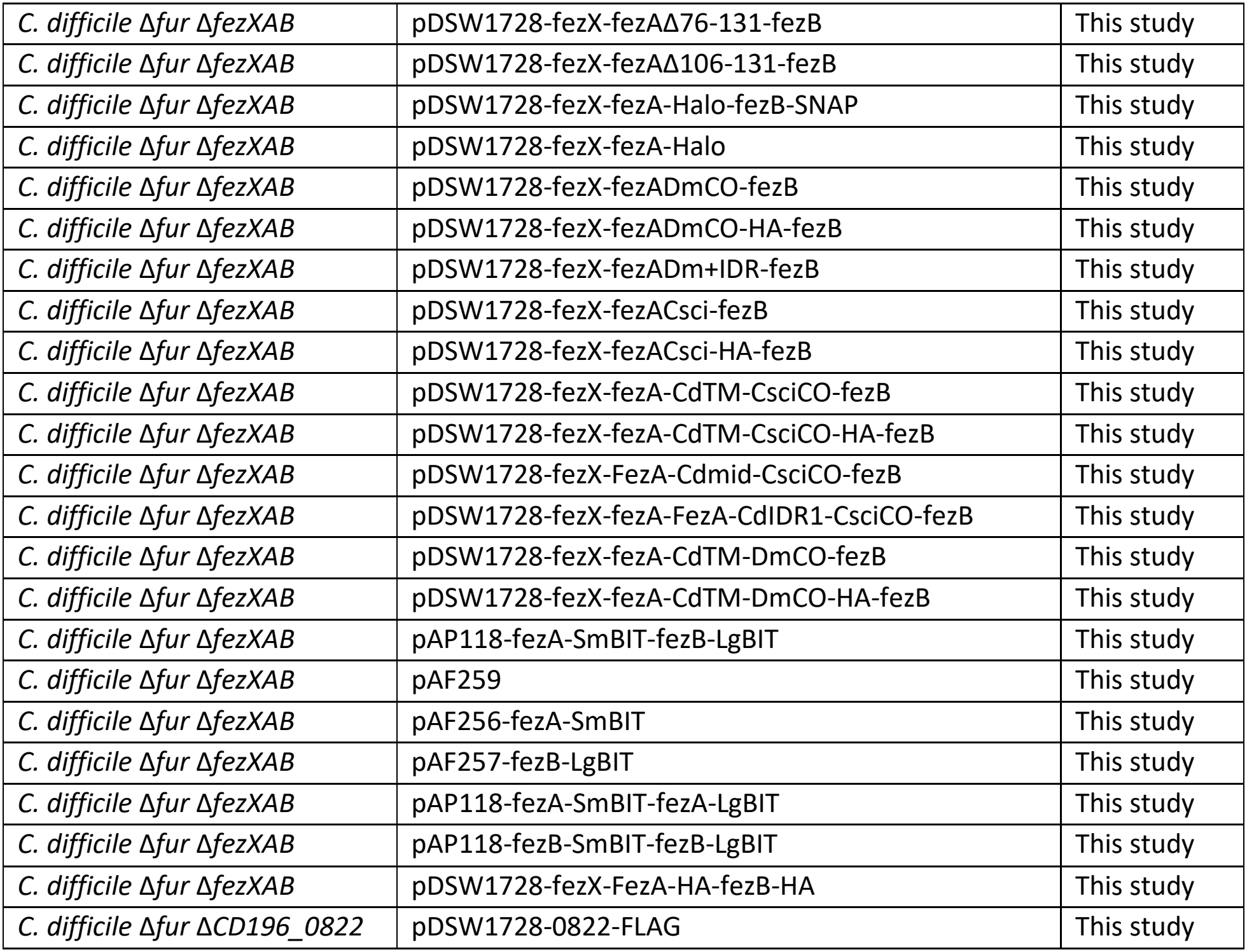
Strains used in this study.

**Table S5.** Plasmids used in this study.

| **Name** | **Description** | **Reference** |
|---|---|---|
| pKM197 | Addgene plasmid #132665 | <sup>63</sup> |
| pKM197-fezA-fezAg2 | Used to delete *fezA* from *C. difficile* | This study |
| pKM197-fezAB-fezAg2 | Used to deleted *fezA* and *fezB* from *C. difficile* | This study |
| pKM187e-fezXAB-fezXg3 | Used to delete *fezX* from Δ*fezA* Δ*fezB* to construct Δ *fezXAB* mutant in *C. difficile* | This study |
| pKM197e | pKM197 plasmid modified to allow for conjugation through *E. coli* and a repaired *xylR* gene | This study |
| pKM197e-fur-furg2 | Used to delete *fur* from *C. difficile* | This study |
| pCM111 | Encodes WT *xylR* and *cas9* | <sup>46</sup> |
| pUC-GW-AMP-fur-homlogy | Encodes *fur* upstream and downstream homology regions | This study |
| pFT58 | Encodes SNAP-tag codon optimized for *C. difficile* | <sup>43</sup> |
| pDSW1728 | Addgene plasmid #120812. Complementation plasmid | <sup>44</sup> |
| pAF259 | Addgene plasmid #105494. Positive control plasmid for split luciferase assay | <sup>22</sup> |
| pAP118 | Addgene plasmid #105495. Plasmid for split luciferase assay | <sup>22</sup> |
| pAF257 | Addgene plasmid #105497. Control plasmid for split luciferase assay. | <sup>22</sup> |
| pAF256 | Addgene plasmid #105496. Control plasmid for split luciferase assay | <sup>22</sup> |
| pMSR0 | Addgene plasmid #161984. Encodes oriT TraJ | <sup>45</sup> |
| pDSW1728-fezXAB | For expression of entire *fez* operon in *C. difficile*, under the control of the native promoter | This study |
| pDSW1728-fezXABv2 | pDSW1728-fezXAB modified to include restriction sites between *fezX*, *fezA*, and *fezB* to increase ease of cloning | This study |
| pDSW1728-Pfez-fezA | For expression of *fezA* in *C. difficile*, under the control of its native promoter | This study |
| pDSW1728-Pfez-fezAΔTM-fezB | For expression of *fez* operon with *fezAΔTM* (FezA Δ2-26) in *C. difficile* | This study |
| pDSW1728-fezX-fezAG14/15L-fezB | For expression of *fez* operon with *fezA G14LG15L*. | This study |
| pDSW1728-fezX-fezAΔ65-72-fezB | For expression of *fez* operon with *fezA Δ65-72* | This study |
| pDSW1728-fezX-fezAΔ55-131-fezB | For expression of *fez* operon with *fezA Δ55-131* | This study |
| pDSW1728-fezX-fezAΔ55-131-HA-fezB | For expression of *fez* operon with HA-tagged *fezA Δ55-131* | This study |
| pDSW1728-fezX-fezAΔ76-131-fezB | For expression of *fez* operon with *fezA Δ76-131* | This study |
| pDSW1728-fezX-fezAΔ76-131-HA-fezB | For expression of *fez* operon with HA-tagged *fezA Δ76-131* | This study |
| pDSW1728-fezX-fezAΔ106-131-fezB | For expression of *fez* operon with *fezA Δ106-131* | This study |
| pDSW1728-fezX-fezA-Halo-fezB-SNAP | For expression of *fez* operon with *fezA-HaloCd* and *fezB-SNAPCd* | This study |
| pDSW1728-fezX-fezA-Halo | For expression of *fezA-HaloCd* | This study |
| pDSW1728-fezX-fezADmCO-fezB | For expression of *fez* operon with *fezA<sub>Dm</sub>* | This study |
| pDSW1728-fezX-fezADmCO-HA-fezB | For expression of *fez* operon with C-terminally HA-tagged *fezA<sub>Dm</sub>* | This study |
| pDSW1728-fezX-fezADm+IDR-fezB | For expression of *fez* operon with *fezA<sub>Dm+IDR</sub>* (FezA<sub>Dm</sub> fused with residues 86-131 from FezA) | This study |
| pDSW1728-fezX-fezACsci-fezB | For expression of *fez* operon with *fezA<sub>Cs</sub>* | This study |
| pDSW1728-fezX-fezACsci-HA-fezB | For expression of *fez* operon with C-terminally HA-tagged *fezA<sub>Cs</sub>* | This study |
| pDSW1728-fezX-fezA-CdTM-CsciCO-fezB | For expression of *fez* operon with *fezA<sub>Cs</sub>* with residues 1-29 replaced with residues 1-28 of FezA<sub>Cd</sub> | This study |
| pDSW1728-fezX-fezA-CdTM-CsciCO-HA-fezB | For expression of *fez* operon with *fezA<sub>Cs</sub>* with residues 1-29 replaced with residues 1-28 of FezA<sub>Cd</sub> with a C-terminal HA tag | This study |
| pDSW1728-fezX-FezA-Cdmid-CsciCO-fezB | For expression of *fez* operon with *fezA<sub>Cs</sub>* with resides 30-55 replaced with residues 29-54 of FezA<sub>Cd</sub> | This study |
| pDSW1728-fezX-fezA-FezA-CdIDR1-CsciCO-fezB | For expression of *fez* operon with *fezA<sub>Cs</sub>* with resides 56-102 replaced with residues 55-75 of FezA<sub>Cd</sub> | This study |
| pDSW1728-fezX-fezA-CdTM-DmCO-fezB | For expression of *fez* operon with *fezA<sub>Dm</sub>* with residues 1-26 replaced with residues from 1-28 *fezA<sub>Cd</sub>* | This study |
| pDSW1728-fezX-fezA-CdTM-DmCO-HA-fezB | For expression of *fez* operon with *fezA<sub>Dm</sub>* with residues 1-26 replaced with residues from 1-28 *fezA<sub>Cd</sub>* with a C-terminal HA-tag | This study |
| pAP118-fezA-SmBIT-fezB-LgBIT | For split luciferase assay testing the interaction of FezA and FezB in *C. difficile* | This study |
| pAF256-fezA-SmBIT | Control plasmid for split luciferase assay with FezA fused to SmBIT and untagged LgBIT | This study |
| pAF257-fezB-LgBIT | Control plasmid for split luciferase assay with FezB fused to LgBIT and SmBIT untagged. | This study |
| pAP118-fezA-SmBIT-fezA-LgBIT | For split luciferase assay testing the interaction of FezA with FezA in *C. difficile* | This study |
| pAP118-fezB-SmBIT-fezB-LgBIT | For split luciferase assay testing the interaction of FezB with FezB in *C. difficile* | This study |
| pDSW1728-fezX-FezA-HA-fezB-HA | For expression of *fez* operon with C-terminally HA-tagged FezA and FezB | This study |
| pDSW1728-0822-FLAG | For expression of FLAG-tagged CD196_0822 | This study |

**Table S6.**
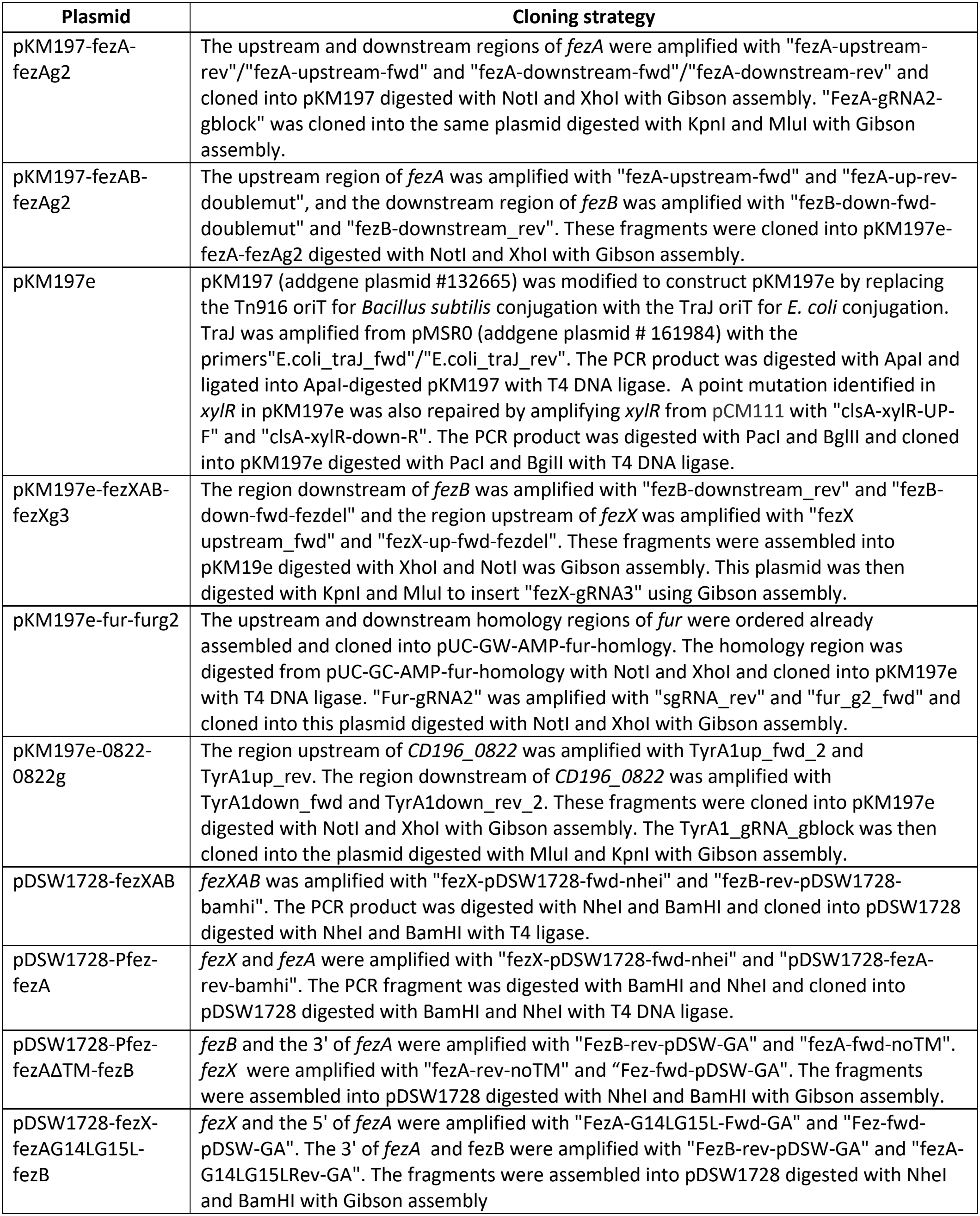
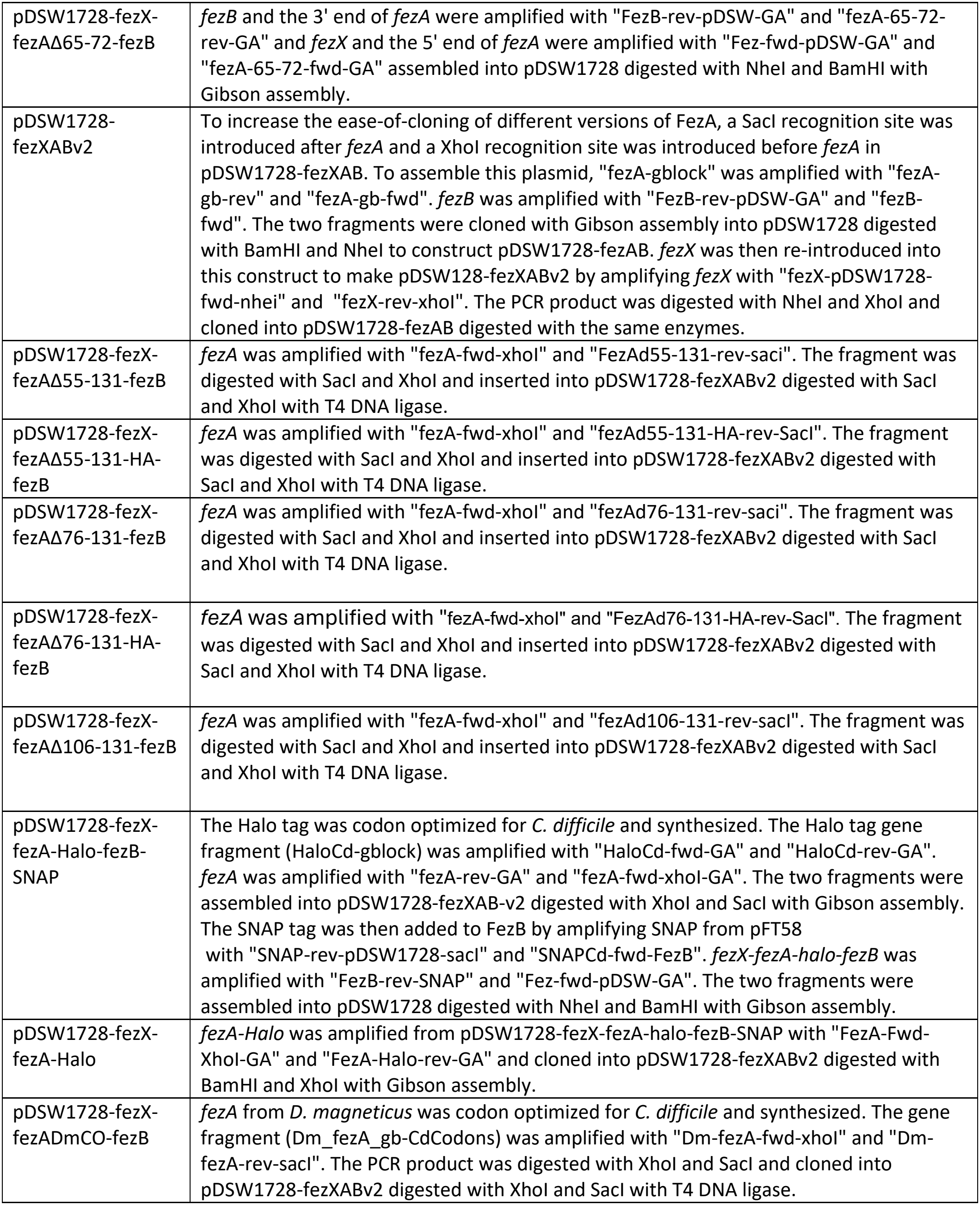
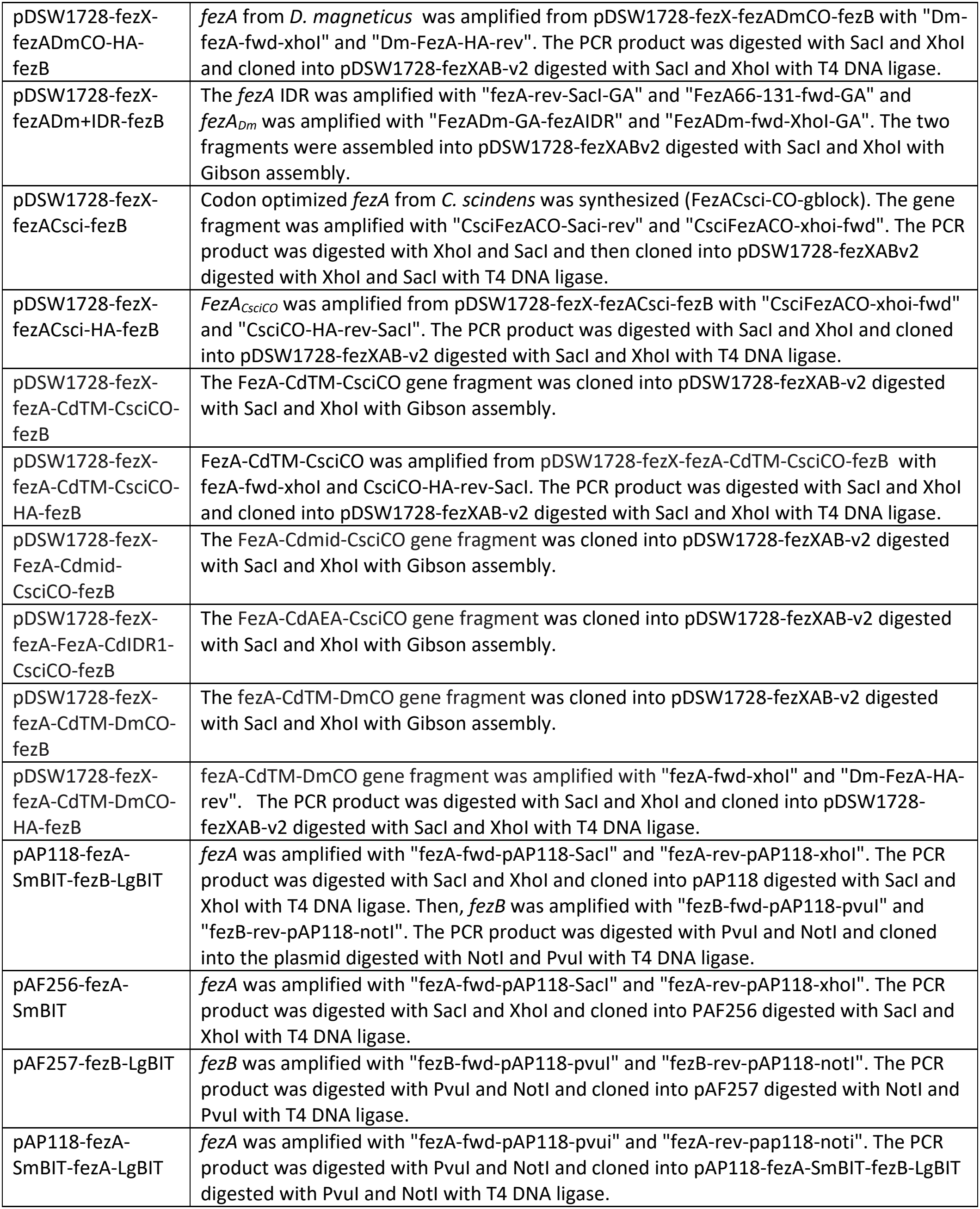
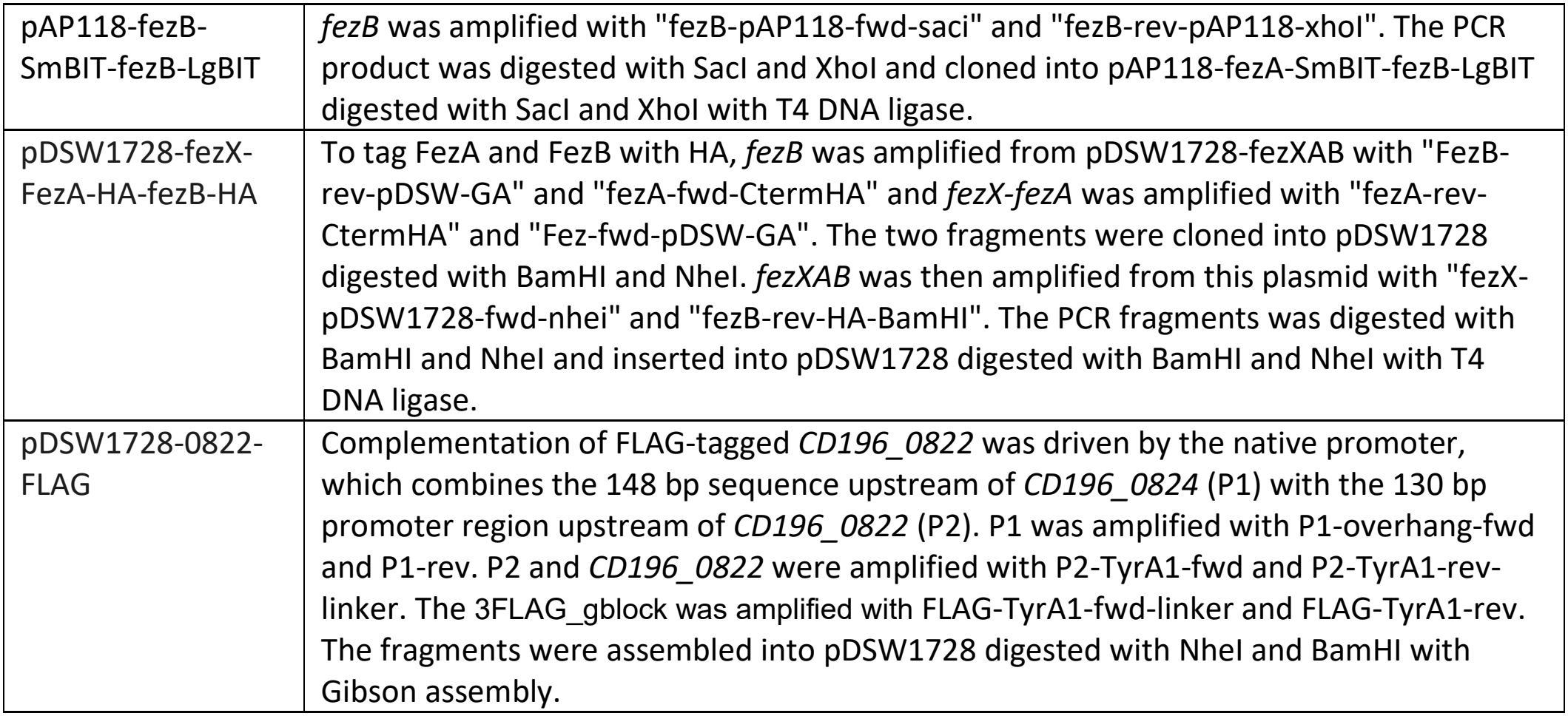
Detailed plasmid construction strategy.

**Table S7.**
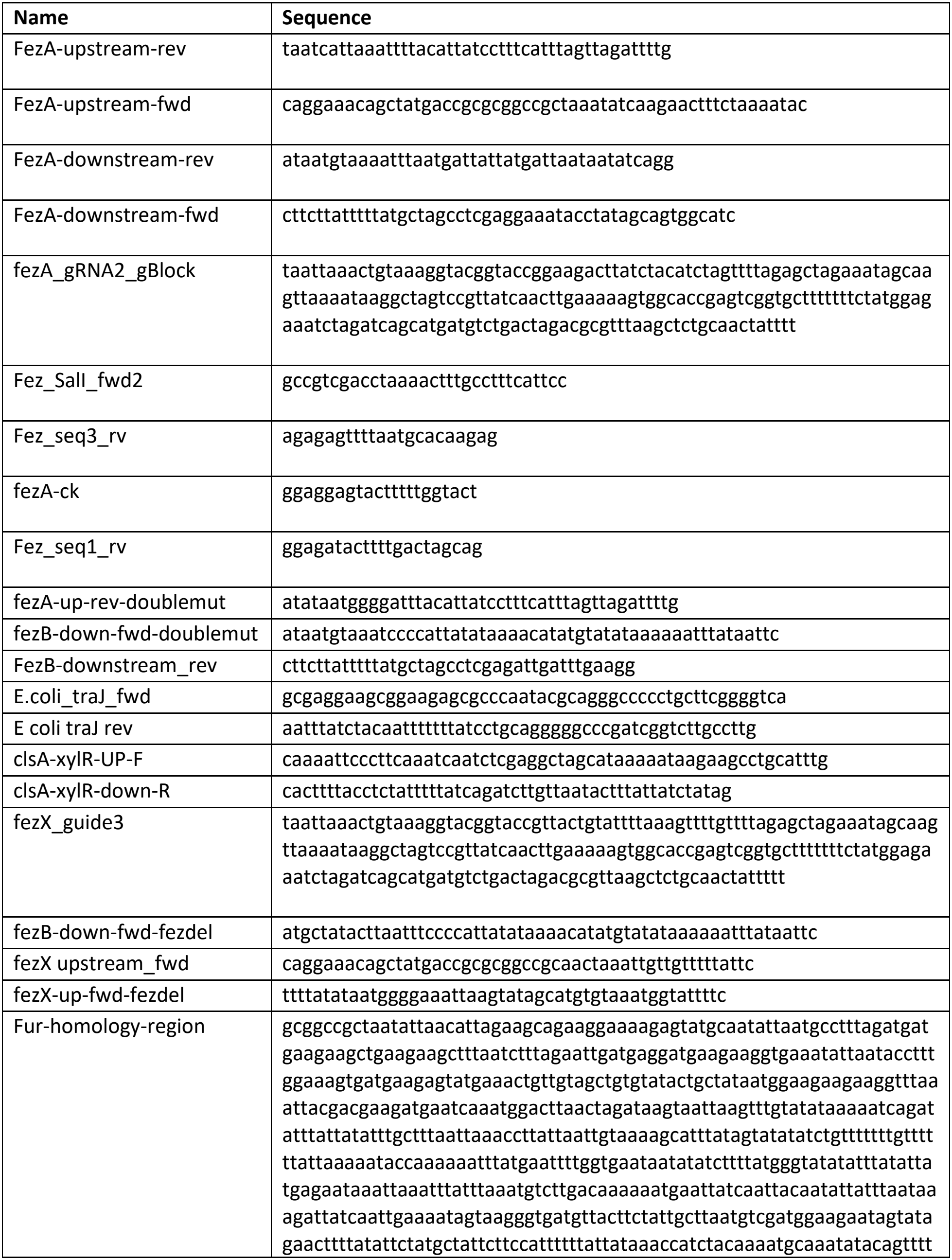
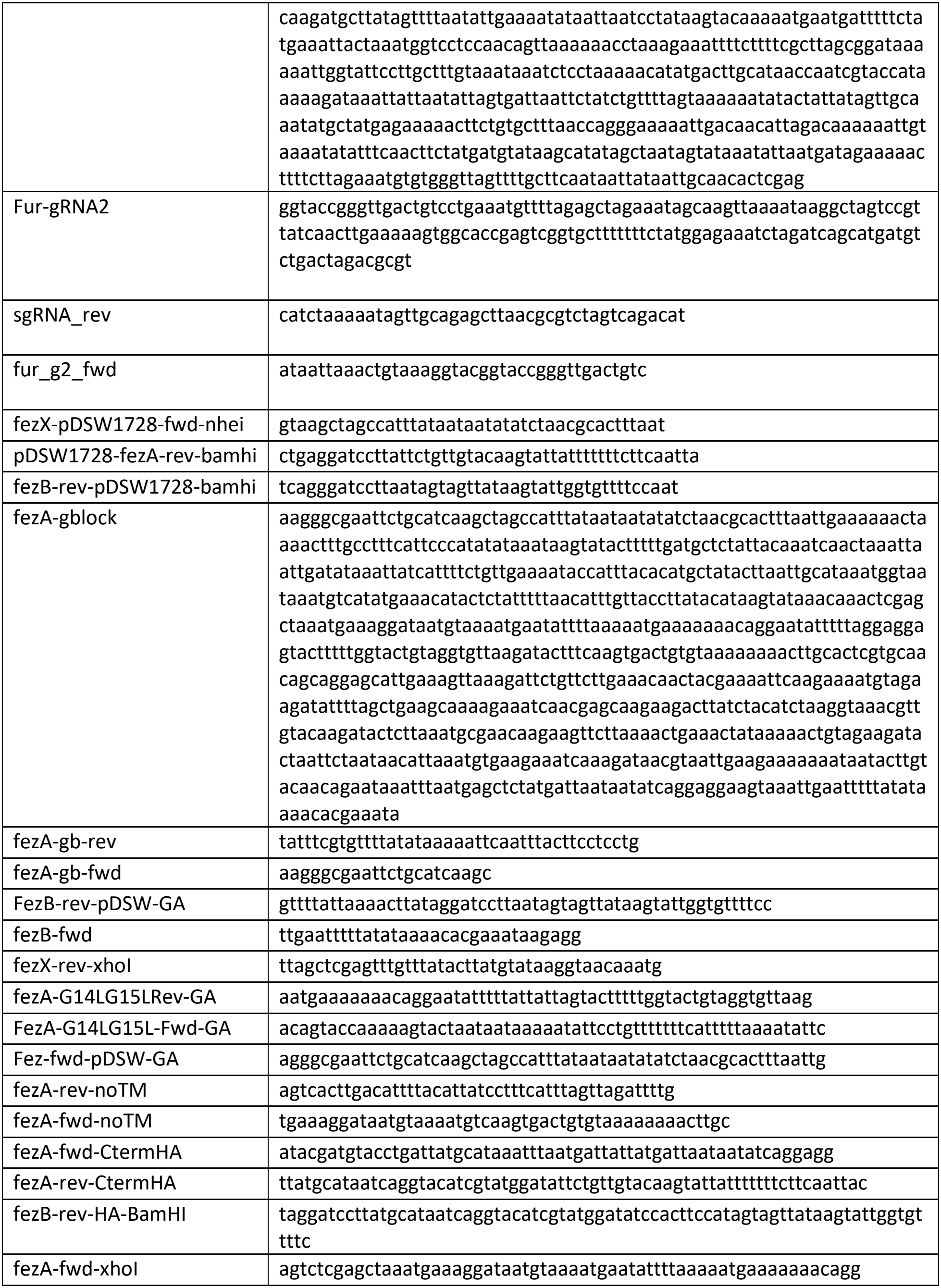
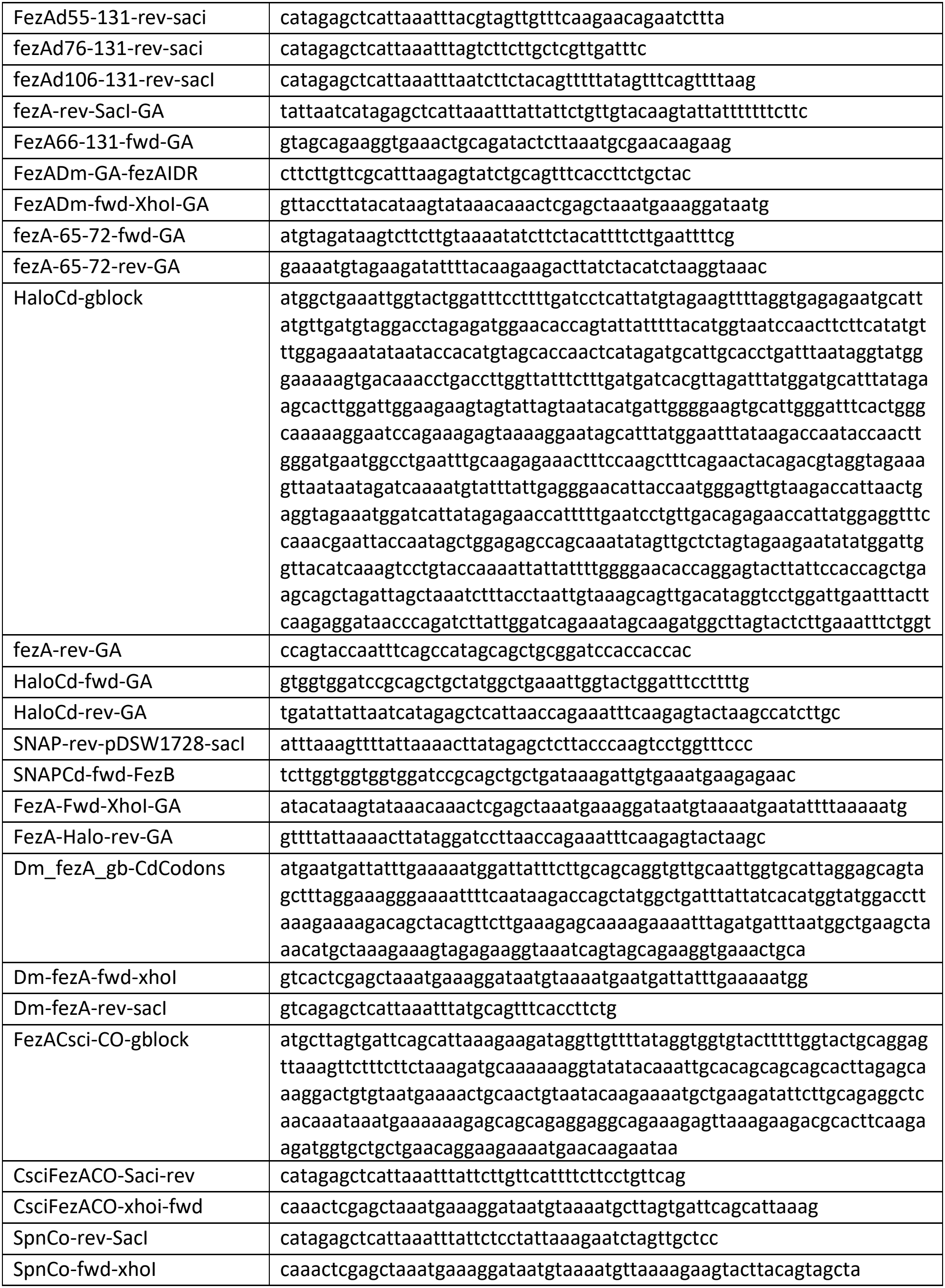
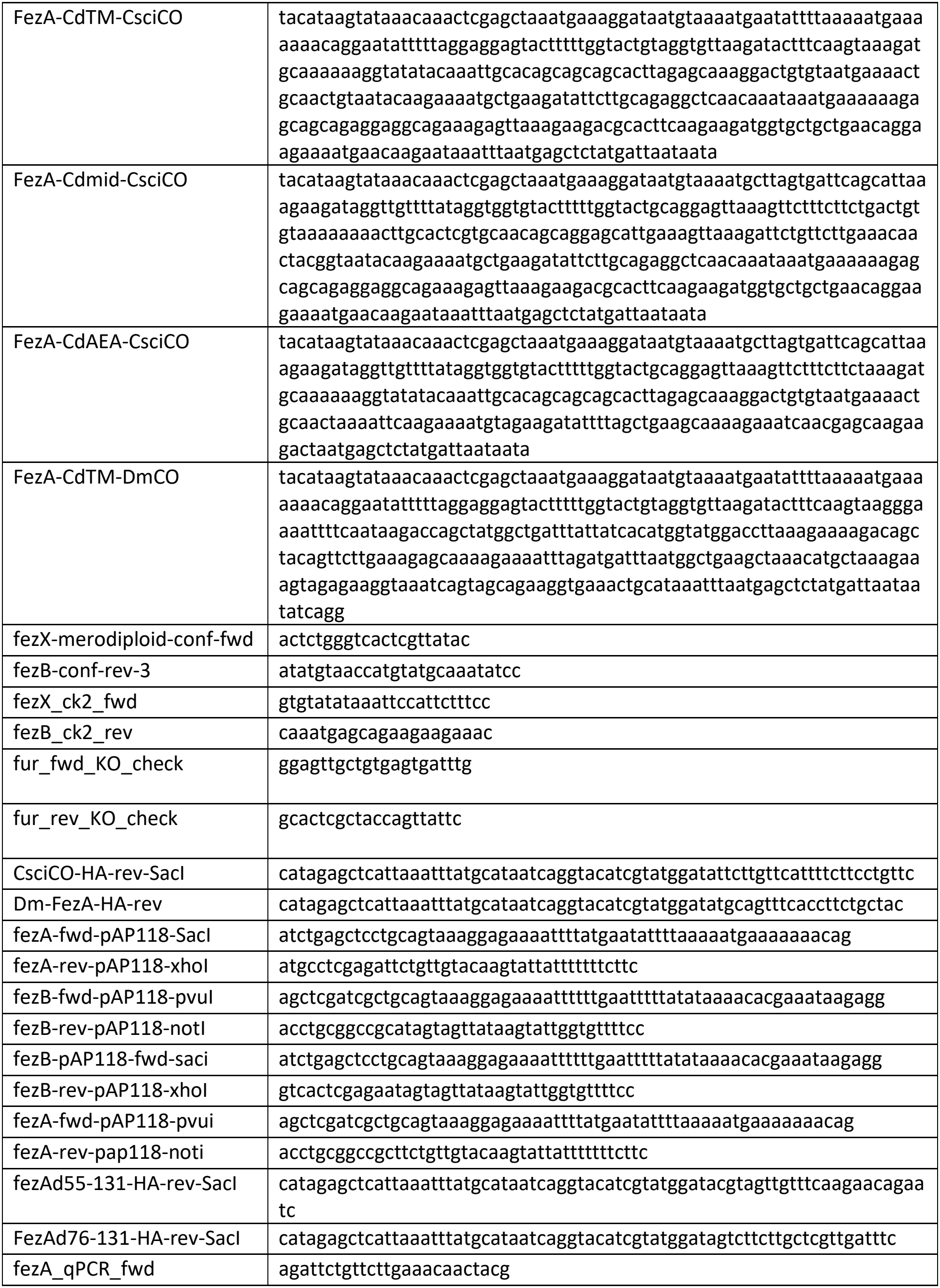
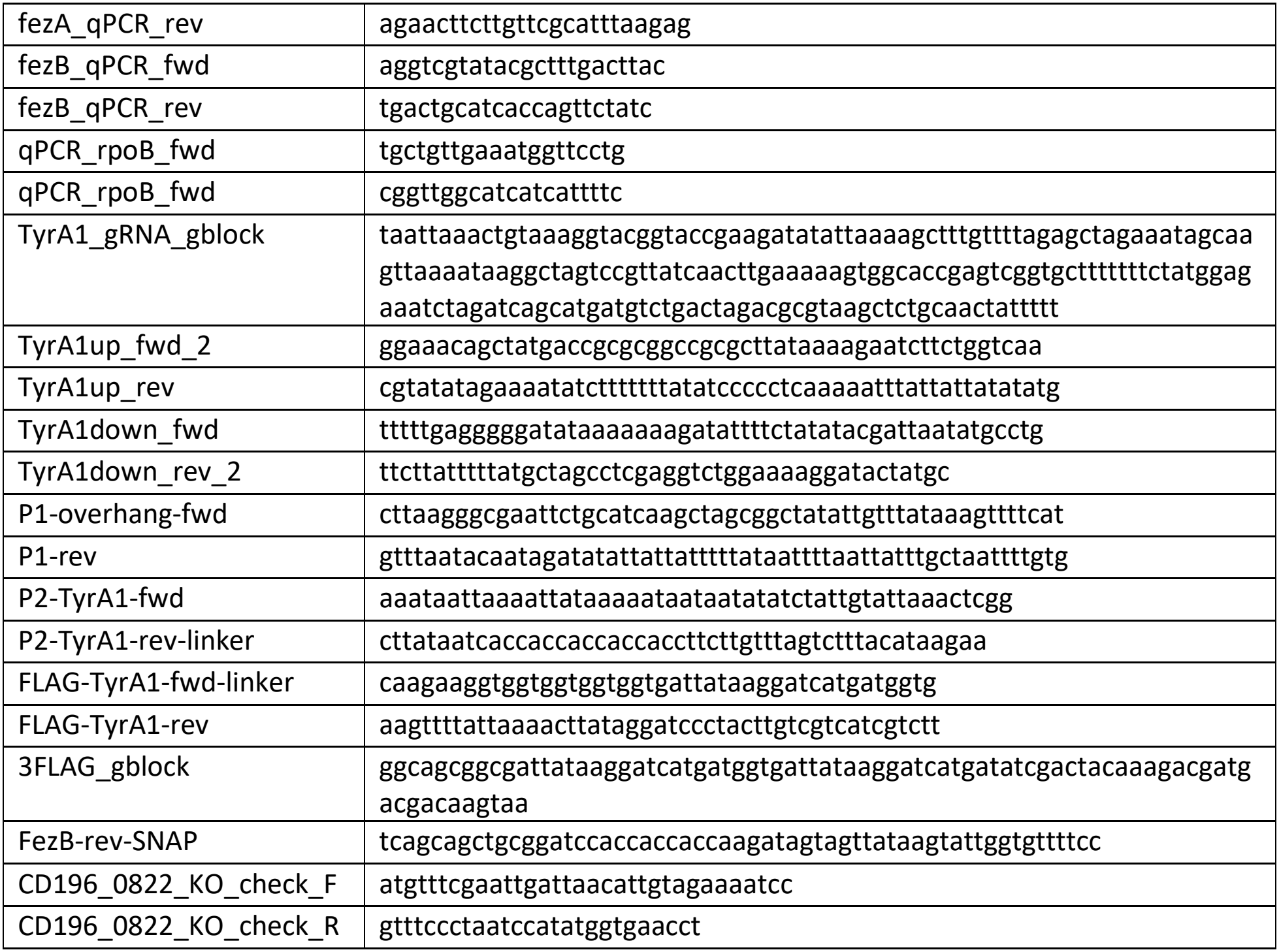
Oligonucleotides and gene fragments used in this study.

**Fig. S1.**
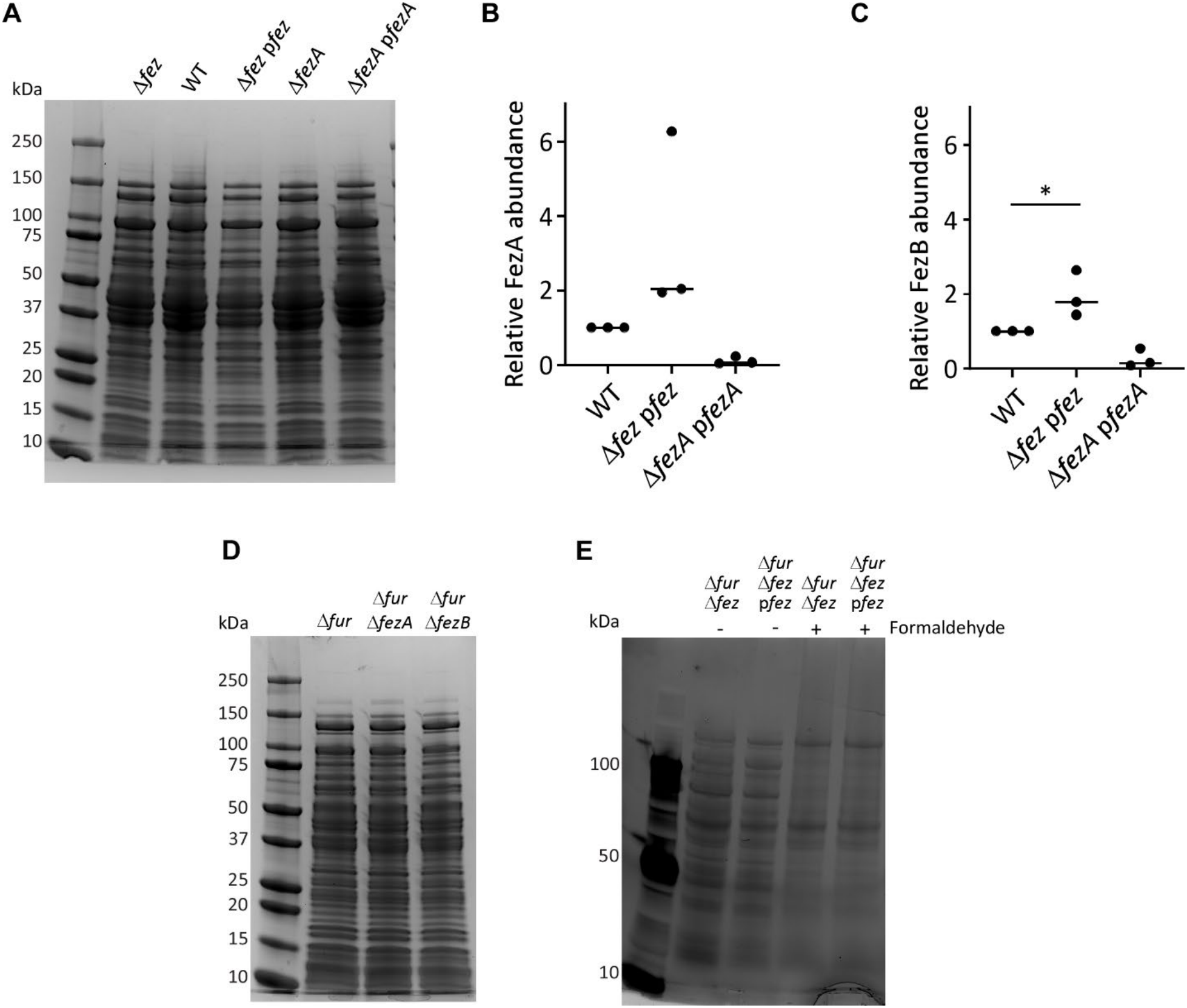
Protein abundance of FezA and FezB in the complementation strains. (**A**) Coomassie-stained SDS-PAGE gel showing total protein profiles of the samples used in Figure 1G. (**B**-**C**) Densitometric quantification of FezA (**B**) and FezB (**C**) abundance in WT and the two complementation strains, Δ*fez* p*fez* and Δ*fezA* p*fezA*, determined by western blot in Fig. 1G. Both FezA and FezB abundance were reduced in the Δ*fezA* p*fezA* strain compared with WT, whereas their abundance was increased in the operon complementation strain Δ*fez* p*fez*. Protein abundance was normalized to the total protein content of each sample and expressed relative to WT. Each point represents an independent biological replicate. Statistical significance was determined by one-way ANOVA followed by Dunnett’s multiple comparison test. *P < 0.05. All other comparisons were not significant. **(D)** Coomassie-stained SDS-PAGE gel showing total protein profiles of the samples used in Figure 1J. **(E)** Stain-free gel image showing protein profiles of the samples used in Figures 1L.

**Fig. S2.**
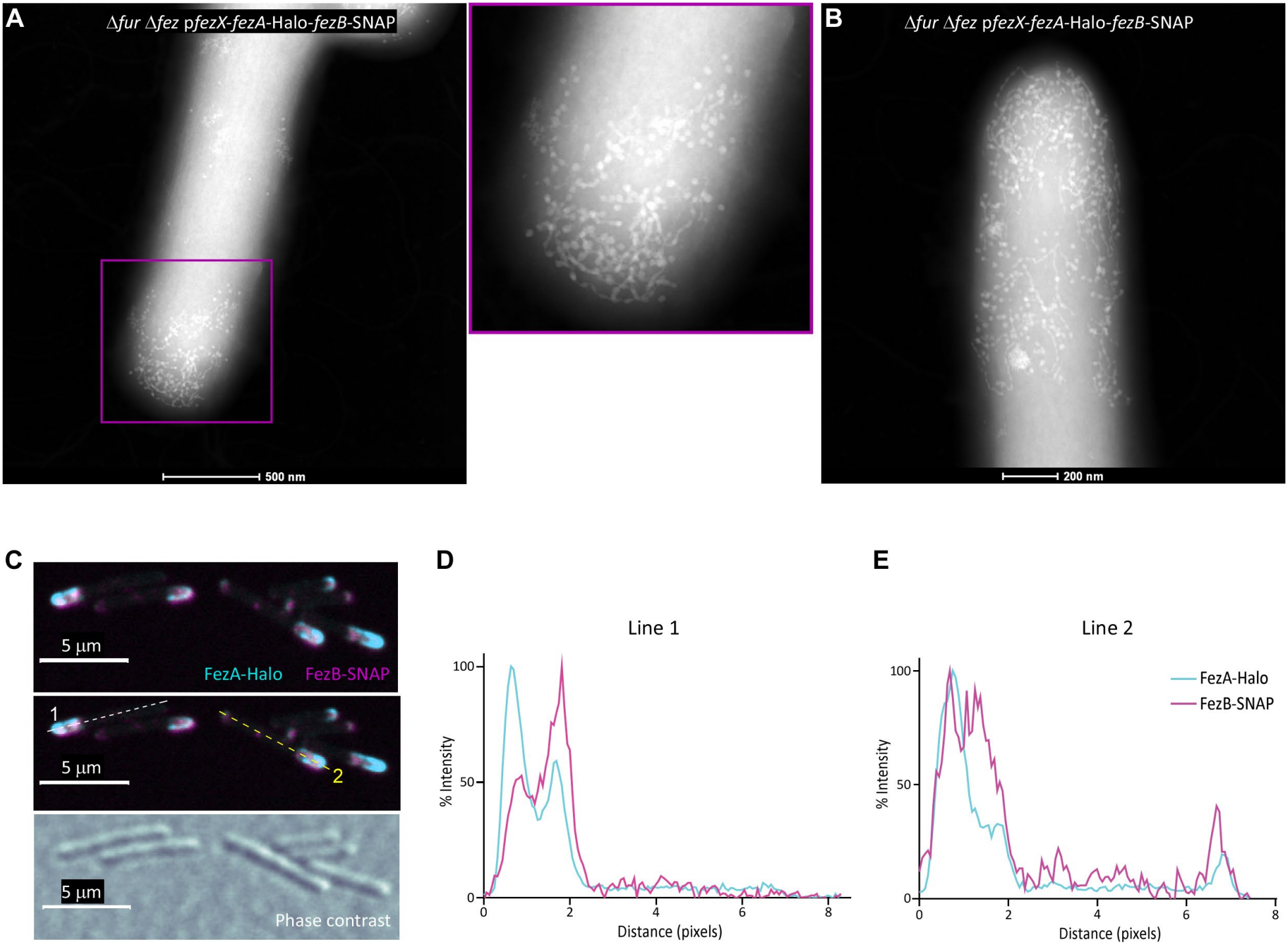
The dual-tagged FezA and FezB construct retains ferrosome-forming activity but alters ferrosome morphology. (**A**-**B**) Representative scanning transmission electron microscopy (STEM) images of Δ*fur* Δ*fez* cells expressing the dual-tagged construct p*fezX*-*fezA*-Halo-*fezB*-SNAP. The dual-tagged proteins retain ferrosome-forming activity, although the resulting ferrosomes exhibit an altered morphology, appearing as chains of interconnected ferrosomes rather than discrete individual ferrosomes. The magenta box in (**A**) indicates the region shown at higher magnification in the inset. Scale bars, 500 nm (**A**) and 200 nm (**B**). **(C-E)** Representative confocal microscopy images showing localization of FezA-Halo (cyan) and FezB-SNAP (magenta) in *C. difficile* Δ*fur* Δ*fez* cells expressing the dual-tagged construct p*fezX*-*fezA*-Halo-*fezB*-SNAP. Scale bars, 5 μm. The colocalization of FezA (blue) and FezB (magenta) fluorescence intensity signals are shown along overlay lines 1 **(D)** 2 **(E)**.

**Fig. S3.**
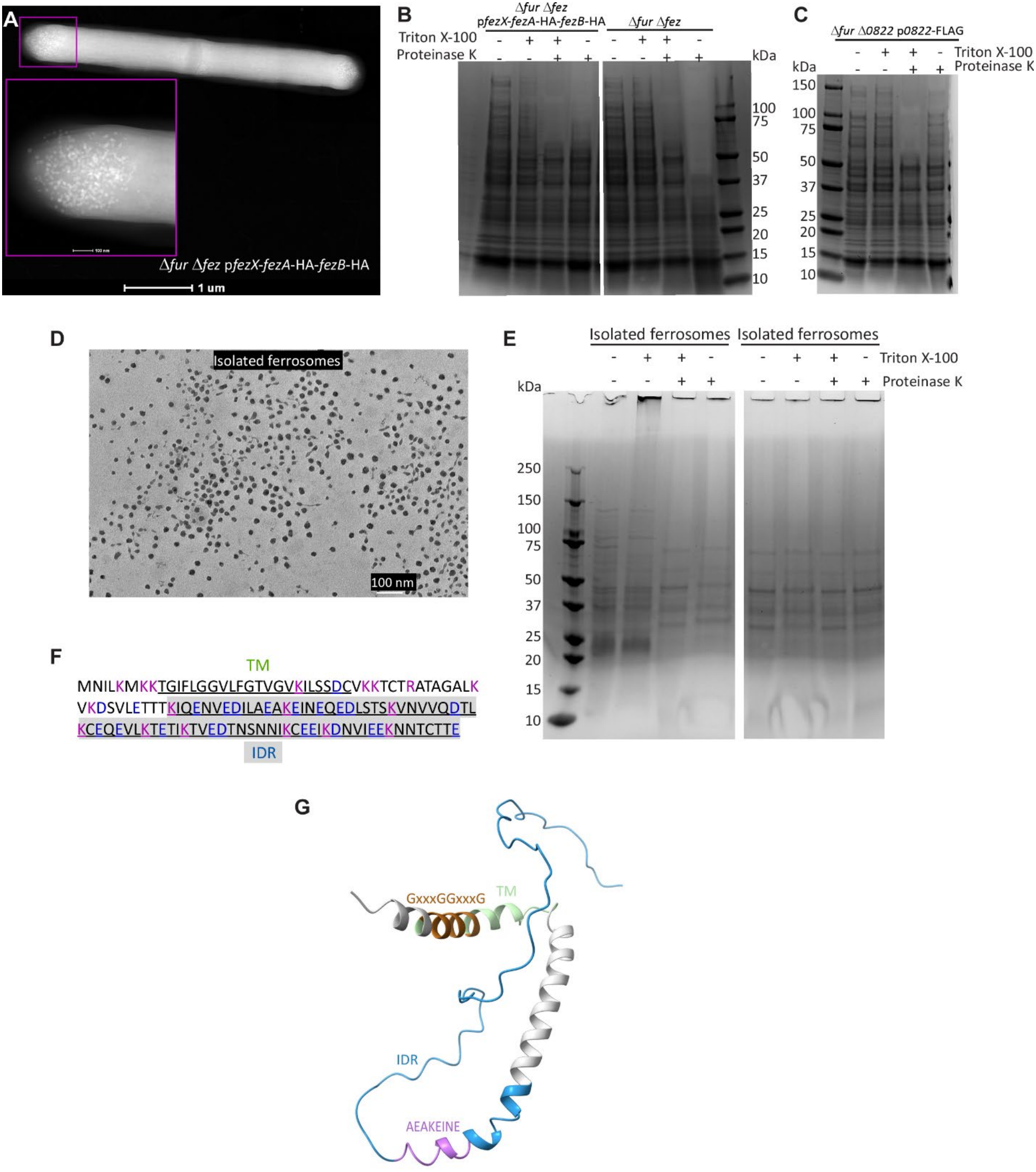
Proteinase K protection assays and prediction of intrinsically disordered regions (IDRs) in FezA. **(A)** Representative scanning transmission electron microscopy (STEM) image of Δ*fur* Δ*fez* carrying p*fezX-fezA-HA-fezB-HA*. The magenta box indicates the region shown at higher magnification in the inset. Scale bars, 1 µm (main image) and 100 nm (inset). **(B-C)** Coomassie-stained SDS-PAGE gels of samples corresponding to the proteinase K protection assays shown in Fig. 2A–C. **(D)** Representative TEM image of isolated ferrosomes. Scale bar, 100 nm. **(E)** Coomassie-stained SDS-PAGE gel of samples corresponding to the proteinase K protection assay shown in Fig. 2D. (**F**) FezA amino acid sequence annotated with predicted transmembrane region (TM), negatively charged residues (blue), positively charged residues (magenta), and predicted intrinsically disordered region (IDR, shaded in gray). (**G**) AlphaFold 2-predicted structure of FezA. The TM domain (residues 9-30) is shown in light green, with the GxxxGGxxxG motif highlighted in brown. The IDR (residues 55-131) is shown in blue, with the AEAKEINE sequence highlighted in purple. The remaining residues are shown in gray.

**Fig. S4.**
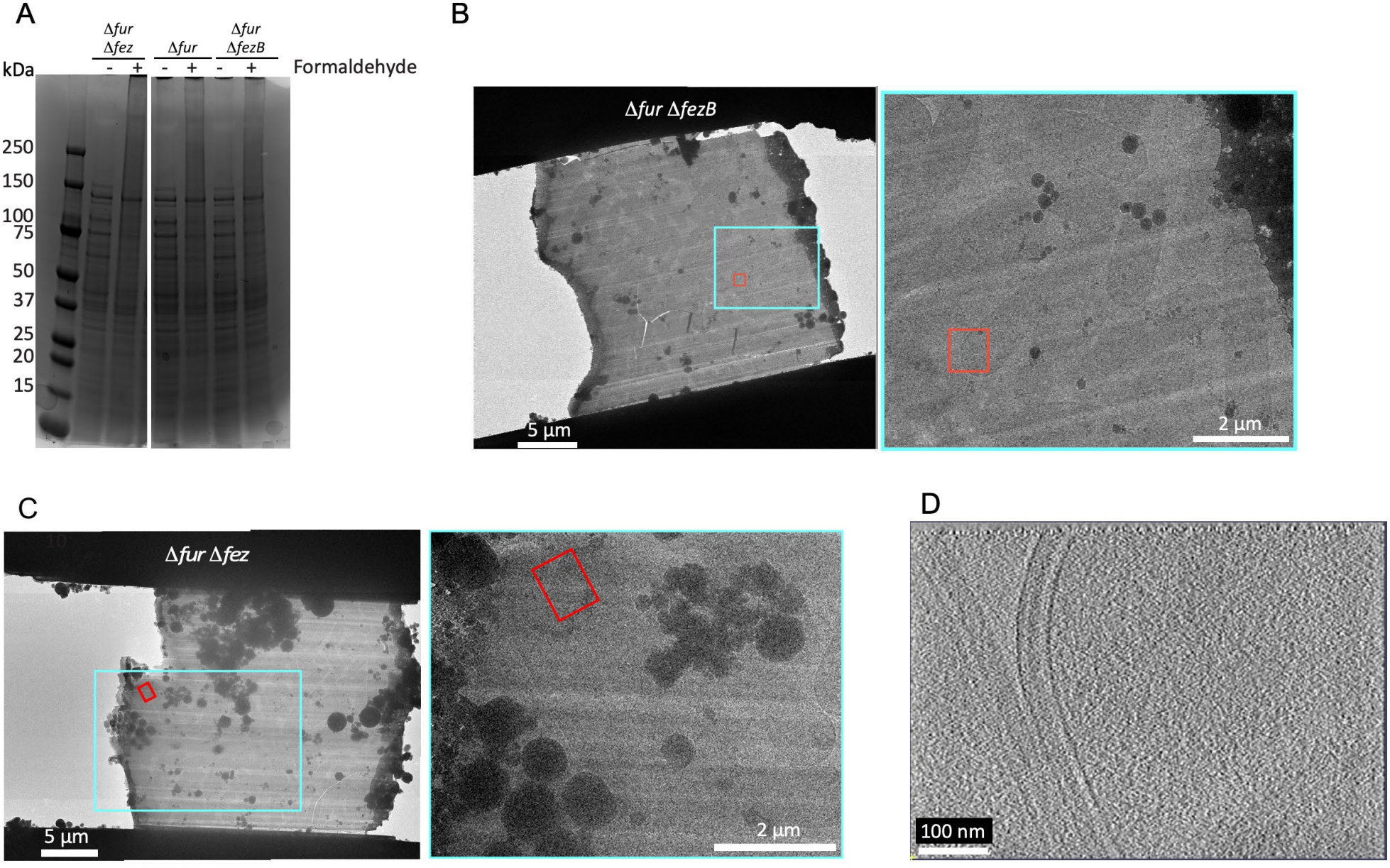
Cryo-ET analysis of vitrified *C. difficile* cells. **(A)** Coomassie-stained SDS-PAGE gel of samples from Δ*fur*, Δ*fur* Δ*fezA*, and Δ*fur* Δ*fezB* strains, corresponding to Figure 3A. **(B, C)** Low-magnification cryo-EM images of FIB-milled lamellae containing Δ*fur* Δ*fezB* **(B)** and Δ*fur* Δ*fez* **(C)** cells. Images on the right show higher-magnification views of the regions indicated by cyan boxes in the corresponding images on the left. The red box in (**B**) indicates the region shown in the cryo-ET image in Figure 3C and Supplemental Video S1. The red box in (**C**) indicates the region shown in the cryo-ET image in Figure S4D and Supplemental Video S3. **(D)** Representative cryo-ET image of the region indicated by the red box in **(C)**, showing the absence of detectable intracellular membrane vesicles in the imaged Δ*fur* Δ*fez* strain. Scale bars are indicated in the images.

**Fig. S5.**
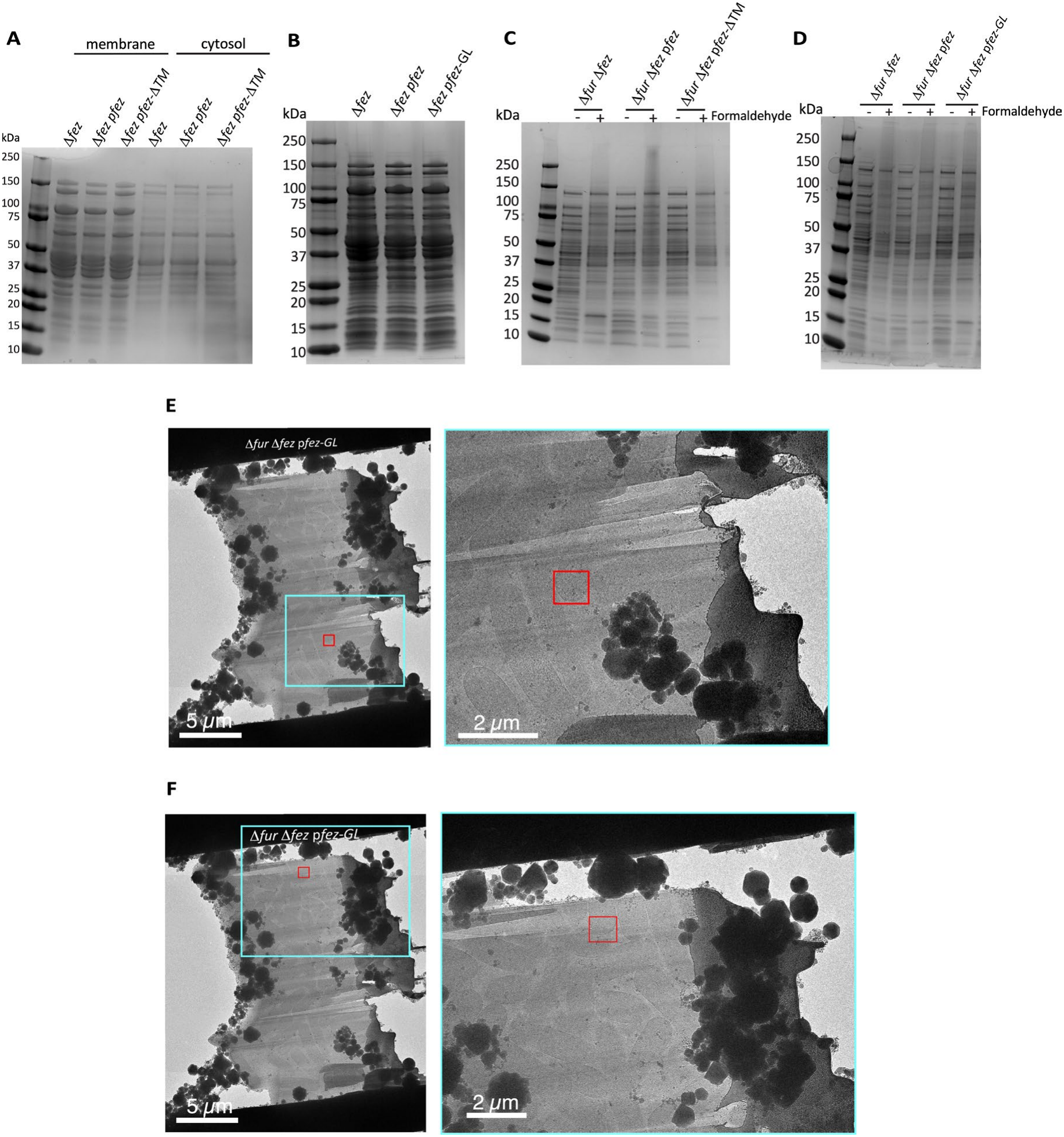
Cryo-ET analyses of the Δ*fur* Δ*fez* p*fez-GL* mutant. **(A)** Coomassie-stained SDS-PAGE gel of membrane and cytosolic fractions from samples corresponding to Figure 4A. **(B)** Coomassie-stained SDS-PAGE gel of samples corresponding to Figure 4G. **(C, D)** Coomassie-stained SDS-PAGE gels of samples corresponding to Figure 4I. **(E-F)** Low-magnification cryo-EM image of a FIB-milled lamella containing Δ*fur* Δ*fez* cells expressing the FezA GXXXLLXXXG mutant (p*fez*-GL). The image on the right shows a higher-magnification view of the region indicated by the cyan box in the left image. The red box indicates the region shown in the cryo-ET image in Figure 4E and Supplemental Video S5. Scale bars are indicated in the images.

**Fig. S6.**
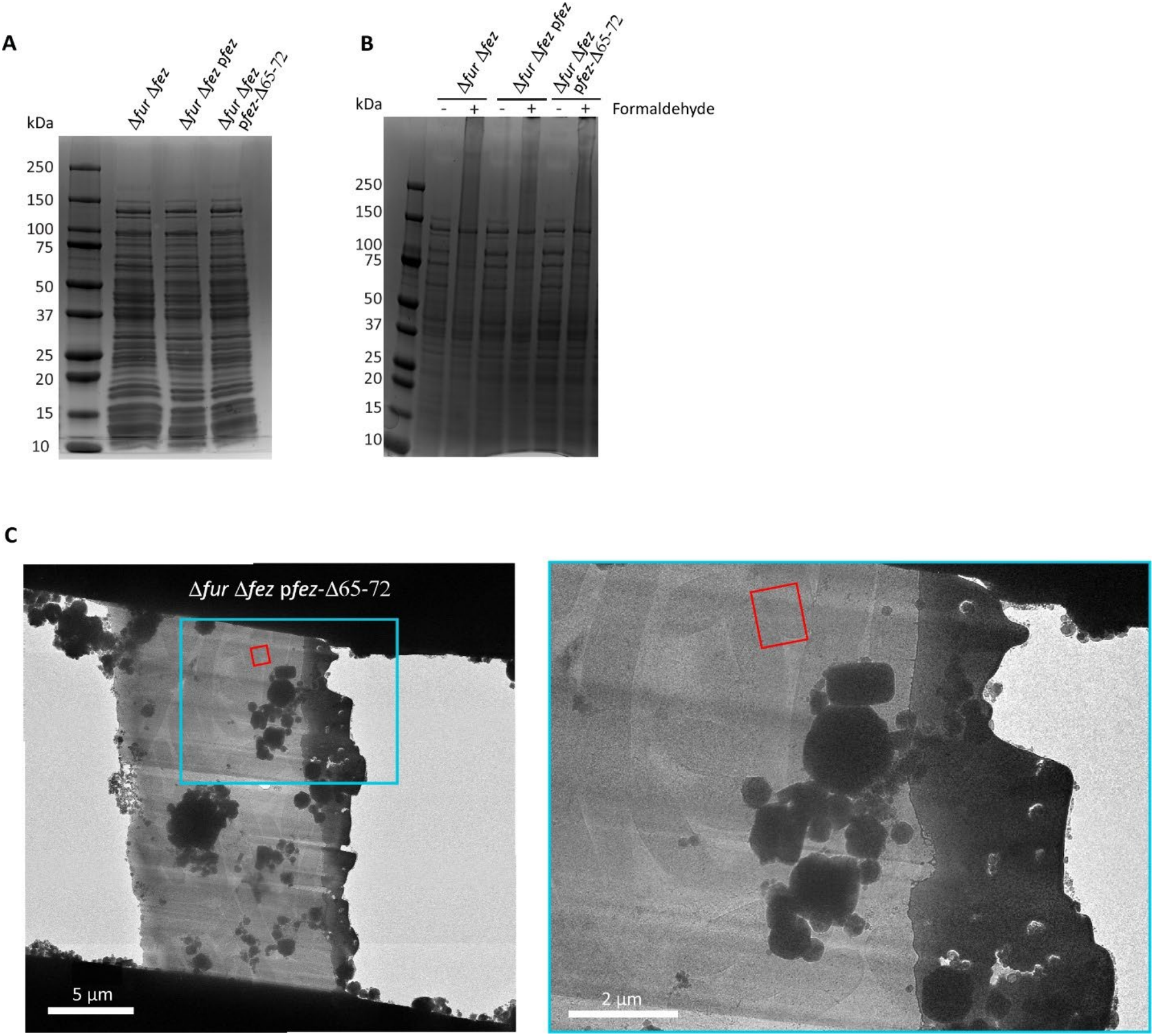
CryoET analyses of the Δ*fur* Δ*fez* p*fez-*Δ65-72 mutant. **(A)** Coomassie-stained SDS-PAGE gel of samples corresponding to Figure 5B. **(B)** Coomassie-stained SDS-PAGE gel of samples from the formaldehyde crosslinking experiment shown in Figure 5C. **(C)** Low-magnification cryo-EM image of a FIB-milled lamella containing Δ*fur* Δ*fez* cells expressing the FezA Δ65–72 mutant (p*fezA*-Δ65–72). The image on the right shows a higher-magnification view of the region indicated by the cyan box in the left image. The red box indicates the region shown in the cryo-ET image in Figure 5D and Supplemental Video S7. Scale bars are indicated in the images.

**Fig. S7.**
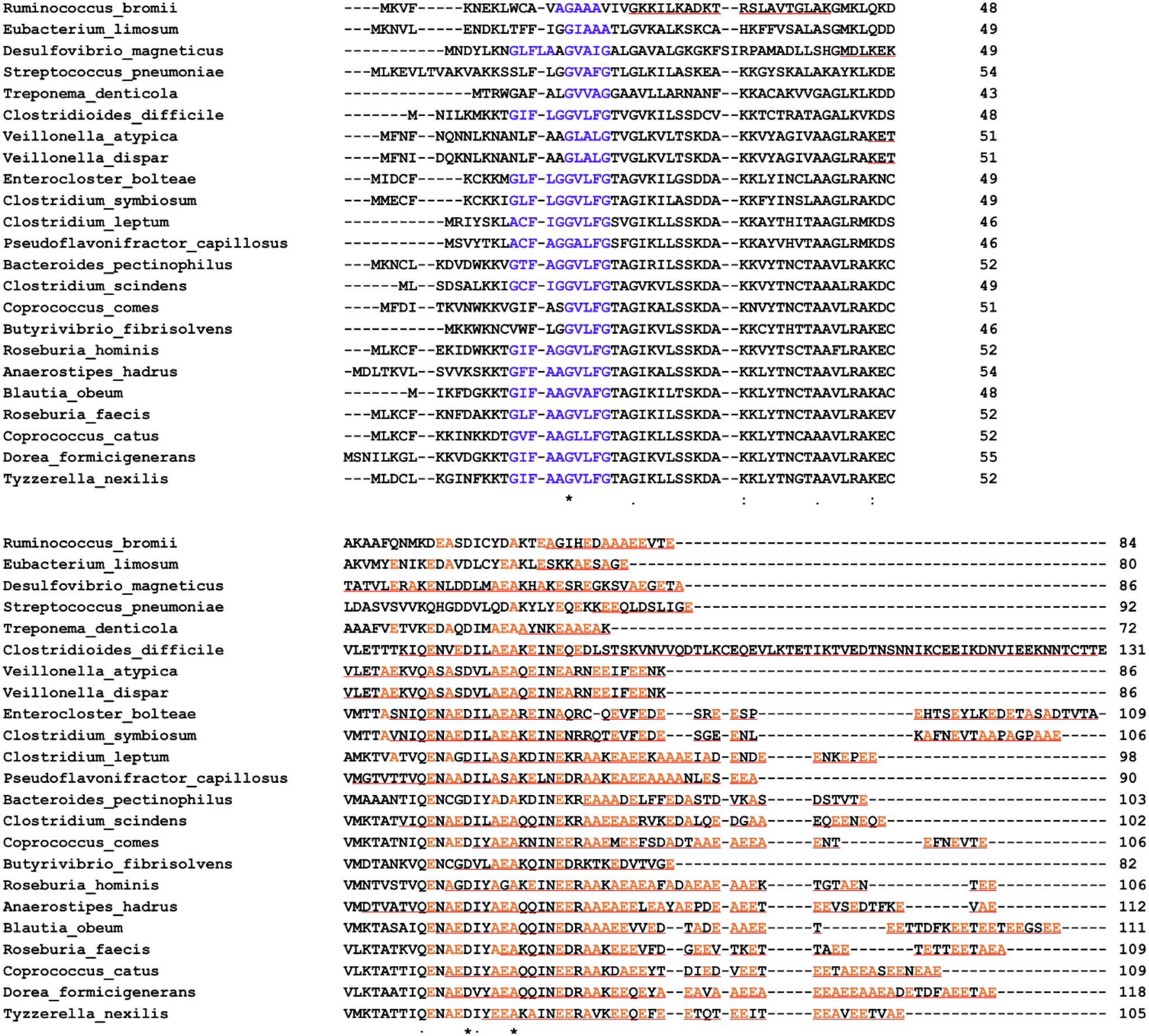
Sequence conservation of FezA homologs. Clustal Omega sequence alignments of 23 FezA homologs. The GxxxGGxxxG motifs are highlighted in blue, the Glu/Ala-rich region is highlighted in orange, and the predicted intrinsically disordered regions (IDRs) are underlined in red. Asterisks indicate fully conserved residues, colons indicate strongly similar residues, and periods indicate weakly similar residues.

**Fig. S8.**
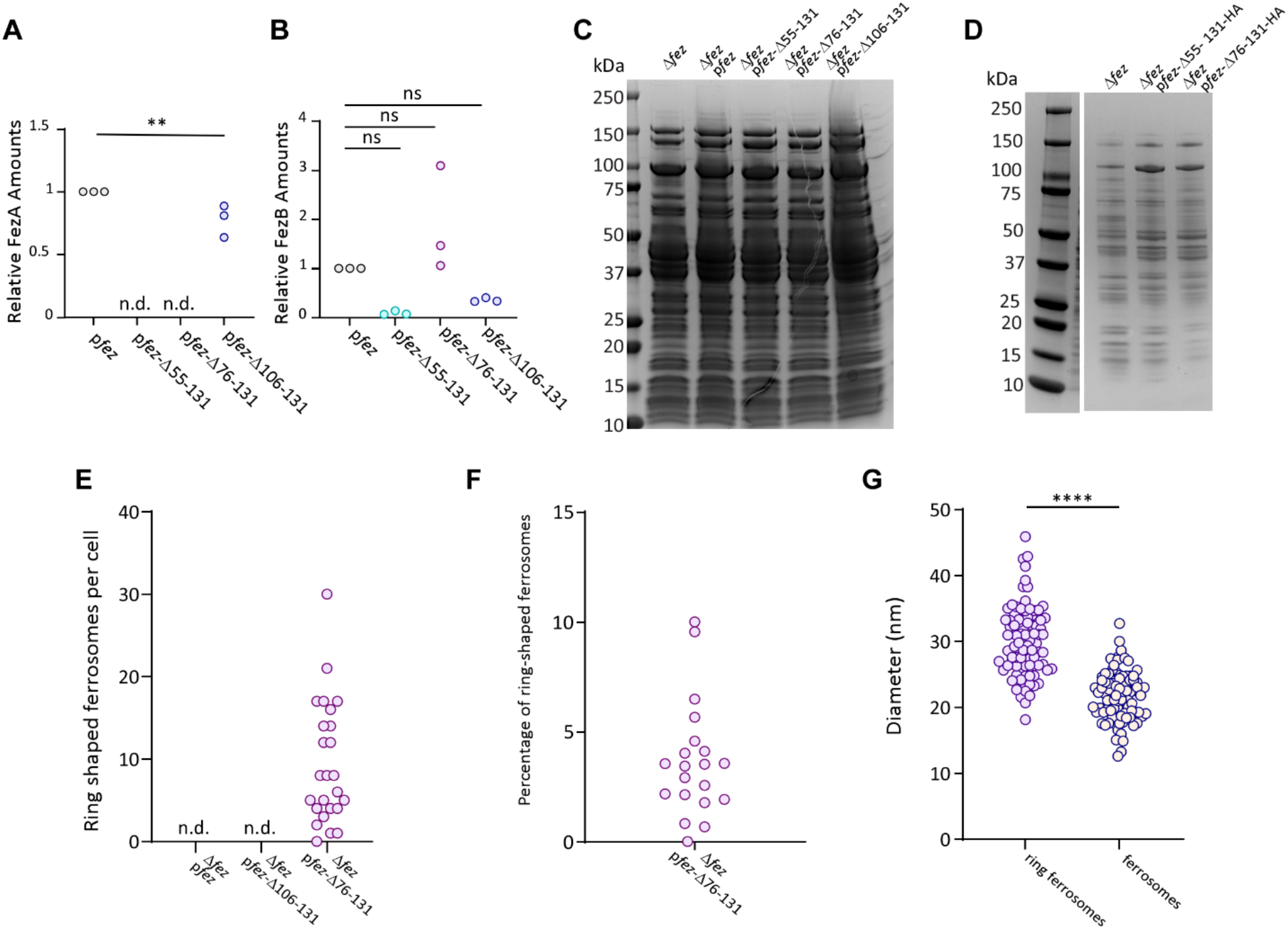
Functional characterization of the FezA intrinsically disordered region (IDR) and its role in ferrosome organization. **(A-B)** Densitometric quantification of the western blot in Figure 6B. FezA **(A)** and FezB **(B)** abundance in membrane fractions of the Δ*fez* strains complemented with the indicated *fezA* mutant, relative to the Δ*fez* strain complemented with p*fez* (Δ*fez* p*fez*). Each dot represents an independent biological replicate. n.d., not detected. Statistical significance was determined by one-way ANOVA followed by a Dunnett’s multiple comparison test. **P < 0.01; ****P < 0.0001; ns, not significant. **(C–D)** Coomassie-stained SDS-PAGE gels of samples corresponding to Figures 6B and 6C, respectively. **(E)** Quantification of ring-shaped ferrosomes per cell in Δ*fur* Δ*fez* strains complemented with p*fez*, p*fez*-Δ106–131, or p*fez*-Δ76–131. n.d., not detected. Each point represents an individual cell. **(F)** Percentage of ring-shaped ferrosomes within individual cells in Δ*fur* Δ*fez* complemented with p*fez*-Δ76–131. Each point represents an individual cell. **(G)** Diameter (nm) of ring-shaped iron granules compared to normal iron granules in Δ*fur* Δ*fez* complemented with p*fez*-Δ76–131. Each point represents an individual ferrosome. Statistical significance was determined by a Welch’s t-test. ****P < 0.0001.

**Figure S9.**
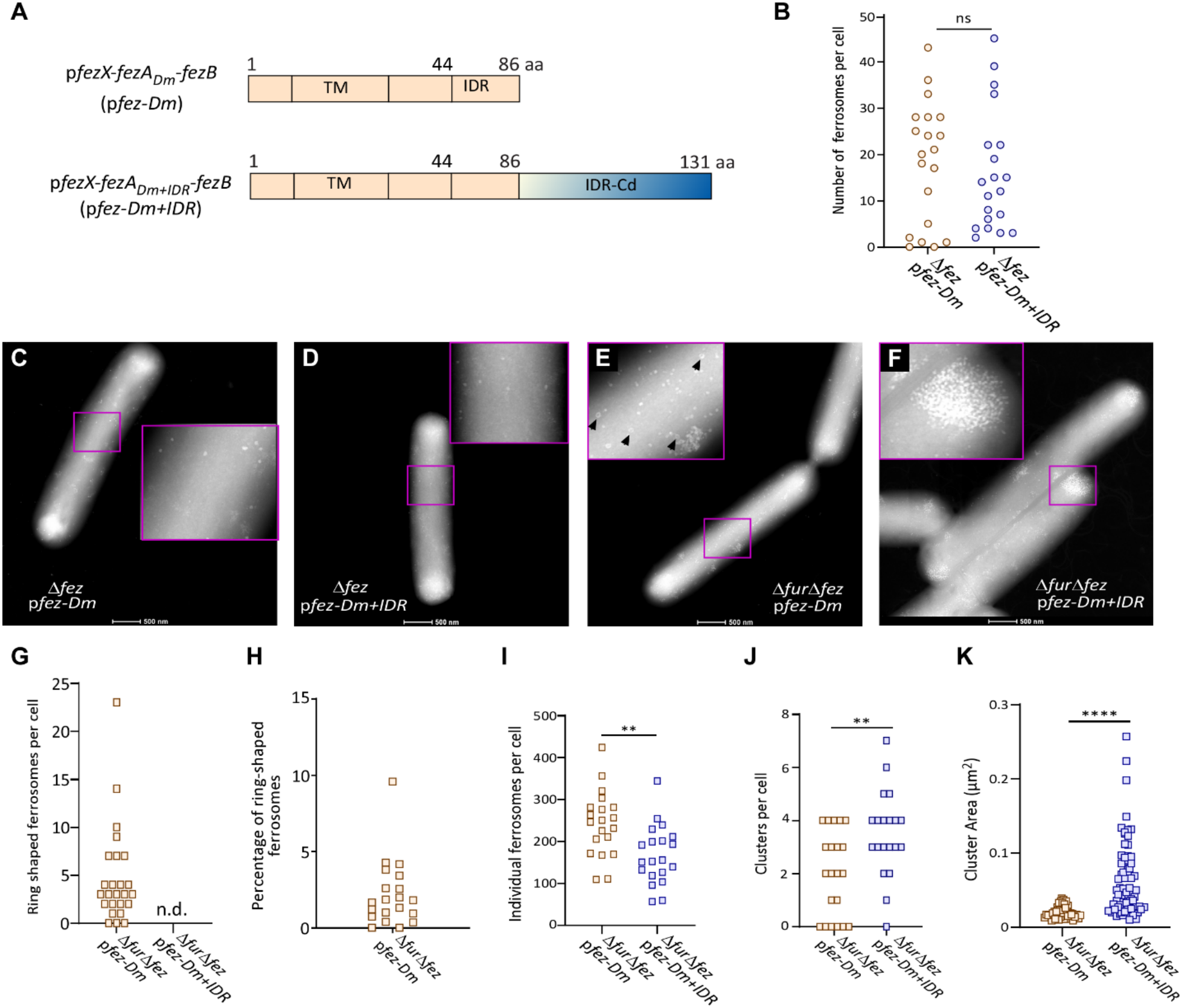
The intrinsically disordered region of FezA can alter the distribution and morphology of ferrosomes when fused to FezA from *D. magneticus*. **(A)** Schematic diagrams of FezA from *Desulfovibrio magneticus* (Dm) and the chimeric FezA construct in which the C-terminal IDR from *C. difficile* (Cd) FezA (residues 86–131) is fused to the C-terminus of Dm FezA. TM, transmembrane domain; IDR, intrinsically disordered region. Numbers indicate amino acid positions. **(B)** Quantification of the number of individual ferrosomes per cell in Δ*fez* cells complemented with p*fez-Dm* and p*fez-Dm*+IDR. Statistical significance was determined using a Welch’s *t*-test. Statistical significance: ns, not significant. **(C-D)** Representative STEM images of Δ*fez* cells complemented with p*fez-Dm* (**C**) or p*fez-Dm*+IDR (**D**). Magenta boxes indicate regions shown at higher magnification in the insets. Scale bars, 500 nm. **(E-F)** Representative STEM images of Δ*fur* Δ*fez* cells complemented with p*fez-Dm* (**E**) or p*fez-Dm*+*IDR* (**F**). Magenta boxes indicate regions shown at higher magnification in the insets. Scale bars, 500 nm. Ring-shaped ferrosomes are marked with a black arrow. **(G)** Quantification of ring-shaped ferrosomes per cell in Δ*fur* Δ*fez* cells complemented with p*fez-Dm* or p*fez-Dm*+IDR. Each point represents an individual cell. **(H)** The percentage of ring-shaped ferrosomes within individual cells in Δ*fur* Δ*fez* cells complemented with p*fez-Dm*. Each point represents an individual cell. **(I-K)** Quantification of individual ferrosomes per cell (**I**), ferrosome clusters per cell (**J**), and ferrosome cluster area **(K)** in Δ*fur* Δ*fez* cells complemented with p*fez-Dm* or p*fez-Dm*+IDR. **(I-J)**, Each point represents one cell. **(K),** Each point represents one cluster. Statistical significance was determined using a Welch’s t-test. **P<0.01, ****P<0.0001.

**Fig. S10.**
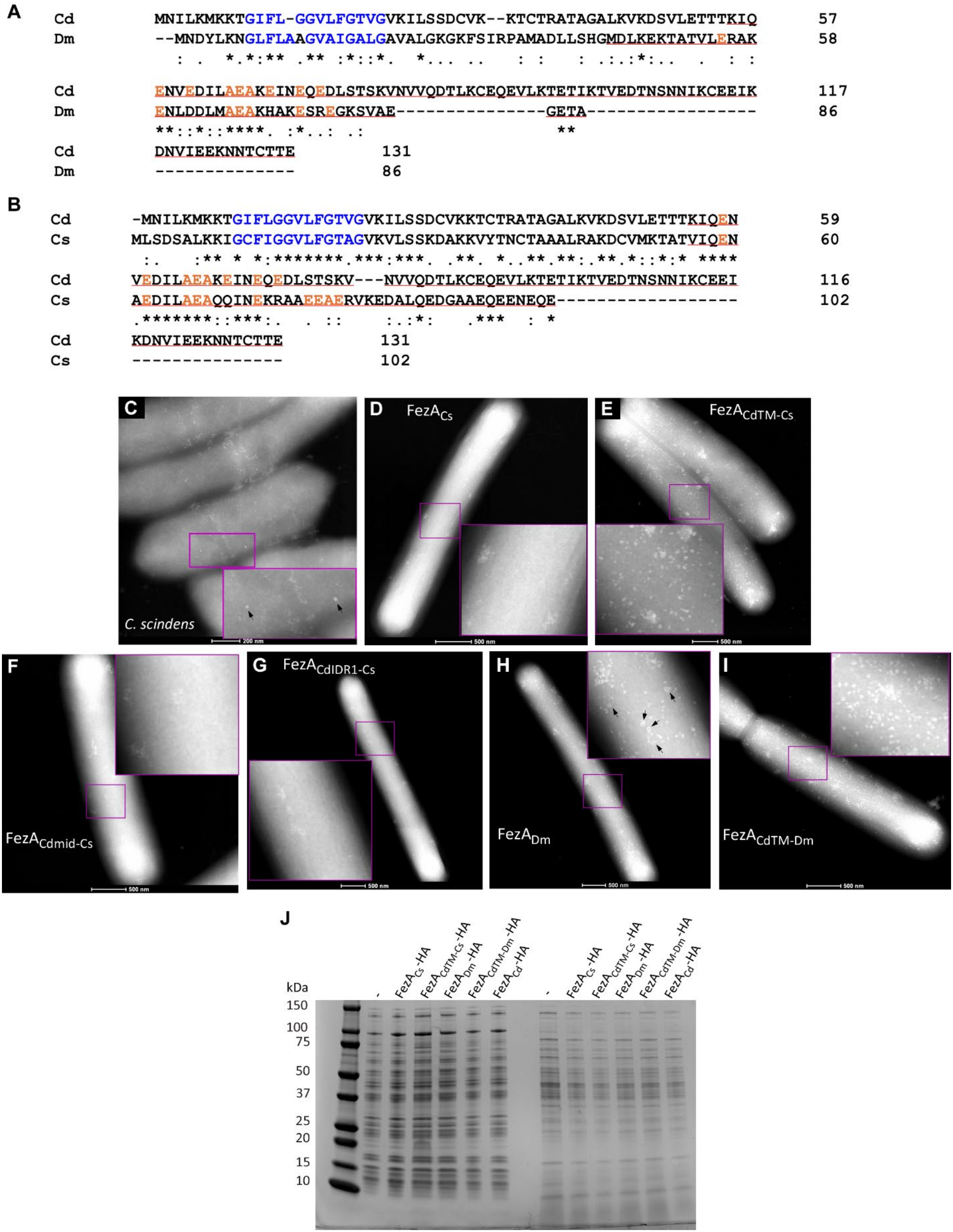
Sequence conservation and functional characterization of FezA homologs. **(A-B)** Clustal Omega sequence alignments of *C. difficile* (Cd) FezA with FezA from *Desulfovibrio magneticus* (Dm) (**A**) and *Clostridium scindens* (Cs) (**B**). The GxxxGGxxxG motifs are highlighted in blue, the Glu/Ala-rich region is highlighted in orange, and the predicted intrinsically disordered regions (IDRs) are underlined in red. Asterisks indicate fully conserved residues, colons indicate strongly similar residues, and periods indicate weakly similar residues. **(C)** Representative STEM image of *C. scindens* cells grown overnight in BHISS supplemented with 200 µM EDDHA, followed by addition of 200 µM FeSO_4_ for 6 hours. Magenta boxes indicate regions shown at higher magnification in the insets. Black arrowheads indicate ferrosomes. Scale bar, 200 nm. (**D**–**I**) Representative STEM images of cells expressing the indicated FezA homologs and domain-swap variants: FezA_Cs_ (**D**), FezA_CdTM-Cs_ (**E**), FezA_Cdmid-Cs_ (**F**), FezA_CdIDR1-Cs_ (**G**), FezA_Dm_ (**H**), and FezA_CdTM-Dm_ (**I**). Magenta boxes indicate regions shown at higher magnification in the insets. Arrowheads in (**H**) indicate ring-shaped electron-dense granules. Scale bars, 500 nm. **(J)** Coomassie-stained SDS-PAGE gel of membrane and cytosolic fractions from samples corresponding to Figure 7C.

